# Recurrent first-generation hybridization explains cytonuclear discordance in *Spondias* (Anacardiaceae)

**DOI:** 10.64898/2026.12.15.774204

**Authors:** Amanda da Silva Santos, Millena Duarte Costa, José Vieira, Cicero Almeida

**Author notes:** Corresponding author: Cícero Almeida, Campus de Arapiraca, Federal University of Alagoas, Avenida Manoel Severino Barbosa s/n, Highway AL 115, km 6.5, Bom Sucesso, Arapiraca, AL, Brazil.

## Abstract

Hybridization is frequent among cultivated and wild *Spondias* in north-eastern Brazil, but the parentage of most putative hybrids remains unresolved, and conflicting plastid and nuclear signals have been interpreted as evidence of successive backcrosses. We sequenced ten accessions at low coverage (2.4–5.9×) and combined plastome re-assembly, reference-free and SNP-based nuclear distances, repeatome and satellite DNA profiles, genotype-likelihood heterozygosity, ABBA-BABA tests, ancestry along the genome, per-site genotype spectra, rDNA copy-type quantification and comparison with more than 400 GenBank sequences of other authors. The cytonuclear discordance is explained by first-generation hybrids rather than by a network of backcrosses. *Spondias bahiensis* and ‘Umbucajazinho’ share the same nuclear composition, one *S. venulosa* copy at every *S. venulosa*-specific site across the whole genome (no chromosome segment without it, homozygous sites 0.5% against ∼18% expected for an older hybrid lineage) and the same rDNA proportions, but differ in their maternal lineage: ‘Umbucajazinho’ carries the plastome of *S. tuberosa* (0 SNPs) and *S. bahiensis* a plastome identical in psbA-trnH to 48 of 51 *S. venulosa* GenBank records. They are therefore reciprocal F1 hybrids, *S. tuberosa* ♀ × *S. venulosa* ♂ and *S. venulosa* ♀ × *S. tuberosa* ♂. The accession collected as *S. venulosa* proved to be itself a recent hybrid, *S. venulosa* ♀ × *S. mombin* ♂ (40% *S. mombin* nrDNA copies, satellites of both lineages, interclass heterozygosity 0.89), and ‘Siriumbu’ an F1 between *S. purpurea* (maternal) and *S. tuberosa*. ‘Umbuguela’ showed no admixture and is a variant of *S. purpurea*. *Spondias tuberosa* takes part in three of the four crosses, and the same species pair hybridizes in both directions. These results show that hybridization in *Spondias* is recurrent and largely confined to the first generation, and that identifying parents requires several independent lines of evidence and reference samples free of introgression.

## Introduction

The genus *Spondias* L. (Anacardiaceae) comprises approximately 18 species, of which about 12 occur in Neotropical regions (Mitchell and Daly 2015). Among these, widely distributed species include *Spondias tuberosa* Arruda, *Spondias mombin* L. and *Spondias purpurea* L., whereas other taxa exhibit more restricted distributions, such as *Spondias venulosa* (Mart. ex Engl.) Engl., *Spondias testudinis* J.D. Mitch. & Daly, *Spondias macrocarpa* Engl., *Spondias expeditionaria* J.D. Mitch., *Spondias globosa* J.D. Mitch. & Daly, *Spondias radlkoferi* Donn.-Sm. and *Spondias admirabilis* J.D. Mitch. & Daly. In addition, *Spondias dulcis* Parkinson, although native to the Pacific region, is widely naturalized across the Neotropics (Mitchell and Daly 2015). All are trees with drupaceous fruits, and several are cultivated or harvested for their fruits. The species studied here occupy different habitats in Brazil: *S. tuberosa* (umbu) is restricted to the seasonally dry Caatinga woodlands of the semi-arid north-east and northern Minas Gerais; *S. venulosa* occurs in semi-deciduous forests of Bahia, Espírito Santo, Minas Gerais and Rio de Janeiro; *S. mombin* (cajá) is widespread in the humid Amazonian and Atlantic forests and throughout the Neotropics; and *S. purpurea* (seriguela), native to Mexico and Central America, is cultivated pantropically from vegetatively propagated trees (Mitchell and Daly 2015; Machado et al. 2025). Because these species rarely co-occur naturally, contact between them is thought to be limited to range margins, such as the eastern slopes of the Chapada Diamantina in Bahia for *S. tuberosa* and *S. venulosa*, and to orchards and backyards where trees of different species are grown together (Machado et al. 2015, 2025). More recently, *Spondias bahiensis* has been described, with its origin hypothesized to involve hybridization (Machado et al. 2015).

Natural hybridization in *Spondias* has been suggested on morphological and ethnobotanical grounds. A notable example is the ‘umbu-cajá’, whose phenotype combines traits of *S. tuberosa* (umbu) and *S. mombin* (cajá), leading to the hypothesis of a hybrid origin (Almeida et al. 2007). Genomic and sequence data later supported a hybrid origin for *S. bahiensis* (Nobre et al. 2018), and haplotype analyses of plastid and nuclear rDNA markers in hundreds of accessions pointed to *S. tuberosa* and *S. venulosa* as its parents (Machado et al. 2015, 2025). Nevertheless, the direction of the crosses, the number of generations involved and the identity of the parents of other cultivated forms remain unresolved, and conflicting signals between plastid and nuclear markers have been interpreted in different ways.

Additional observations in cultivated populations indicate the presence of other putative natural hybrids. The so-called ‘umbuguela’, which produces unusually large fruits, exhibits morphological characteristics consistent with crosses between *S. tuberosa* and *S. purpurea*, and the accession recognized by local farmers as ‘Siriumbu’ displays characteristics intermediate between the same two species. A third form, ‘Umbucajazinho’, resembles *S. bahiensis*. None of these hypotheses had been tested with genome-scale data.

Several features of *Spondias* may facilitate interspecific hybridization. *Spondias tuberosa* shows self-incompatibility, which promotes outcrossing (Nadia et al. 2007); the genus has a conserved karyotype (2n = 32; Almeida et al. 2007) and similar genome sizes of about 500 Mb; and the repetitive DNA fraction is highly similar among species (Martins et al. 2025). Organelle genomes are available for several species (Santos and Almeida 2019; Martins et al. 2019), and a chromosome-level nuclear assembly of *S. tuberosa* provides a reference for comparative analyses.

Distinguishing first-generation (F1) hybrids from backcrosses or older hybrid lineages with low-coverage genome data is not straightforward. Plastid–nuclear discordance, intermediate positions in nuclear trees, shared repeats and elevated heterozygosity are expected under all these scenarios, and their interpretation depends on whether the true parents were sampled. Here we combine these classical lines of evidence with tests that discriminate between hybrid classes directly: ABBA-BABA statistics, the distribution of parental alleles along the genome, the per-site genotype spectrum, allele tracing from a known mother, rDNA copy-type proportions, and the comparison of each accession with sequences of independently identified specimens. We investigated four accessions traditionally recognized as putative hybrids (*S. bahiensis*, ‘Umbucajazinho’, ‘Siriumbu’ and the accession collected as *S. venulosa*) and ‘Umbuguela’, together with *S. tuberosa*, *S. mombin*, *S. purpurea* and two *S. dulcis* outgroups, asking (i) which species are the parents of each hybrid, (ii) which parent was the mother, and (iii) whether the hybrids are F1 individuals or the products of backcrossing.

## Materials and Methods

### Plant material, DNA isolation and sequencing

Ten accessions were analysed (Table S1): *S. tuberosa* (accession 2501, collected in a natural population in Arapiraca, Alagoas; the individual used for the reference genome assembly), *S. bahiensis*, ‘Umbucajazinho’, an accession collected and identified morphologically as *S. venulosa* (sample ‘venulosa’; re-identified in this study as *S. venulosa* × *S. mombin*), *S. mombin*, ‘Siriumbu’, *S. purpurea*, *S. purpurea* ‘Umbuguela’, and the outgroups *S. dulcis* and *S. dulcis* ‘Mirin’ (’Mirin’ is a vernacular name). All sequencing data were generated in a previous study of our group (Martins et al. 2025; BioProject PRJNA935660) and are re-analysed here. No herbarium vouchers are available for these accessions; their identity was therefore checked against GenBank sequences of specimens identified by other authors (see below; Methods S13). Genomic DNA was extracted from 1–2 cm² of young leaf tissue with the CTAB method (Doyle and Doyle 1987) and checked on 1% agarose gels. Libraries with 400–600 bp inserts were prepared with the Nextera DNA Sample Preparation kit (Illumina) and sequenced as single-end (100 bp) or paired-end (2 × 100 bp and 2 × 150 bp) reads on an Illumina HiSeq 2500 at LacTad (UNICAMP, São Paulo, Brazil) and GenOne Tecnologia (Brazil). Reads containing adapter sequences were removed with BBDuk (BBTools; Bushnell 2014) by k-mer matching against an adapter reference with default parameters (Table S12); quality filtering was applied at the mapping and genotyping steps. Reads of chloroplast and mitochondrial origin were removed before all nuclear analyses; raw reads were used for plastome assembly and plastid typing. For *S. mombin* only the paired-end library was used, because a mate-pair library obtained from a different individual had a high duplicate fraction and residual junction adapters. All libraries were analysed as single reads for nuclear analyses. Details of every analysis, parameters and validation are given in the Supplementary Methods S1–S13, and all scripts in Supplementary Data S1.

### Read mapping and genotyping

Reads were mapped to the *S. tuberosa* chromosome-level assembly with BWA-MEM (Li 2013), followed by duplicate removal with SAMtools (Li et al. 2009; Danecek et al. 2021). BWA-MEM was preferred to Bowtie2 because, at the divergence of the non-*tuberosa* accessions (up to 5.3% from the reference; Table S4), Bowtie2 assigned low mapping qualities to otherwise unique reads. Reads with mapping quality ≥ 20 and bases with quality ≥ 20 were used downstream (mean depth 2.4–5.9×; Fig. S1, Table S1). Joint SNP calling of all accessions was performed per chromosome with BCFtools mpileup and call; biallelic SNPs with QUAL ≥ 30 were retained, and per-sample depth windows (minimum depth as stated for each analysis; maximum 2.5 × mean depth) were applied in all genotype-based analyses.

### Plastome assembly and phylogenetic analyses

Plastomes of *S. tuberosa*, *S. bahiensis* and ‘Umbucajazinho’ were re-assembled from raw reads with GetOrganelle (Jin et al. 2020), aligned with MAFFT v7 (Katoh and Standley 2013) together with GenBank records KU756561 (*S. bahiensis*) and KU756562 (*S. tuberosa*), and compared pairwise after correcting the orientation of the small single-copy region (SSC; Methods S11). The plastomes of the remaining accessions were assembled previously (Martins et al. 2025), except that of *S. mombin* (GenBank KY828469). Maximum-likelihood plastome trees were inferred with FastTree under the GTR model (Price et al. 2010) and rooted with the two *S. dulcis* accessions. Nuclear relationships were inferred from reference-free distances computed with Skmer (Sarmashghi et al. 2021) on 2 million subsampled reads per accession, with support from 200 subsampling replicates (Rachtman et al. 2022), and from SNP p-distances computed with VCF2Dis. Neighbour-joining trees and circular split networks fitted by non-negative least squares (Bryant and Moulton 2004) were reconstructed from both matrices; departure from tree-likeness was measured with Holland δ scores (Holland et al. 2002), and every pair of accessions was ranked as candidate parents of each focal accession by the excess d(A,F) + d(F,B) − d(A,B) (Methods S3).

### Repetitive DNA

Comparative graph-based clustering was performed with RepeatExplorer2 and TAREAN (Novák et al. 2013, 2017, 2020) on the ELIXIR Galaxy server, using equal numbers of reads per accession (∼111,000; Table S3). Organelle-derived clusters were excluded and genome proportions were recalculated on nuclear reads. The repeat profile of each accession was fitted as a mixture α·A + (1 − α)·B of every pair of other accessions by least squares, for all 117 annotated nuclear clusters and for the 21 satellite clusters separately (Methods S4).

### Heterozygosity

Genome-wide heterozygosity was estimated from genotype likelihoods with ANGSD 0.940 (Korneliussen et al. 2014) as the proportion of heterozygous sites in single-sample site-frequency spectra (minimum mapping and base quality 20, per-sample depth between 3 and 2.5 × mean). For comparison, hard-called heterozygous and homozygous-alternative SNPs were counted with identical depth windows for SNPs and callable sites; because hard calls over-count heterozygotes at 3–6× depth, ANGSD values are used in the text (Methods S5).

### Hybrid index, ABBA-BABA tests and parentage

For each focal accession and each pair of other accessions taken as candidate parents, diagnostic sites (homozygous for different alleles in the two candidates, depth ≥ 5) were used to compute the hybrid index and interclass heterozygosity, with block-jackknife standard errors (5-Mb blocks), displayed as triangle plots (Fitzpatrick 2012). Patterson’s D statistics (Green et al. 2010; Durand et al. 2011) were computed with ANGSD from one random read per site and accession, with the *S. dulcis* consensus as outgroup and block-jackknife errors over 5-Mb blocks; |Z| ≥ 3 was considered significant. Specific hypotheses were tested together with positive and negative controls (Table S6). Pairwise IBS0 and KING-robust kinship (Manichaikul et al. 2010) were computed at depth ≥ 8, and, taking *S. tuberosa* 2501 as candidate mother of ‘Umbucajazinho’, Mendelian errors and paternal exclusion rates of each candidate father were estimated (Methods S8).

### Spondias venulosa-specific sites: ancestry along the genome, site spectrum and allele tracing

To discriminate F1 hybrids from backcrosses and from older hybrid lineages, we defined *S. venulosa*-specific (V) alleles as alleles absent from *S. tuberosa* (depth ≥ 4, no read of the allele), present in the ‘venulosa’ accession (≥ 2 reads) and absent from *S. mombin* and *S. purpurea*, thereby excluding the *S. mombin* component of that accession (Methods S9). Read counts at these sites were summed in 2-Mb windows along the 16 chromosomes: an F1 carries one V copy along the whole genome, whereas any backcross or later-generation hybrid contains segments without V alleles. At each V site with depth 8–40, *S. bahiensis* and ‘Umbucajazinho’ were classified as tub/tub, heterozygous or homozygous V, and the rate of homozygous V sites was compared with the rate expected if every carrying site were heterozygous (0.5^d^/(1 − 0.5^d^) for depth d). Finally, at sites where *S. tuberosa* 2501 shows a single allele, we computed maternal exclusion rates for every accession, the paternal (non-2501) alleles of each hybrid and the proportion of them carried by each other accession, and the discordance between *S. bahiensis* and ‘Umbucajazinho’ at paternal alleles. The three analyses were validated on simulated F1, backcross and older-lineage genotype tables with the same depth and error rate (Methods S12; Fig. S8).

### rDNA copy types

ITS1 and ITS2 haplotypes previously obtained by cloning were grouped into S. tuberosa (T), S. venulosa (V; the non-T haplotype of S. bahiensis) and S. mombin (M) types. Reads of each accession that mapped to these haplotypes were assigned to types by type-specific 25-mers (Methods S10). Accuracy was checked with simulated read mixtures of known composition (estimates within ±6 percentage points; Fig. S6A).

### Comparison with GenBank sequences of other authors

All *Spondias* sequences of psbA-trnH, the rps16 intron and the nuclear rDNA external transcribed spacer (ETS) available in GenBank were downloaded (415 records per plastid locus and 404 ETS records, including 51, 49 and 48 *S. venulosa* records, mostly from Machado et al. 2015 and later work of the same group). For each accession, raw reads were mapped to a *S. tuberosa* record of each locus to build a majority-rule consensus, which was compared with every record; for the multi-copy ETS, each read was assigned to the GenBank species of its best hits, excluding records of hybrid taxa (Methods S13).

### Cytogenetics of ‘Umbuguela’

Root tips from ‘Umbuguela’ plants grown in pots were pretreated with 8-hydroxyquinoline for 20 h at 10 °C, fixed in ethanol:acetic acid (3:1, v/v) for 2–24 h at room temperature and stored at −20 °C. Root tips were washed in distilled water, digested with 2% cellulase (Onozuka) and 20% pectinase (Merck) at 37 °C for 90 min and squashed in 45% acetic acid; coverslips were removed in liquid nitrogen. For CMA/DAPI banding, slides were aged for 3 days, stained with 0.5 mg mL ^−1^ CMA (Sigma) for 1 h and 2 μg mL^−1^ DAPI (Sigma) for 30 min, mounted in 1:1 (v/v) McIlvaine’s buffer–glycerol with 2.5 mM MgCl2 (pH 7.0) and kept in the dark for 3 days before analysis.

## Results

### Sequencing data and divergence from the reference

Between 13.6 and 28.1 million reads per accession were used, of which 67–90% mapped to the *S. tuberosa* reference, giving a mean depth of 2.4–5.9× after duplicate removal (Fig. S1, Table S1). Divergence from the reference ranged from 0.46% in *S. tuberosa* to 1.36% in *S. bahiensis* and ‘Umbucajazinho’, 2.06% in ‘Siriumbu’, 3.4–4.2% in the *S. venulosa*, *S. mombin* and *S. purpurea* accessions, and 5.1–5.3% in the *S. dulcis* outgroups (Fig. 3B, Table S4).

### Plastid–nuclear discordance

The re-assembled plastomes were 162,075 bp long in *S. tuberosa* and ‘Umbucajazinho’ and 162,233 bp in *S. bahiensis*. The plastome phylogeny recovered four maternal lineages (Fig. 1A). ‘Umbucajazinho’ and *S. tuberosa* had identical plastomes, *S. bahiensis* and the ‘venulosa’ accession formed a sister group within the same clade, ‘Siriumbu’ and ‘Umbuguela’ grouped with *S. purpurea*, and *S. mombin* and the two *S. dulcis* accessions formed separate lineages. Nuclear trees and split networks based on reference-free and SNP distances showed a different arrangement (Fig. 1B–D): S. bahiensis and ‘Umbucajazinho’ were placed together between S. tuberosa and the ‘venulosa’ accession, which in turn was placed next to S. mombin, and ‘Siriumbu’ was placed between the S. tuberosa and S. purpurea groups. ‘Siriumbu’ had the highest Holland δ score with both distance matrices (0.39 and 0.40), indicating the strongest conflicting signal (Fig. S2). In the triplet tests, the best candidate pair was S. tuberosa × S. purpurea for ‘Siriumbu’ and S. tuberosa × S. venulosa for both S. bahiensis and ‘Umbucajazinho’; S. tuberosa × S. bahiensis, proposed previously for ‘Umbucajazinho’, ranked 19th and 17th (Table S2).

**Fig. 1.**
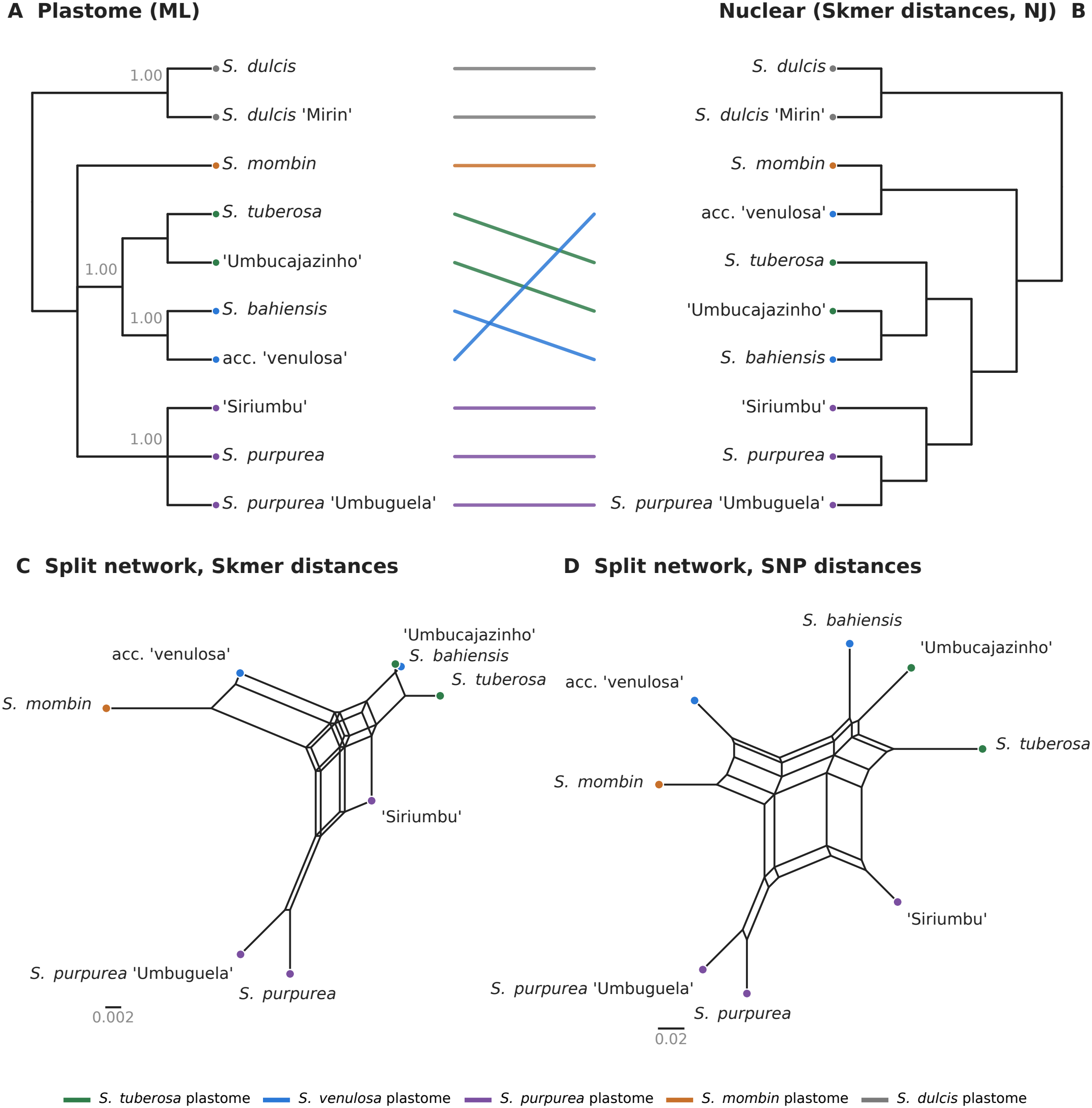
Plastid–nuclear discordance in *Spondias*. (a) Maximum-likelihood tree of complete plastomes (FastTree, GTR; support values at nodes), rooted with *S. dulcis*; colours indicate the plastome type. (b) Neighbour-joining tree from reference-free Skmer distances; lines link the position of each accession in the two trees. (c, d) Circular split networks from Skmer distances (c) and genome-wide SNP distances (d). The ‘venulosa’ accession is a *S. venulosa* × *S. mombin* hybrid (see Fig. S9).

### Repetitive DNA

Repeats accounted for 15.4–34.0% of the nuclear genome (Fig. 2A). Satellite DNA families were the most informative component (Fig. 2B). Families of the *S. tuberosa* group (CL2, CL5, CL44) were present in *S. tuberosa*, *S. bahiensis*, ‘Umbucajazinho’, the ‘venulosa’ accession and ‘Siriumbu’; families otherwise found only in *S. mombin* (CL3, CL33, CL36) were abundant in the ‘venulosa’ accession; and *S. purpurea* families (CL1, CL7, CL9, CL21 and others) were present in *S. purpurea*, ‘Umbuguela’ and ‘Siriumbu’. Two-parent mixture fits of the repeatome supported ‘Siriumbu’ as a mixture of the *S. tuberosa* and *S. purpurea* profiles (residual reduction 0.87 relative to the best single accession) and the ‘venulosa’ accession as a mixture of *S. tuberosa*-group and *S. mombin* profiles (0.29), whereas the profile of ‘Umbucajazinho’ was almost identical to that of *S. bahiensis* (Fig. 2C, Table S3).

**Fig. 2.**
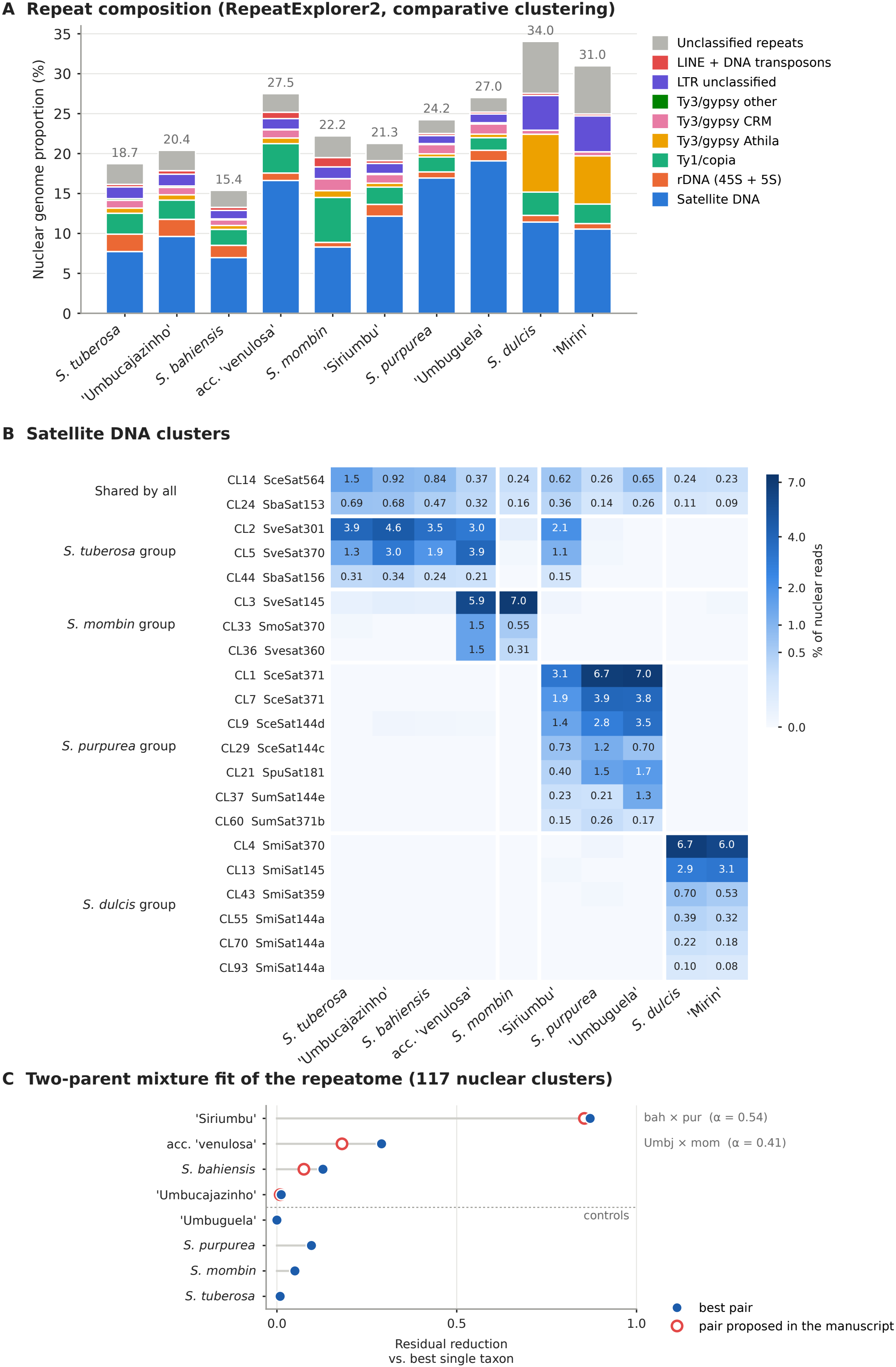
Repetitive DNA composition. (a) Nuclear genome proportion of repeat categories estimated by RepeatExplorer2 comparative clustering (equal read numbers per accession). (b) Abundance (% of nuclear reads) of the satellite DNA clusters, grouped by the species group in which they are abundant. (c) Two-parent mixture fit of the repeatome (117 nuclear clusters): residual reduction relative to the best single accession for the best pair (filled) and for the pair proposed in the original hypothesis (open).

### Heterozygosity

Genome-wide heterozygosity was low in *S. tuberosa* (2.4 heterozygous sites per kb), *S. mombin* (2.6), *S. purpurea* (6.3) and *S. dulcis* (1.1–1.7), and high in all putative hybrids: 13.3 in ‘Umbucajazinho’, 13.4 in *S. bahiensis*, 16.6 in ‘Siriumbu’ and 20.5 in the ‘venulosa’ accession (Fig. 3A, Table S4). ‘Umbuguela’ had an intermediate value (9.7).

**Fig. 3.**
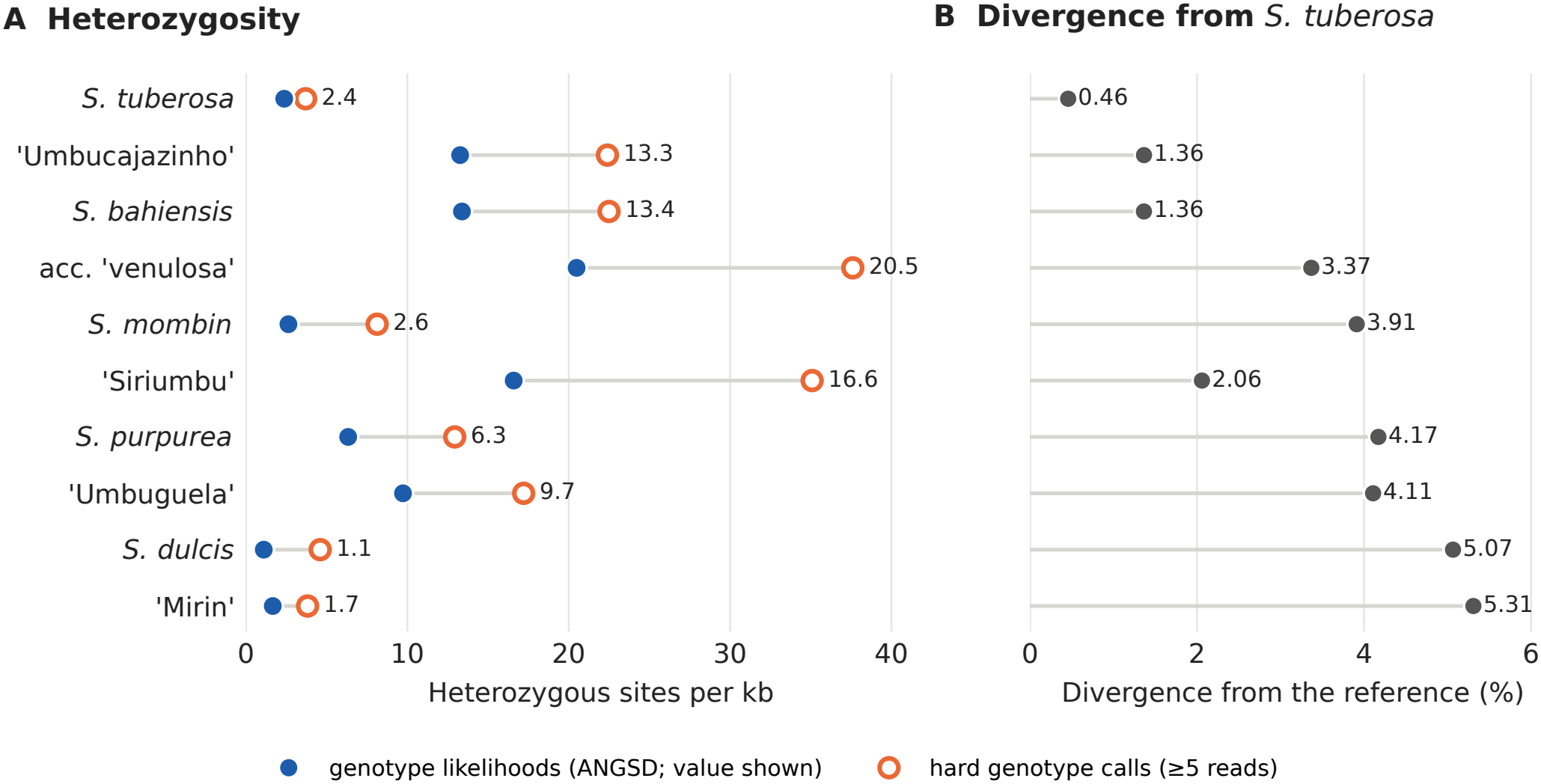
Heterozygosity and divergence from the reference. (a) Heterozygous sites per kb estimated from genotype likelihoods (ANGSD; values shown) and from hard genotype calls with matched depth windows (open circles). (b) Divergence from the *S. tuberosa* reference genome.

### Hybrid index and ABBA-BABA tests

In triangle plots, ‘Siriumbu’ was placed at the F1 vertex with *S. tuberosa* and *S. purpurea* as parents (hybrid index 0.49, interclass heterozygosity 0.94), and the ‘venulosa’ accession close to the F1 vertex with *S. mombin* and an accession carrying *S. venulosa* alleles as parents (0.51 and 0.89) (Fig. S3, Table S5). *Spondias bahiensis* and ‘Umbucajazinho’ occupied the same position below the vertex with *S. tuberosa* × *S. venulosa* (0.44 and 0.74); the position expected for ‘Umbucajazinho’ as S. tuberosa × S. bahiensis (0.34 and 0.59) was not observed. Non-hybrid controls remained on the base of the triangle.

ABBA-BABA tests confirmed these relationships (Fig. S4, Table S6). ‘Siriumbu’ shared derived alleles with both *S. tuberosa* (D = +0.96) and *S. purpurea* (D = +0.95), whereas ‘Umbuguela’ showed only marginal signals (D ≤ +0.02). *Spondias bahiensis* and ‘Umbucajazinho’ shared alleles with the ‘venulosa’ accession to the same extent (D = +0.71 for both) and showed no excess *S. mombin* ancestry (D = −0.08). Critically, the two hybrids were not differentially related to S. tuberosa, S. venulosa or S. mombin (D(S. bahiensis, ‘Umbucajazinho’; P3) = −0.001 to +0.007, |Z| < 1.5, for P3 = S. tuberosa, the ‘venulosa’ accession or S. mombin), contrary to the expectation for a backcross of ‘Umbucajazinho’ to S. tuberosa. The ‘venulosa’ accession shared alleles with the S. tuberosa group beyond S. mombin (D = +0.80).

### Spondias bahiensis and ‘Umbucajazinho’ are F1 hybrids

At 361,623 *S. venulosa*-specific sites, *S. bahiensis* and ‘Umbucajazinho’ carried V alleles in all 144 windows of 2 Mb along the 16 chromosomes, with no window lacking them (Fig. 4A). The window distributions were unimodal and identical in the two accessions (mean V-read fraction 0.286 in both; r = 0.97 between window profiles), whereas a backcross to *S. tuberosa* would produce a bimodal distribution with about half of the windows at zero (Fig. 4B). At the level of individual sites, both accessions carried a single V copy: the V-read fraction among sites carrying the allele had a single mode at ∼0.5, and homozygous V sites represented only 0.57% and 0.50% of carrying sites, compared with 0.21% expected from read sampling of heterozygotes alone and ∼18% expected for an older hybrid lineage with 30% V ancestry (Fig. 4C, Table S8). Simulations with the same depth and error rate confirmed that these statistics separate F1 individuals from backcrosses and older lineages (Fig. S8). The mean window value of 0.29, rather than 0.5, reflects V sites defined with the ‘venulosa’ accession that are not carried by the actual parent of the two hybrids.

**Fig. 4.**
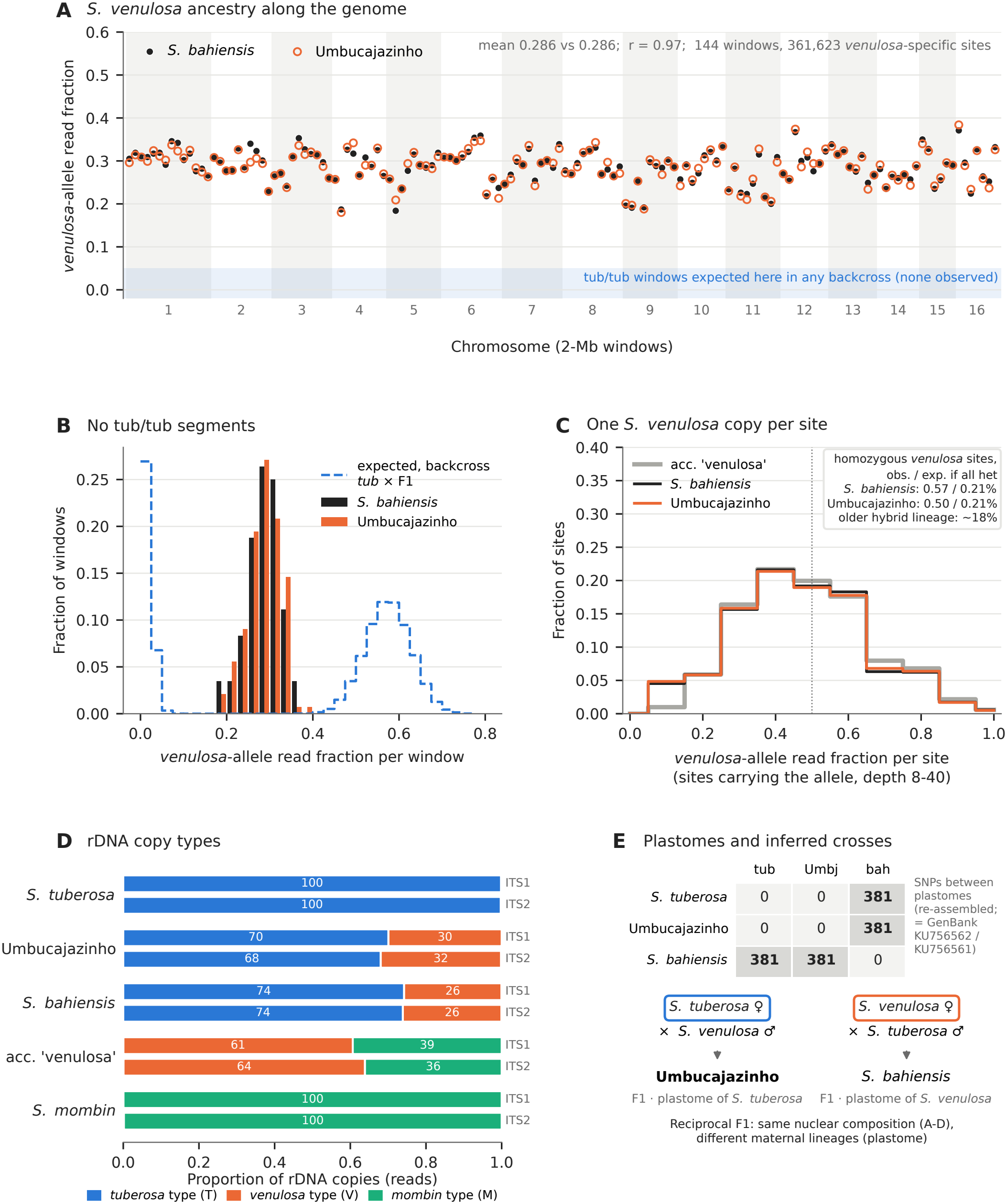
*Spondias bahiensis* and ‘Umbucajazinho’ are reciprocal F1 hybrids between *S. tuberosa* and *S. venulosa*. (a) *S. venulosa*-allele read fraction in 2-Mb windows along the 16 chromosomes at 361,623 *S. venulosa*-specific sites; both hybrids carry *S. venulosa* alleles in every window, whereas any backcross would include windows without them (shaded band). (b) Distribution of window values compared with the expectation for a backcross *S. tuberosa* × F1 (dashed). (c) Per-site *S. venulosa*-allele read fraction at sites carrying the allele (depth 8–40): one *S. venulosa* copy per site and almost no homozygous sites (inset), as expected for F1 individuals. (d) rDNA (ITS1, ITS2) copy types: *S. tuberosa* (T), *S. venulosa* (V) and *S. mombin* (M). (e) SNPs between re-assembled plastomes (orientation-corrected; identical to GenBank KU756562 and KU756561) and the inferred reciprocal crosses.

rDNA copy types gave concordant results (Fig. 4D, Table S10). *Spondias bahiensis* carried *S. tuberosa*-type and *S. venulosa*-type ITS copies in a 74: 26 ratio and ‘Umbucajazinho’ in a 70: 30 (ITS1) and 68: 32 (ITS2) ratio, whereas *S. tuberosa* carried only T copies and *S. mombin* only M copies. A backcross of ‘Umbucajazinho’ to *S. tuberosa* would have halved its proportion of V copies relative to *S. bahiensis* (∼13%), which is outside the accuracy range of the method (Fig. S6A). The ‘venulosa’ accession carried V (61–64%) and M (36–39%) copies but no T copies.

### Reciprocal crosses and parentage

Although nuclear composition was identical, the two hybrids differed in their maternal lineage (Fig. 4E). The re-assembled plastome of ‘Umbucajazinho’ was identical to that of *S. tuberosa* (0 SNPs; identical to GenBank KU756562), whereas that of *S. bahiensis* was identical to KU756561 and differed from both by 381 SNPs distributed along the whole plastome (Fig. S7, Table S11). Allele tracing from *S. tuberosa* 2501 showed that 78% of the paternal (non-2501) alleles of both hybrids were carried by the ‘venulosa’ accession, against 40–42% for all other accessions, the level expected from shared ancestral polymorphism (Table S9). The two hybrids shared 94% of their paternal alleles, but differed at 11.8% of the sites carrying non-2501 alleles, against 0.37% expected for genetically identical individuals; they are therefore different individuals with closely related parents rather than clones. Maternal exclusion rates were low for ‘Umbucajazinho’ (0.57%) and *S. bahiensis* (0.60%), consistent with a *S. tuberosa* parent in both, and the ‘venulosa’ accession was excluded as direct father of ‘Umbucajazinho’ (paternal exclusion 4.1% against a Mendelian error rate of 0.61%; Fig. S5, Table S7). The low IBS0 between the two hybrids (0.00015) is expected for two F1 individuals of the same parental species, which are heterozygous at the same fixed differences.

### Comparison with GenBank sequences: identity of the parents and of the ‘venulosa’ accession

Comparison with GenBank sequences of independently identified specimens resolved the identity of the parents (Fig. S9, Table S13). The psbA-trnH consensus of S. tuberosa and ‘Umbucajazinho’ was identical to 51 of 52 S. tuberosa records, whereas that of S. bahiensis and of the ‘venulosa’ accession was identical to 48 of 51 S. venulosa records; ‘Siriumbu’ and ‘Umbuguela’ were closest to S. purpurea, and the controls to their own species. In the nuclear ETS, S. tuberosa carried only the S. tuberosa type, whereas S. bahiensis and ‘Umbucajazinho’ carried 18% and 25% S. venulosa-type copies, respectively, in agreement with the ITS proportions. The majority ETS type of the ‘venulosa’ accession was identical to 47 of 48 S. venulosa GenBank records, but 40% of its ETS copies were of the S. mombin type. ‘Siriumbu’ carried 14% S. *purpurea*-type ETS copies besides the *S. tuberosa* type, and ‘Umbuguela’ only *S. purpurea* copies (98%). The controls *S. mombin*, *S. purpurea* and *S. dulcis* were assigned to their own species (≥ 95% of reads). Together with the satellite DNA, heterozygosity and triangle-plot results, these data identify the ‘venulosa’ accession as a recent hybrid *S. venulosa* ♀ × *S. mombin* ♂ and *S. venulosa* as the second parent of S. bahiensis and ‘Umbucajazinho’.

### Cytogenetics of ‘Umbuguela’

Because ‘Umbuguela’ produces unusually large fruits, a cytogenetic analysis was performed to evaluate the possibility of polyploidy. Chromosome counts revealed 2n = 32, the number reported for *S. purpurea* and other species of *Spondias*, and CMA banding was consistent with that described for *S. purpurea* (Almeida et al. 2007), providing no evidence of polyploidy or large-scale chromosomal rearrangements (Fig. S10).

## Discussion

### Reciprocal F1 hybridization explains the cytonuclear discordance

Plastid–nuclear discordance in *Spondias* had been interpreted as the result of successive hybridization and backcrossing, with ‘Umbucajazinho’ derived from *S. tuberosa* × *S. bahiensis*. The tests used here, which discriminate between hybrid classes rather than only detecting admixture, do not support this scenario. A backcross would leave chromosome segments without *S. venulosa* alleles, reduce the *S. venulosa* contribution of ‘Umbucajazinho’ to half of that of *S. bahiensis* and make ‘Umbucajazinho’ closer to *S. tuberosa* in ABBA-BABA tests. Instead, the two accessions carry one *S. venulosa* copy at every site along the whole genome, have the same proportions of rDNA copy types and the same genome-wide ancestry, and are equally related to all candidate parents. These are the signatures of F1 hybrids between the same two species.

The plastomes resolve the remaining discordance: ‘Umbucajazinho’ inherited the S. tuberosa plastome and S. bahiensis a S. venulosa plastome. The two accessions are therefore reciprocal F1 hybrids, *S. tuberosa* ♀ × *S. venulosa* ♂ and *S. venulosa* ♀ × *S. tuberosa* ♂, and the apparent conflict between plastid and nuclear trees reflects the direction of each cross rather than additional generations of hybridization. Reciprocal hybridization implies that pollen flow occurs in both directions between the two species and that neither cross direction is blocked by strong prezygotic barriers; the shared chromosome number of the genus (2n = 32; Almeida et al. 2007) means that no gross karyotypic barrier is expected. The two hybrids differ at 11.8% of their paternal alleles and are therefore not clones, but they share 94% of these alleles, suggesting that their *S. venulosa* parents belong to the same population.

The identification of the F1 class has implications for the taxonomic status of *S. bahiensis*. The specimen analysed here is an F1 with fixed heterozygosity, not a stabilized hybrid lineage. This does not exclude the existence of older, introgressed or backcrossed individuals in natural or cultivated populations, which have been reported from haplotype data (Machado et al. 2015, 2025), but it shows that F1 individuals are formed and maintained, possibly favoured by the vegetative propagation of selected trees by farmers. Population-level genome data will be needed to estimate the relative frequency of F1 and later-generation hybrids.

### The parents: S. venulosa and an introgressed S. venulosa accession

The accession collected and identified morphologically as *S. venulosa* was not a suitable representative of the species. Its plastome and its majority nuclear ETS type are identical to those of *S. venulosa* specimens sequenced by other authors, but it carries a *S. mombin* component that is absent from both hybrids and, according to Machado et al. (2025), from other *S. venulosa* samples: 40% *S. mombin* ETS copies, 36–39% *S. mombin* ITS copies, satellite families otherwise restricted to *S. mombin*, the highest heterozygosity of all accessions and an interclass heterozygosity close to the F1 value. We therefore interpret it as a recent hybrid, *S. venulosa* ♀ × *S. mombin* ♂, which would also explain the earlier placement of *S. venulosa* close to *S. mombin* in nuclear trees and the interpretation of *S. venulosa* as an ancient hybrid lineage. Because the morphology of such hybrids may resemble the maternal species, field identification alone can be misleading in this group.

This finding also explains why our analyses initially pointed to an ‘unsampled lineage’ as the second parent of *S. bahiensis* and ‘Umbucajazinho’. The *S. venulosa* alleles of the two hybrids are shared with the ‘venulosa’ accession at 78% of paternal sites, rather than at the ∼100% expected for a parent, because only one of its two genome copies is *S. venulosa*. Independent sequences of *S. venulosa* specimens confirmed the identity of this parent at both plastid and nuclear loci, in agreement with the hypothesis of *S. tuberosa* × *S. venulosa* for *S. bahiensis* (Machado et al. 2015, 2025). More generally, these results illustrate that reference samples used as candidate parents should themselves be tested for introgression; otherwise, admixture in the reference can generate spurious signals of unsampled lineages or ancient reticulation.

### ’Siriumbu’ and ‘Umbuguela’

’Siriumbu’ showed the clearest F1 signature among the accessions tested by triangle plots (interclass heterozygosity 0.94 with *S. tuberosa* and *S. purpurea* as parents), shared derived alleles with both species and combined satellite families of both groups. Its plastome is of the *S. purpurea* type, identifying *S. purpurea* as the mother. Its rDNA was dominated by *S. tuberosa*-type copies (85–88%), which, as in the other hybrids, indicates that rDNA copy proportions in F1 individuals can depart strongly from 50: 50, probably because of differences in rDNA copy number between the parental genomes or partial homogenization, and should not be read as direct estimates of genomic ancestry.

In contrast, ‘Umbuguela’ showed no evidence of admixture in any analysis: its plastome and nuclear ETS were of the *S. purpurea* type, ABBA-BABA signals with *S. tuberosa* and *S. mombin* were marginal, it remained on the base of the triangle plots, and its chromosome number and CMA banding pattern match those of *S. purpurea*. We therefore interpret it as a large-fruited variant of *S. purpurea*. Machado et al. (2025) reported plants called ‘umbuguela’ with a *S. purpurea* plastome and *S. tuberosa* ETS haplotypes, a profile matching that of our ‘Siriumbu’. Vernacular names are therefore not consistently applied to the same genetic entities, and genetic characterization of the material should accompany the use of local names in breeding and conservation.

### Recurrent first-generation hybridization in Spondias

Taken together, the four hybrids analysed here are first-generation or very recent hybrids involving four species (Fig. 5). *Spondias tuberosa* participates in three crosses, both as mother (’Umbucajazinho’) and as father (*S. bahiensis*, ‘Siriumbu’), and *S. venulosa* in three, as mother of *S. bahiensis* and of the ‘venulosa’ accession and as father of ‘Umbucajazinho’. The recurrence of the same species pair in both directions and the involvement of *S. mombin* and *S. purpurea* indicate that barriers to F1 formation are weak in this group. A shared chromosome number removes one obvious obstacle (Almeida et al. 2007), but similarity in repeat composition does not by itself imply chromosomal compatibility, and the fertility and meiotic behaviour of these hybrids remain to be studied. Geography and cultivation are probably more important. *Spondias tuberosa*, *S. venulosa* and *S. mombin* occupy different habitats and rarely meet naturally, but trees of different species are brought together in orchards and backyards, and trees with desirable fruits, including hybrids, are propagated vegetatively by farmers (Machado et al. 2015, 2025). This may explain why the hybrids analysed here are first-generation individuals: they arise where cultivated trees meet, and they are maintained clonally rather than through further sexual generations.

**Fig. 5.**
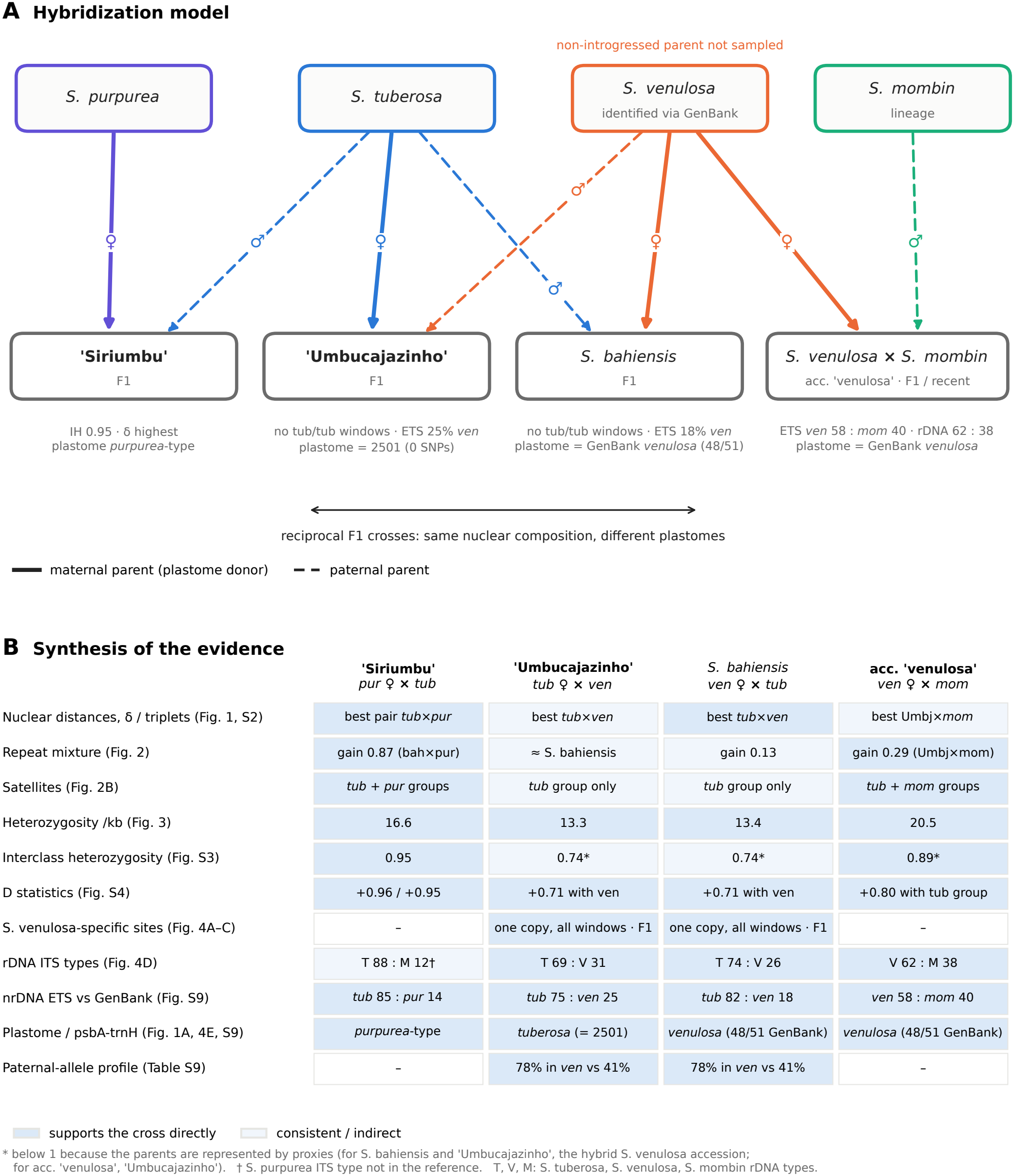
Most likely hybridization scenario and synthesis of the evidence. (a) Inferred crosses; parental boxes are species represented by the sampled accessions and by GenBank sequences of other authors, not the actual parent individuals. Solid arrows, maternal parent (plastome donor); dashed arrows, paternal parent. (b) Support from each line of evidence; dark cells support the cross directly, light cells are consistent with it. IH, interclass heterozygosity; T, V, M, *S. tuberosa*, *S. venulosa* and *S. mombin* rDNA types.

Our study has limitations. Each taxon was represented by a single individual sequenced at low coverage, and conclusions about parentage refer to the parental species, not to the individuals that produced the hybrids. We addressed the low coverage with genotype-likelihood and read-count statistics, validated by simulation, and compensated for the limited taxon sampling by comparing each accession with sequences of hundreds of specimens identified by other authors. Whether *S. tuberosa* 2501 is the actual mother of ‘Umbucajazinho’ could not be established, because with a single *S. tuberosa* individual nearly all informative sites are fixed differences between species. Sampling several individuals per taxon, including non-introgressed *S. venulosa*, will allow the frequency of F1 and later-generation hybrids and the direction of gene flow to be estimated at the population level.

### Conclusions

Integrating plastome, nuclear, repeatome and rDNA data with tests that distinguish hybrid classes, we show that the cytonuclear discordance among *Spondias* hybrids is explained by first-generation hybridization in different directions rather than by a network of backcrosses. *Spondias bahiensis* and ‘Umbucajazinho’ are reciprocal F1 hybrids between *S. tuberosa* and *S. venulosa*, ‘Siriumbu’ is an F1 between *S. purpurea* and *S. tuberosa*, the accession collected as *S. venulosa* is a *S. venulosa* × *S. mombin* hybrid, and ‘Umbuguela’ is a variant of *S. purpurea*. These results provide a genetic basis for the identification of cultivated *Spondias* forms and highlight the importance of testing reference specimens for introgression in studies of hybridization.

## Acknowledgements

We thank the Federal University of Alagoas for laboratories and scientific support and the Fundação de Amparo à Pesquisa do Estado de Alagoas (FAPEAL) for funding this project. C.A. received a productivity fellowship from CNPq. We also thank the ELIXIR-CZ Research Infrastructure Project (LM2015047) for providing computational resources for RepeatExplorer analysis.

## Author contributions

AS and MC participated in the experimental work, and JV and CA performed data analysis and wrote the manuscript.

## Data Archiving Statement

All sequencing data analysed in this study were generated by our group and first released with Martins et al. (2025). Raw Illumina reads of the ten *Spondias* accessions (*S. tuberosa* accession 2501, *S. bahiensis*, ‘Umbucajazinho’, the ‘venulosa’ accession, *S. mombin*, ‘Siriumbu’, *S. purpurea*, *S. purpurea* ‘Umbuguela’, *S. dulcis* and *S. dulcis* ‘Mirin’) are deposited in the NCBI Sequence Read Archive under BioProject PRJNA935660, and the run accession of each library is listed in Table S1. The plastome sequences re-assembled for comparison correspond to GenBank accessions KU756561 (*S. bahiensis*) and KU756562 (*S. tuberosa*); the *S. mombin* plastome is available under GenBank accession KY828469, and the plastomes of the remaining accessions were obtained in Martins et al. (2025). The GenBank psbA-trnH, rps16 intron and nuclear ETS records used to verify the identity of the accessions are summarized in Table S13 and listed with their accession numbers in Supplementary Data S1. All analysis scripts, covering read processing, mapping, genotyping, ABBA-BABA tests, hybrid index, analyses of *S. venulosa*-specific sites, rDNA copy typing, comparison with GenBank sequences and simulations, are provided as Supplementary Data S1 together with the source data of every figure and table, and are archived in Zenodo (https://doi.org/10.5281/zenodo.24116167). Software versions and parameters are listed in Table S12. Intermediate files that are too large for public archiving, such as read alignments (BAM) and variant calls (VCF), can be regenerated from the raw reads with the scripts provided and are available from the corresponding author upon reasonable request. No restrictions apply to the reuse of these data, which may be used with appropriate citation of this article.

## Supplementary material

**Supplementary Information** (Word file): Supplementary Methods S1–S13; Fig. S1 Sequencing data and mapping; Fig. S2 Tree-likeness of nuclear distances; Fig. S3 Triangle plots; Fig. S4 ABBA-BABA tests; Fig. S5 Pairwise relatedness and paternity exclusion; Fig. S6 Quantification of rDNA copy types; Fig. S7 Comparison of re-assembled plastomes; Fig. S8 Validation by simulation; Fig. S9 Comparison with GenBank sequences of other authors; Fig. S10 Cytogenetic characterization of ‘Umbuguela’ (DAPI and CMA). **Supplementary Tables S1–S13** (Excel file). **Supplementary Data S1**: scripts and source data.

