## Supplementary for "Recurrent first-generation hybridization explains cytonuclear discordance in *Spondias*(Anacardiaceae)": count_sites.awk

```
# Count callable sites, heterozygous SNPs and homozygous-ALT SNPs per sample
# from an ALL-SITES multisample VCF, with the SAME filters on numerator and denominator.
#
# Input (from bcftools query, see snp_density_v2.sh):
#   CHROM POS REF ALT QUAL [GT:DP:AD per sample ...]
# Variables (-v): samples="s1,s2,..."  maxdp="m1,m2,..."  mindp=5  minqual=30  minab=0.2
# Output: sample  callable_bp  het  hom_alt  het_lowAB_removed
BEGIN {
    FS = "\t"
    ns = split(samples, S, ",")
    split(maxdp, MX, ",")
}
{
    ref = $3; alt = $4; qual = $5
    if (length(ref) != 1) next                       # indels / MNPs out
    nalt = (alt == ".") ? 0 : split(alt, A, ",")
    for (k = 1; k <= nalt; k++) if (length(A[k]) != 1 || A[k] == "*") next
    variant = (nalt > 0)
    if (variant && (qual == "." || qual + 0 < minqual)) next   # low-confidence variant site: skip for everyone

    for (i = 1; i <= ns; i++) {
        split($(5 + i), F, ":")
        gt = F[1]; dp = F[2] + 0
        if (gt ~ /\./) continue                       # missing genotype
        if (dp < mindp || dp > MX[i] + 0) continue    # depth window (same for numerator and denominator)
        split(gt, G, /[\/|]/); a = G[1]; b = G[2]
        if (a == 0 && b == 0) { callable[i]++; continue }
        n = split(F[3], AD, ",")
        if (a != b) {                                 # heterozygous: allele balance check
            if (F[3] == "" || F[3] == ".") { het[i]++; callable[i]++; continue }  # no AD in VCF: no AB filter
            da = AD[a + 1] + 0; db = AD[b + 1] + 0
            if (da + db == 0) continue
            mn = (da < db ? da : db) / (da + db)
            if (mn < minab) { lowab[i]++; continue }  # likely error/paralog: not callable
            het[i]++; callable[i]++
        } else {                                      # homozygous ALT
            homalt[i]++; callable[i]++
        }
    }
}
END {
    for (i = 1; i <= ns; i++)
        printf "%s\t%d\t%d\t%d\t%d\n", S[i], callable[i], het[i], homalt[i], lowab[i]
}
```
