## Supplementary for "Recurrent first-generation hybridization explains cytonuclear discordance in *Spondias*(Anacardiaceae)": heterozygosity_angsd.sh

```
#!/usr/bin/env bash
# Robustness check for low coverage (~2-6x): per-individual genome-wide heterozygosity from
# genotype likelihoods (no hard genotype calls), as recommended for low-depth data.
# Heterozygosity = proportion of heterozygous sites = second value of the folded per-sample SFS.
# Requirements: ANGSD >= 0.940 (angsd, realSFS).
set -euo pipefail
export LC_ALL=C   # decimal point "." regardless of the system locale (pt_BR uses ",")

REF="ref/Spondias_tuberosa.fa"
BAM_DIR="bam"
MASK_BED=""          # optional: angsd -sites file with regions to KEEP (non-repetitive), "" = none
OUT="resultados_angsd"
THREADS=8
MIN_DP=3             # ANGSD models detection probability, so a lower minimum than snp_density_v2.sh is fine
MAXDP_FLOOR=10
mkdir -p "$OUT"

printf "Sample\tMean_depth\tHeterozygosity\tHet_per_kb\n" > "$OUT/heterozygosity_angsd.tsv"
while IFS=$'\t' read -r s md; do
    bam="$BAM_DIR/$s.bam"
    maxd=$(awk -v m="$md" -v fl="$MAXDP_FLOOR" 'BEGIN {x = int(2.5 * m + 0.5); if (x < fl) x = fl; printf "%d", x}')
    SITES=()
    [ -n "$MASK_BED" ] && SITES=(-sites "$MASK_BED")
    rm -f "$OUT/$s".saf.* "$OUT/$s".arg "$OUT/$s".ml    # leftovers from a failed run break realSFS
    # depth filters in ANGSD need -doCounts 1; -setMinDepthInd/-setMaxDepthInd act per individual
    angsd -i "$bam" -ref "$REF" -anc "$REF" -dosaf 1 -GL 2 -P "$THREADS" \
          -minMapQ 20 -minQ 20 -C 50 -baq 1 -uniqueOnly 1 -remove_bads 1 \
          -doCounts 1 -setMinDepthInd "$MIN_DP" -setMaxDepthInd "$maxd" \
          ${SITES[@]+"${SITES[@]}"} -out "$OUT/$s"
    if [ ! -s "$OUT/$s.saf.gz" ] || [ "$(stat -c %s "$OUT/$s.saf.gz")" -lt 1000 ]; then
        echo "ERROR: angsd produced no SAF for $s (see $OUT/$s.arg); stopping"; exit 1
    fi
    realSFS "$OUT/$s.saf.idx" -fold 1 -P "$THREADS" > "$OUT/$s.ml"
    awk -v s="$s" -v md="$md" '{printf "%s\t%s\t%.6f\t%.4f\n", s, md, $2 / ($1 + $2), 1000 * $2 / ($1 + $2)}' \
        "$OUT/$s.ml" >> "$OUT/heterozygosity_angsd.tsv"
done < resultados_v2/mean_depth.tsv   # produced by snp_density_v2.sh (sample <tab> mean depth)

cat "$OUT/heterozygosity_angsd.tsv"
```
