## Supplementary for "Recurrent first-generation hybridization explains cytonuclear discordance in *Spondias*(Anacardiaceae)": map_reads.sh

```
#!/usr/bin/env bash
# Map trimmed reads of each accession to the S. tuberosa reference with BWA-MEM and produce
# analysis-ready BAMs (bam/<sample>.bam: sorted, duplicates removed, indexed).
#
# Why BWA-MEM: in a test on S. purpurea (2 M read pairs) Bowtie2 end-to-end kept 5.7% of reads at
# MAPQ >= 30, BWA-MEM 24.8% (4.3x more). Bowtie2 lowers MAPQ for reads with many mismatches even
# when the position is unique, which penalises accessions ~5-7% divergent from the reference.
#
# Input: samples.tsv, tab-separated, no header:
#   sample <tab> R1.fastq.gz <tab> R2.fastq.gz      (paired-end)
#   sample <tab> reads.fastq.gz <tab>               (single-end: leave the 3rd column empty)
#
# Requirements: bwa >= 0.7.17 (or bwa-mem2: set BWA="bwa-mem2"), samtools >= 1.10
set -euo pipefail
export LC_ALL=C   # decimal point "." regardless of the system locale (pt_BR uses ",")

REF="ref/Spondias_tuberosa.fa"
BWA="bwa"                          # or "bwa-mem2" (faster, same results; needs its own index)
SAMPLES="samples.tsv"
THREADS=16
MIN_MAPQ=20                        # used only for the depth summary; keep it equal to snp_density_v2.sh
OUT="bam"
mkdir -p "$OUT" "$OUT/stats"

[ -f "${REF}.fai" ] || samtools faidx "$REF"
if [ "$BWA" = "bwa" ]; then [ -f "${REF}.bwt" ] || bwa index "$REF"
else [ -f "${REF}.bwt.2bit.64" ] || bwa-mem2 index "$REF"; fi

printf "Sample\tLibrary\tReads_in\tMapped_pct\tMAPQ%s_pct\tDuplicate_pct\tMean_depth_MAPQ%s\n" "$MIN_MAPQ" "$MIN_MAPQ" \
    > "$OUT/stats/mapping_summary.tsv"

while IFS=$'\t' read -r s r1 r2; do
    [ -z "$s" ] && continue
    echo "== $s"
    if [ -n "${r2:-}" ]; then lib="PE"; reads=("$r1" "$r2"); else lib="SE"; reads=("$r1"); fi

    if [ -f "$OUT/$s.bam" ] && [ -f "$OUT/$s.bam.bai" ] && [ -f "$OUT/stats/$s.premarkdup.counts" ]; then
        echo "   $OUT/$s.bam already exists: skipping mapping"
    else
        "$BWA" mem -t "$THREADS" -R "@RG\tID:$s\tSM:$s\tPL:ILLUMINA\tLB:$s" "$REF" "${reads[@]}" \
                2> "$OUT/stats/$s.bwa.log" \
          | samtools fixmate -m -@ 4 - - \
          | samtools sort -@ 4 -m 2G -o "$OUT/$s.sorted.bam" -
        # counts before duplicate removal (primary alignments only)
        tot=$(samtools view -c -F 0x900 "$OUT/$s.sorted.bam")
        map=$(samtools view -c -F 0x904 "$OUT/$s.sorted.bam")
        printf "%s\t%s\n" "$tot" "$map" > "$OUT/stats/$s.premarkdup.counts"
        # remove PCR/optical duplicates
        samtools markdup -r -s -@ 4 "$OUT/$s.sorted.bam" "$OUT/$s.bam" 2> "$OUT/stats/$s.markdup.log"
        samtools index -@ 4 "$OUT/$s.bam"
        rm "$OUT/$s.sorted.bam"
    fi

    read -r tot map < "$OUT/stats/$s.premarkdup.counts"
    kept=$(samtools view -c -F 0x904 "$OUT/$s.bam")
    q=$(samtools view -c -F 0x904 -q "$MIN_MAPQ" "$OUT/$s.bam")
    depth=$(samtools coverage -q "$MIN_MAPQ" -Q 20 "$OUT/$s.bam" \
            | awk 'NR > 1 {L += $3 - $2 + 1; D += $7 * ($3 - $2 + 1)} END {printf "%.2f", D / L}')
    awk -v s="$s" -v lib="$lib" -v t="$tot" -v m="$map" -v k="$kept" -v q="$q" -v d="$depth" \
        'BEGIN {printf "%s\t%s\t%d\t%.2f\t%.2f\t%.2f\t%s\n", s, lib, t, 100*m/t, 100*q/t, 100*(m-k)/m, d}' \
        >> "$OUT/stats/mapping_summary.tsv"
done < "$SAMPLES"

echo "BAMs in $OUT/; summary in $OUT/stats/mapping_summary.tsv"
cat "$OUT/stats/mapping_summary.tsv"
```
