## Supplementary for "Recurrent first-generation hybridization explains cytonuclear discordance in *Spondias*(Anacardiaceae)": plot_snp_density_v2.R

```
# Fig. 3 (revised): heterozygosity and divergence from the S. tuberosa reference per accession
# Input: resultados_v2/snp_density_v2.tsv (from snp_density_v2.sh)
library(ggplot2)
library(readr)
library(dplyr)
library(tidyr)

df <- read_tsv("resultados_v2/snp_density_v2.tsv", show_col_types = FALSE)

# ---- EDIT: BAM file name (Sample column) -> label, in the display order (same order as Figs 1-2)
labels <- c(
  "tuberosa"    = "italic('S. tuberosa')",
  "spondias_sp" = "\"'Umbucajazinho'\"",
  "bahiensis"   = "italic('S. bahiensis')",
  "venulosa"    = "italic('S. venulosa')",
  "mombin"      = "italic('S. mombin')",
  "cera"        = "\"'Siriumbu'\"",
  "purpurea"    = "italic('S. purpurea')",
  "umbuguela"   = "italic('S. purpurea')~\"'Umbuguela'\"",
  "dulcis"      = "italic('S. dulcis')",
  "mirin"       = "italic('S. dulcis')~\"'Mirin'\""
)
stopifnot(all(df$Sample %in% names(labels)))

long <- df %>%
  mutate(Sample = factor(Sample, levels = rev(names(labels)))) %>%
  select(Sample, Callable_bp, Heterozygosity_per_kb, Divergence_from_ref_pct) %>%
  pivot_longer(c(Heterozygosity_per_kb, Divergence_from_ref_pct), names_to = "metric", values_to = "value") %>%
  mutate(metric = factor(metric,
    levels = c("Heterozygosity_per_kb", "Divergence_from_ref_pct"),
    labels = c("Heterozygous sites per kb", "Divergence from S. tuberosa reference (%)")))

p <- ggplot(long, aes(x = value, y = Sample)) +
  geom_segment(aes(x = 0, xend = value, yend = Sample), colour = "#cfcfca", linewidth = 0.8) +
  geom_point(size = 2.6, colour = "#1c5cab") +
  geom_text(aes(label = formatC(value, format = "f", digits = 2)), hjust = -0.35, size = 2.7, colour = "#555555") +
  facet_wrap(~metric, scales = "free_x") +
  scale_y_discrete(labels = function(x) parse(text = labels[x])) +
  scale_x_continuous(expand = expansion(mult = c(0, 0.25))) +
  labs(x = NULL, y = NULL,
       caption = sprintf("Callable sites per accession: %s Mb (depth %s, MAPQ >= 20, BQ >= 20)",
                         paste(range(round(df$Callable_bp / 1e6, 1)), collapse = "-"),
                         "5 to 2.5x mean")) +
  theme_minimal(base_size = 10) +
  theme(panel.grid.major.y = element_blank(), panel.grid.minor = element_blank(),
        strip.text = element_text(face = "bold", hjust = 0),
        plot.caption = element_text(colour = "#6b6b6b", size = 7.5))

ggsave("resultados_v2/Figure3_v2.pdf", p, width = 7.2, height = 3.6)
ggsave("resultados_v2/Figure3_v2.png", p, width = 7.2, height = 3.6, dpi = 300)

# A sanity table to report in the Methods / response letter
print(df %>% select(Sample, Mean_depth, Callable_bp, HET, HOM_ALT, HET_removed_lowAB,
                    Heterozygosity_per_kb, Divergence_from_ref_pct))
```
