## Supplementary for "Recurrent first-generation hybridization explains cytonuclear discordance in *Spondias*(Anacardiaceae)": resample_reads.sh

```
#!/usr/bin/env bash
# Draw a new random subsample of reads for one accession (e.g. S. mombin), WITHOUT replacement,
# uniformly across all its sequencing files, and check that it contains no repeated reads.
#
# Usage:  bash resample_reads.sh <sample> <n_reads> <fastq1.gz> [fastq2.gz ...]
#   e.g.  bash resample_reads.sh mombin 25000000 raw/mombin_run1.fastq.gz raw/mombin_run2.fastq.gz
#
# Use trimmed reads (same BBDuk parameters as the other accessions); if the input is raw,
# trim the output with the same BBDuk command before mapping.
# Requirements: seqtk, GNU coreutils; optional: fastp (library duplication estimate).
set -euo pipefail
export LC_ALL=C

s="$1"; n="$2"; shift 2
OUT="reads_resampled"; SEED=11
mkdir -p "$OUT"
out="$OUT/${s}_n${n}.fastq.gz"

echo "== input files"; for f in "$@"; do echo "   $f"; done

# 1. reads available and repeated read names in the INPUT (should be 0)
total=0
for f in "$@"; do c=$(( $(zcat -f "$f" | wc -l) / 4 )); echo "   $f: $c reads"; total=$((total + c)); done
echo "   total: $total reads"
rep_in=$(zcat -f "$@" | awk 'NR % 4 == 1 {sub(/[ \t].*/, ""); sub(/\/[12]$/, ""); print}' | sort -S 4G | uniq -d | wc -l)
echo "   repeated read names in input: $rep_in"
[ "$rep_in" -gt 0 ] && echo "   WARNING: input files share reads (same file concatenated twice, or overlapping subsamples)."

if [ "$n" -ge "$total" ]; then
    echo "   requested $n >= available $total: using all reads"
    zcat -f "$@" | gzip > "$out"
else
    # 2. one uniform random draw without replacement over ALL files together
    #    (-2 = two-pass mode, low memory; same seed => reproducible)
    tmp="$OUT/${s}.all.fastq.gz"
    if [ "$#" -eq 1 ]; then ln -sf "$(readlink -f "$1")" "$tmp"          # single file: use it directly
    elif printf '%s\n' "$@" | grep -qv '\.gz$'; then zcat -f "$@" | gzip -1 > "$tmp"
    else cat "$@" > "$tmp"; fi                                            # concatenated gzip is valid gzip
    seqtk sample -2 -s "$SEED" "$tmp" "$n" | gzip > "$out"
    rm "$tmp"
fi

# 3. checks on the subsample
got=$(( $(zcat "$out" | wc -l) / 4 ))
rep_out=$(zcat "$out" | awk 'NR % 4 == 1 {sub(/[ \t].*/, ""); print}' | sort -S 4G | uniq -d | wc -l)
echo "== subsample: $out"
echo "   reads: $got   repeated read names: $rep_out   (must be 0)"

# 4. optional: library duplication rate (sequence level) before mapping
if command -v fastp > /dev/null; then
    fastp -i "$out" -o /dev/null -j "$OUT/${s}.fastp.json" -h /dev/null -w 8 2> /dev/null
    dup=$(grep -A2 '"duplication"' "$OUT/${s}.fastp.json" | grep -o '[0-9]*\.[0-9]*' | head -1)
    echo "   fastp duplication rate: $dup  (compare with the other accessions)"
fi

cat <<EOF

Next:
  1. point samples.tsv to the new file:   $s<TAB>$out
  2. remove the old mapping so it is redone:
       rm -f bam/$s.bam bam/$s.bam.bai bam/stats/$s.premarkdup.counts
  3. bash map_reads.sh     (only $s is remapped)
EOF
```
