## Supplementary for "Recurrent first-generation hybridization explains cytonuclear discordance in *Spondias*(Anacardiaceae)": snp_density_v2.sh

```
#!/usr/bin/env bash
# SNP density and heterozygosity per accession, mapped against the S. tuberosa reference.
#
# What changed relative to the original script:
#   1. Joint (multisample) calling over ALL sites, so invariant positions are kept.
#   2. Numerator (SNPs) and denominator (callable bp) come from the same sites and the same
#      filters: min depth, max depth (2.5x the sample mean), MAPQ >= MIN_MAPQ, base Q >= 20.
#      In the original, SNPs were counted at any depth but callable bp only at depth >= 10,
#      which at ~6x coverage inflates densities 5-10x (more in accessions that map fewer reads).
#   3. Indels and MNPs excluded (the original counted them as SNPs).
#   4. Heterozygous calls need allele balance >= 0.2 (removes errors and collapsed paralogs).
#   5. Optional mask of repeats (BED) to avoid repetitive regions.
#   6. Output TSV with real tabs and newlines.
#
# Requirements: samtools >= 1.10, bcftools >= 1.10, GNU awk, xargs.
# Usage: bash snp_density_v2.sh
set -euo pipefail
export LC_ALL=C   # decimal point "." regardless of the system locale (pt_BR uses ",")
SCRIPT_DIR="$(cd "$(dirname "${BASH_SOURCE[0]}")" && pwd)"
AWK_COUNT="$SCRIPT_DIR/count_sites.awk"   # must sit next to this script
[ -f "$AWK_COUNT" ] || { echo "ERROR: $AWK_COUNT not found (put count_sites.awk in the same folder as this script)"; exit 1; }

REF="ref/Spondias_tuberosa.fa"     # chromosome-scale reference (indexed: samtools faidx)
BAM_DIR="bam"                      # one BAM per accession, sorted + indexed; file name = sample name
MASK_BED=""                        # optional: BED of repeats to exclude (e.g. RepeatMasker output); "" = none
MIN_CHR_LEN=1000000                # analyse only chromosomes/scaffolds >= this length
MIN_MAPQ=20                        # minimum mapping quality (BWA-MEM); same value as map_reads.sh
MIN_DP=5                           # minimum depth per sample at a site
MAXDP_FACTOR=2.5                   # maximum depth = factor x sample mean depth ...
MAXDP_FLOOR=10                     # ... but never below this (low-coverage samples, e.g. 1.8x -> 4 < MIN_DP)
MIN_QUAL=30                        # minimum QUAL for variant sites
MIN_AB=0.2                         # minimum minor-allele fraction for a heterozygous call
JOBS=8                             # chromosomes processed in parallel
OUT="resultados_v2"

mkdir -p "$OUT/per_chr"
ls "$BAM_DIR"/*.bam > "$OUT/bams.txt"
SAMPLES=$(xargs -n1 basename -s .bam < "$OUT/bams.txt" | paste -sd,)
awk -v m="$MIN_CHR_LEN" '$2 >= m {print $1}' "${REF}.fai" > "$OUT/chroms.txt"

# ---------------------------------------------------------------- 1. mean depth per sample (MAPQ >= MIN_MAPQ)
: > "$OUT/mean_depth.tsv"
while read -r bam; do
    s=$(basename "$bam" .bam)
    md=$(samtools coverage -q "$MIN_MAPQ" -Q 20 "$bam" \
         | awk 'NR == FNR {keep[$1]; next} FNR > 1 && ($1 in keep) {L += $3 - $2 + 1; D += $7 * ($3 - $2 + 1)}
                END {printf "%.3f", D / L}' "$OUT/chroms.txt" -)
    printf "%s\t%s\n" "$s" "$md" >> "$OUT/mean_depth.tsv"
    echo "mean depth $s = ${md}x"
done < "$OUT/bams.txt"
MAXDP=$(awk -v f="$MAXDP_FACTOR" -v fl="$MAXDP_FLOOR" '{m = int($2 * f + 0.5); if (m < fl) m = fl; printf "%s%d", (NR > 1 ? "," : ""), m}' "$OUT/mean_depth.tsv")
echo "max depth per sample: $MAXDP"

# ---------------------------------------------------------------- 2. joint all-sites calling, streamed to the counter
run_chr() {
    chr="$1"
    T_OPT=()
    [ -n "$MASK_BED" ] && T_OPT=(-T "^$MASK_BED")
    bcftools mpileup -f "$REF" -b "$OUT/bams.txt" -r "$chr" ${T_OPT[@]+"${T_OPT[@]}"} \
            -q "$MIN_MAPQ" -Q 20 -a FORMAT/AD,FORMAT/DP --max-depth 1000 -Ou 2> /dev/null \
      | bcftools call -m -Ou \
      | bcftools view -V indels -Ou \
      | bcftools query -f '%CHROM\t%POS\t%REF\t%ALT\t%QUAL[\t%GT:%DP:%AD]\n' \
      | awk -v samples="$SAMPLES" -v maxdp="$MAXDP" -v mindp="$MIN_DP" -v minqual="$MIN_QUAL" \
            -v minab="$MIN_AB" -f "$AWK_COUNT" > "$OUT/per_chr/${chr}.tsv"
    echo "done $chr"
}
export -f run_chr
export MIN_MAPQ AWK_COUNT REF OUT MASK_BED SAMPLES MAXDP MIN_DP MIN_QUAL MIN_AB
xargs -a "$OUT/chroms.txt" -P "$JOBS" -I{} bash -c 'run_chr "$@"' _ {}

# ---------------------------------------------------------------- 3. sum chromosomes and compute metrics
printf "Sample\tMean_depth\tCallable_bp\tHET\tHOM_ALT\tHET_removed_lowAB\tHeterozygosity_per_kb\tHOM_ALT_per_kb\tDivergence_from_ref_pct\tHET_fraction\n" \
    > "$OUT/snp_density_v2.tsv"
cat "$OUT"/per_chr/*.tsv \
  | awk 'NR == FNR {md[$1] = $2; next}
         {c[$1] += $2; h[$1] += $3; a[$1] += $4; l[$1] += $5}
         END {for (s in c) printf "%s\t%.2f\t%d\t%d\t%d\t%d\t%.4f\t%.4f\t%.4f\t%.4f\n",
                 s, md[s], c[s], h[s], a[s], l[s], 1000 * h[s] / c[s], 1000 * a[s] / c[s],
                 100 * (a[s] + 0.5 * h[s]) / c[s], h[s] / (h[s] + a[s])}' "$OUT/mean_depth.tsv" - \
  | sort >> "$OUT/snp_density_v2.tsv"

echo "Results: $OUT/snp_density_v2.tsv"
column -t "$OUT/snp_density_v2.tsv" 2> /dev/null || cat "$OUT/snp_density_v2.tsv"
```
