## Supplementary for "Recurrent first-generation hybridization explains cytonuclear discordance in *Spondias*(Anacardiaceae)": analysis.py

```
"""Distance-based exploration of reticulation for Spondias Fig. 1.

Inputs : data/skmer.phy, data/vcf2dis.phy (PHYLIP square matrices)
Outputs: results/*.tsv, results/*.nex, results/*.json

Analyses
  1. Neighbour-joining tree of each matrix
  2. Holland et al. (2002) delta score and Q-residual per taxon
  3. Exhaustive triplet scan: for every focal taxon H and every pair (A, B),
     excess e = [d(H,A) + d(H,B) - d(A,B)] / d(A,B) and balance b = d(H,A)/(d(H,A)+d(H,B))
  4. Optimal circular split system (exhaustive search over circular orderings,
     non-negative least squares), i.e. the NeighborNet model fitted exactly.
"""
import itertools, json, os, sys
import numpy as np
from scipy.optimize import nnls

os.makedirs("results", exist_ok=True)

NAMES = {
    # skmer labels
    "bahiensis": "S. bahiensis", "cera": "Siriumbu", "dulcis": "S. dulcis",
    "mirin": "S. dulcis 'Mirin'", "mombin": "S. mombin", "purpurea": "S. purpurea",
    "spondias_sp": "Umbucajazinho", "tuberosa": "S. tuberosa",
    "umbuguela": "S. purpurea 'Umbuguela'", "venulosa": "S. venulosa",
    # VCF2Dis labels (truncated)
    "bahien": "S. bahiensis", "cera.b": "Siriumbu", "mirin.": "S. dulcis 'Mirin'",
    "purpur": "S. purpurea", "spondi": "Umbucajazinho", "tubero": "S. tuberosa",
    "umbugu": "S. purpurea 'Umbuguela'", "venulo": "S. venulosa",
}
ORDER = ["S. tuberosa", "Umbucajazinho", "S. bahiensis", "S. venulosa", "S. mombin",
         "Siriumbu", "S. purpurea", "S. purpurea 'Umbuguela'", "S. dulcis", "S. dulcis 'Mirin'"]


def read_phylip(path):
    with open(path) as fh:
        lines = [l.split() for l in fh if l.strip()]
    n = int(lines[0][0])
    labs = [NAMES[l[0]] for l in lines[1:n + 1]]
    D = np.array([[float(x) for x in l[1:n + 1]] for l in lines[1:n + 1]])
    idx = [labs.index(t) for t in ORDER]
    D = D[np.ix_(idx, idx)]
    assert np.allclose(D, D.T, atol=1e-9)
    return D


# ---------------------------------------------------------------- NJ
def nj(D, labels):
    D = D.copy().astype(float)
    nodes = list(labels)
    while len(nodes) > 3:
        n = len(nodes)
        r = D.sum(1)
        Q = (n - 2) * D - r[:, None] - r[None, :]
        np.fill_diagonal(Q, np.inf)
        i, j = np.unravel_index(np.argmin(Q), Q.shape)
        li = 0.5 * D[i, j] + (r[i] - r[j]) / (2 * (n - 2))
        lj = D[i, j] - li
        new = f"({nodes[i]}:{max(li,0):.6f},{nodes[j]}:{max(lj,0):.6f})"
        dnew = 0.5 * (D[i] + D[j] - D[i, j])
        keep = [k for k in range(n) if k not in (i, j)]
        D2 = np.zeros((len(keep) + 1, len(keep) + 1))
        D2[:-1, :-1] = D[np.ix_(keep, keep)]
        D2[-1, :-1] = D2[:-1, -1] = dnew[keep]
        nodes = [nodes[k] for k in keep] + [new]
        D = D2
    a, b, c = nodes
    la = 0.5 * (D[0, 1] + D[0, 2] - D[1, 2]); lb = D[0, 1] - la; lc = D[0, 2] - la
    return f"({a}:{la:.6f},{b}:{lb:.6f},{c}:{lc:.6f});"


# ---------------------------------------------------------------- delta scores
def delta_scores(D):
    n = len(D)
    Dn = D / D[np.triu_indices(n, 1)].mean()
    dsum = {i: [] for i in range(n)}; qsum = {i: [] for i in range(n)}
    allq = []
    for a, b, c, d in itertools.combinations(range(n), 4):
        s = sorted([Dn[a, b] + Dn[c, d], Dn[a, c] + Dn[b, d], Dn[a, d] + Dn[b, c]], reverse=True)
        delta = 0.0 if s[0] == s[2] else (s[0] - s[1]) / (s[0] - s[2])
        q = (s[0] - s[1]) ** 2
        allq.append(delta)
        for t in (a, b, c, d):
            dsum[t].append(delta); qsum[t].append(q)
    return ({ORDER[i]: float(np.mean(dsum[i])) for i in range(n)},
            {ORDER[i]: float(np.mean(qsum[i])) for i in range(n)},
            float(np.mean(allq)))


# ---------------------------------------------------------------- triplet scan
def triplet_scan(D):
    n = len(D); rows = []
    for h in range(n):
        for a, b in itertools.combinations([k for k in range(n) if k != h], 2):
            e = (D[h, a] + D[h, b] - D[a, b]) / D[a, b]
            bal = D[h, a] / (D[h, a] + D[h, b])
            rows.append((ORDER[h], ORDER[a], ORDER[b], e, bal))
    return rows


# ---------------------------------------------------------------- circular splits
PAIRS = list(itertools.combinations(range(10), 2))


def circular_fit(D, order):
    n = len(order)
    pos = {t: k for k, t in enumerate(order)}
    splits = [(i, j) for i in range(1, n) for j in range(i, n)]  # positions i..j (exclude pos 0)
    A = np.zeros((len(PAIRS), len(splits)))
    for s, (i, j) in enumerate(splits):
        for p, (x, y) in enumerate(PAIRS):
            A[p, s] = (i <= pos[x] <= j) != (i <= pos[y] <= j)
    d = np.array([D[x, y] for x, y in PAIRS])
    w, res = nnls(A, d)
    return w, res, splits


def best_circular(D):
    n = len(D); best = (np.inf, None)
    d = np.array([D[x, y] for x, y in PAIRS])
    for perm in itertools.permutations(range(1, n)):
        if perm[0] > perm[-1]:
            continue  # reflection
        order = (0,) + perm
        w, res, _ = circular_fit(D, order)
        if res < best[0]:
            best = (res, order)
    res, order = best
    w, res, splits = circular_fit(D, order)
    fit = 100 * (1 - res ** 2 / (d ** 2).sum())
    out = []
    for (i, j), wt in zip(splits, w):
        if wt > 1e-9:
            side = sorted(ORDER[order[k]] for k in range(i, j + 1))
            out.append({"taxa": side, "weight": float(wt), "trivial": len(side) in (1, n - 1)})
    return [ORDER[k] for k in order], out, float(fit)


def write_nexus(D, path):
    with open(path, "w") as fh:
        fh.write("#NEXUS\nBEGIN taxa;\n  DIMENSIONS ntax=10;\n  TAXLABELS\n")
        for t in ORDER:
            fh.write(f"    '{t}'\n")
        fh.write("  ;\nEND;\nBEGIN distances;\n  DIMENSIONS ntax=10;\n  FORMAT labels=left diagonal triangle=both;\n  MATRIX\n")
        for i, t in enumerate(ORDER):
            fh.write(f"    '{t}' " + " ".join(f"{x:.8f}" for x in D[i]) + "\n")
        fh.write("  ;\nEND;\n")


if __name__ == "__main__":
    summary = {}
    for name in ("skmer", "vcf2dis"):
        D = read_phylip(f"data/{name}.phy")
        write_nexus(D, f"results/{name}_distances.nex")
        tree = nj(D, ["'" + t + "'" for t in ORDER])
        open(f"results/{name}_NJ.nwk", "w").write(tree + "\n")
        dl, qr, dall = delta_scores(D)
        with open(f"results/{name}_delta_scores.tsv", "w") as fh:
            fh.write("taxon\tdelta\tQ_residual\n")
            for t in sorted(dl, key=dl.get, reverse=True):
                fh.write(f"{t}\t{dl[t]:.4f}\t{qr[t]:.5f}\n")
        rows = triplet_scan(D)
        with open(f"results/{name}_triplet_scan.tsv", "w") as fh:
            fh.write("focal\tparent_A\tparent_B\texcess_e\tbalance_dHA_over_sum\trank_within_focal\n")
            for h in ORDER:
                sub = sorted([r for r in rows if r[0] == h], key=lambda r: r[3])
                for k, r in enumerate(sub, 1):
                    fh.write(f"{r[0]}\t{r[1]}\t{r[2]}\t{r[3]:.4f}\t{r[4]:.3f}\t{k}\n")
        order, splits, fit = best_circular(D)
        json.dump({"order": order, "splits": splits, "fit": fit},
                  open(f"results/{name}_circular_splits.json", "w"), indent=1)
        summary[name] = {"delta_overall": dall, "fit": fit, "order": order}
        print(name, "delta overall", round(dall, 3), "fit", round(fit, 2))
        print("  order:", order)
    json.dump(summary, open("results/summary.json", "w"), indent=1)
```
