## Supplementary for "Recurrent first-generation hybridization explains cytonuclear discordance in *Spondias*(Anacardiaceae)": ingroup.py

```
"""Optimal circular split systems without the S. dulcis outgroup (8 ingroup taxa)."""
import itertools, json
import numpy as np
from scipy.optimize import nnls
import analysis as A

KEEP = [t for t in A.ORDER if not t.startswith("S. dulcis")]
idx = [A.ORDER.index(t) for t in KEEP]
n = len(KEEP); PAIRS = list(itertools.combinations(range(n), 2))

def fit(D, order):
    pos = {t: k for k, t in enumerate(order)}
    splits = [(i, j) for i in range(1, n) for j in range(i, n)]
    M = np.array([[(i <= pos[x] <= j) != (i <= pos[y] <= j) for (i, j) in splits] for x, y in PAIRS], float)
    d = np.array([D[x, y] for x, y in PAIRS])
    w, r = nnls(M, d)
    return w, r, splits, d

for name in ("skmer", "vcf2dis"):
    D = A.read_phylip(f"data/{name}.phy")[np.ix_(idx, idx)]
    best = min(((fit(D, (0,) + p)[1], (0,) + p) for p in itertools.permutations(range(1, n)) if p[0] < p[-1]))
    order = best[1]; w, r, splits, d = fit(D, order)
    out = [{"taxa": sorted(KEEP[order[k]] for k in range(i, j + 1)), "weight": float(x),
            "trivial": j - i + 1 in (1, n - 1)} for (i, j), x in zip(splits, w) if x > 1e-9]
    res = {"order": [KEEP[k] for k in order], "splits": out, "fit": float(100 * (1 - r**2 / (d**2).sum()))}
    json.dump(res, open(f"results/{name}_ingroup_circular_splits.json", "w"), indent=1)
    tot = sum(s["weight"] for s in out if not s["trivial"])
    print("==", name, "fit %.2f" % res["fit"], res["order"])
    for s in sorted(out, key=lambda s: -s["weight"]):
        if not s["trivial"]: print(f"  {100*s['weight']/tot:5.1f}%  {s['taxa']}")
```
