## Supplementary for "Recurrent first-generation hybridization explains cytonuclear discordance in *Spondias*(Anacardiaceae)": analysis.py

```
"""Quantitative analysis of the RepeatExplorer2 comparative run (Spondias, 10 accessions).

Inputs : data/cluster_table.tsv (CLUSTER_TABLE.csv), data/counts.tsv (COMPARATIVE_ANALYSIS_COUNTS.csv)
Outputs: results/*.tsv / *.json
"""
import csv, io, itertools, json, re, sys
import numpy as np
from scipy.optimize import nnls

sys.path.insert(0, "/home/claude/fig1")
import analysis as F1  # nj, delta scores, circular split fit helpers

SAMPLES = {"tube": "S. tuberosa", "spon": "Umbucajazinho", "bahi": "S. bahiensis", "venu": "S. venulosa",
           "momb": "S. mombin", "cera": "Siriumbu", "purp": "S. purpurea", "umbu": "S. purpurea 'Umbuguela'",
           "dulc": "S. dulcis", "miri": "S. dulcis 'Mirin'"}
ORDER = list(SAMPLES)


# ---------------------------------------------------------------- read inputs
def read_counts(path):
    lines = open(path).read().splitlines()
    totals = [int(x) for x in lines[0].split("\t")[1:] if x.strip()]
    hdr = [h.strip('"') for h in lines[2].split("\t")]
    cols = hdr[2:]
    tot = dict(zip(cols, totals))
    counts = {}
    for l in lines[3:]:
        f = l.split("\t")
        if len(f) < 3:
            continue
        counts[int(f[0])] = dict(zip(cols, map(int, f[2:])))
    return counts, tot


def read_table(path):
    txt = open(path).read()
    body = txt[txt.index('"Cluster"'):]
    rows = list(csv.reader(io.StringIO(body), delimiter="\t"))
    hdr = rows[0]; out = {}
    for r in rows[1:]:
        if not r or not r[0].strip():
            continue
        d = dict(zip(hdr, r))
        custom = re.findall(r"([\d.]+)% (\w+)", d["annotations_summary_custom"])
        out[int(d["Cluster"])] = {"auto": d["Automatic_annotation"], "tarean": d["TAREAN_annotation"],
                                  "custom": [(float(p), n) for p, n in custom], "size": int(d["Size"])}
    return out


def category(a):
    auto, tar = a["auto"], a["tarean"]
    sat_custom = sum(p for p, n in a["custom"] if "Sat" in n or "sat" in n)
    if "organelle" in auto:
        return "Organelle (plastid/mito)"
    if "rDNA" in auto:
        return "5S rDNA" if "5S" in auto else "45S rDNA"
    if "mobile_element" in auto:
        if "Athila" in auto: return "Ty3/gypsy Athila"
        if "Tat" in auto or "Retand" in auto: return "Ty3/gypsy Tat/Retand"
        if "CRM" in auto: return "Ty3/gypsy CRM"
        if "Ty3" in auto: return "Ty3/gypsy other"
        if "Angela" in auto: return "Ty1/copia Angela"
        if "Ty1" in auto: return "Ty1/copia other"
        if "LINE" in auto: return "LINE"
        if "Class_II" in auto: return "DNA transposons"
        return "LTR unclassified"
    if "satellite" in auto or "satellite" in tar.lower() or sat_custom >= 50:
        return "Satellite DNA"
    return "Unclassified"


def sat_label(a):
    top = [n for p, n in sorted(a["custom"], reverse=True) if p >= 10][:3]
    return "/".join(top) if top else ""


# ---------------------------------------------------------------- analyses
def bray_curtis(P):
    n = P.shape[0]; D = np.zeros((n, n))
    for i in range(n):
        for j in range(n):
            D[i, j] = np.abs(P[i] - P[j]).sum() / (P[i] + P[j]).sum()
    return D


def mixture_scan(P, names):
    """For every focal H and pair (A,B): best alpha in [0,1] with H ~ alpha*A + (1-alpha)*B.
    Reports relative residual of the mixture vs. the best single taxon (any taxon != H)."""
    n = len(names); rows = []
    for h in range(n):
        others = [k for k in range(n) if k != h]
        single = {k: np.linalg.norm(P[h] - P[k]) for k in others}
        best_single = min(single.values())
        for a, b in itertools.combinations(others, 2):
            d = P[a] - P[b]
            alpha = float(np.clip(np.dot(P[h] - P[b], d) / np.dot(d, d), 0, 1))
            res = np.linalg.norm(P[h] - (alpha * P[a] + (1 - alpha) * P[b]))
            rows.append({"focal": names[h], "A": names[a], "B": names[b], "alpha_A": alpha,
                         "residual": float(res), "best_single": float(best_single),
                         "gain": float(1 - res / best_single)})
    return rows


def circular(D, names):
    """Optimal circular split system (exhaustive over orderings) for len(names) <= 10."""
    n = len(names); pairs = list(itertools.combinations(range(n), 2))
    d = np.array([D[x, y] for x, y in pairs])

    def fit(order):
        pos = {t: k for k, t in enumerate(order)}
        sp = [(i, j) for i in range(1, n) for j in range(i, n)]
        M = np.array([[(i <= pos[x] <= j) != (i <= pos[y] <= j) for i, j in sp] for x, y in pairs], float)
        w, r = nnls(M, d)
        return w, r, sp
    best = min((fit((0,) + p)[1], (0,) + p) for p in itertools.permutations(range(1, n)) if p[0] < p[-1])
    order = best[1]; w, r, sp = fit(order)
    out = [{"taxa": sorted(names[order[k]] for k in range(i, j + 1)), "weight": float(x),
            "trivial": j - i + 1 in (1, n - 1)} for (i, j), x in zip(sp, w) if x > 1e-12]
    return {"order": [names[k] for k in order], "splits": out, "fit": float(100 * (1 - r ** 2 / (d ** 2).sum()))}


if __name__ == "__main__":
    counts, tot = read_counts("data/counts.tsv")
    ann = read_table("data/cluster_table.tsv")
    cls = sorted(ann)  # clusters above the annotation threshold
    cat = {c: category(ann[c]) for c in cls}
    names = [SAMPLES[s] for s in ORDER]

    # genome proportion: % of NUCLEAR reads (organellar reads in annotated clusters removed from the denominator)
    org = {s: sum(counts[c][s] for c in cls if cat[c] == "Organelle (plastid/mito)") for s in ORDER}
    prop = {c: {s: 100 * counts[c][s] / (tot[s] - org[s]) for s in ORDER} for c in cls}
    with open("results/cluster_proportions.tsv", "w") as fh:
        fh.write("cluster\tcategory\tsatellite_hits\t" + "\t".join(names) + "\n")
        for c in cls:
            fh.write(f"CL{c}\t{cat[c]}\t{sat_label(ann[c])}\t" + "\t".join(f"{prop[c][s]:.4f}" for s in ORDER) + "\n")

    # composition by category
    cats = sorted(set(cat.values()))
    comp = {k: {s: sum(prop[c][s] for c in cls if cat[c] == k) for s in ORDER} for k in cats}
    clustered_total = {s: 100 * sum(counts[c][s] for c in cls) / tot[s] for s in ORDER}
    with open("results/composition_by_category.tsv", "w") as fh:
        fh.write("category\t" + "\t".join(names) + "\n")
        for k in cats:
            fh.write(k + "\t" + "\t".join(f"{comp[k][s]:.3f}" for s in ORDER) + "\n")
        fh.write("Total in top clusters\t" + "\t".join(f"{clustered_total[s]:.3f}" for s in ORDER) + "\n")
        fh.write("Organellar reads (excluded from denominator)\t" + "\t".join(str(org[s]) for s in ORDER) + "\n")
        fh.write("Reads analysed\t" + "\t".join(str(tot[s]) for s in ORDER) + "\n")

    # nuclear repeat matrix (organelles excluded); all clusters and satellites only
    nuc = [c for c in cls if cat[c] != "Organelle (plastid/mito)"]
    sat = [c for c in nuc if cat[c] == "Satellite DNA"]
    out = {}
    for label, sub in (("all_repeats", nuc), ("satellites", sat)):
        P = np.array([[prop[c][s] for c in sub] for s in ORDER])
        D = bray_curtis(P)
        with open(f"results/{label}_braycurtis.phy", "w") as fh:
            fh.write(f"{len(ORDER)}\n")
            for i, s in enumerate(ORDER):
                fh.write(s + "  " + "  ".join(f"{x:.6f}" for x in D[i]) + "\n")
        rows = mixture_scan(P, names)
        with open(f"results/{label}_mixture_scan.tsv", "w") as fh:
            fh.write("focal\tparent_A\tparent_B\talpha_A\tresidual\tbest_single_residual\tgain_vs_single\trank\n")
            for h in names:
                sub_r = sorted([r for r in rows if r["focal"] == h], key=lambda r: r["residual"])
                for k, r in enumerate(sub_r, 1):
                    fh.write(f"{h}\t{r['A']}\t{r['B']}\t{r['alpha_A']:.3f}\t{r['residual']:.4f}\t"
                             f"{r['best_single']:.4f}\t{r['gain']:.3f}\t{k}\n")
        ing = [i for i, s in enumerate(ORDER) if s not in ("dulc", "miri")]
        net = circular(D[np.ix_(ing, ing)], [names[i] for i in ing])
        json.dump(net, open(f"results/{label}_ingroup_circular_splits.json", "w"), indent=1)
        out[label] = {"n_clusters": len(sub), "network_fit": net["fit"]}
    json.dump({"totals": tot, "n_annotated_clusters": len(cls), **out}, open("results/summary.json", "w"), indent=1)
    print(json.dumps(out, indent=1))
```
