## Supplementary for "Recurrent first-generation hybridization explains cytonuclear discordance in *Spondias*(Anacardiaceae)": abbababa_angsd.sh

```
#!/usr/bin/env bash
# ABBA-BABA (Patterson's D) for all ingroup trios with ANGSD -doAbbababa 1.
# One random read per site and individual (pseudo-haploid), which is robust at 2-6x coverage.
# Outgroup: S. dulcis consensus sequence (passed as -anc). Block jackknife over 5-Mb blocks.
#
# Requirements: ANGSD >= 0.940 (+ its R/jackKnife.R), samtools, R
# Output: resultados_abbababa/abbababa_jk.txt  (one line per H1,H2,H3 combination)
set -euo pipefail
export LC_ALL=C

REF="ref/Spondias_tuberosa.fa"
BAM_DIR="bam"
ANGSD_DIR="/home/mpiuser/analises/spondias/SNP/spondias.genome.all/angsd0.940/angsd"   # contains R/jackKnife.R
OUTGROUP="dulcis"                     # outgroup accession (consensus used as ancestral state)
EXCLUDE="dulcis mirin"                # accessions left out of the ingroup
MIN_CHR_LEN=1000000
THREADS=8
OUT="resultados_abbababa"
mkdir -p "$OUT"

awk -v m="$MIN_CHR_LEN" '$2 >= m {print $1 ":"}' "${REF}.fai" > "$OUT/regions.txt"

# 1. outgroup consensus (most frequent base, depth >= 2)
if [ ! -s "$OUT/${OUTGROUP}_anc.fa.fai" ]; then
    angsd -i "$BAM_DIR/$OUTGROUP.bam" -ref "$REF" -doFasta 2 -doCounts 1 -minMapQ 20 -minQ 20 \
          -setMinDepth 2 -rf "$OUT/regions.txt" -P "$THREADS" -out "$OUT/${OUTGROUP}_anc"
    gunzip -f "$OUT/${OUTGROUP}_anc.fa.gz"
    samtools faidx "$OUT/${OUTGROUP}_anc.fa"
fi

# 2. ingroup BAM list and names (same order)
: > "$OUT/bams.txt"; : > "$OUT/names.txt"
for b in "$BAM_DIR"/*.bam; do
    s=$(basename "$b" .bam)
    if ! grep -qw "$s" <<< "$EXCLUDE"; then echo "$b" >> "$OUT/bams.txt"; echo "$s" >> "$OUT/names.txt"; fi
done
echo "ingroup: $(paste -sd' ' "$OUT/names.txt")"

# 3. ABBA/BABA counts in 5-Mb blocks (skipped if already done)
[ -s "$OUT/abbababa.abbababa" ] || angsd -doAbbababa 1 -b "$OUT/bams.txt" -ref "$REF" -anc "$OUT/${OUTGROUP}_anc.fa" -useLast 0 \
      -doCounts 1 -minMapQ 20 -minQ 20 -uniqueOnly 1 -remove_bads 1 -baq 1 -C 50 \
      -blockSize 5000000 -rf "$OUT/regions.txt" -P "$THREADS" -out "$OUT/abbababa"

# 4. block jackknife: D, SE and Z for every trio
# (jackKnife.R reads the .abbababa file itself, so pass its full name)
Rscript "$ANGSD_DIR/R/jackKnife.R" file="$OUT/abbababa.abbababa" indNames="$OUT/names.txt" outfile="$OUT/abbababa_jk"
echo "Next: python3 summarize_D.py $OUT/abbababa_jk.txt"
```
