## Supplementary for "Recurrent first-generation hybridization explains cytonuclear discordance in *Spondias*(Anacardiaceae)": ancestry_tracts.py

```
#!/usr/bin/env python3
"""Ancestry tracts along the chromosomes: are S. bahiensis and Umbucajazinho siblings (same cross type)
or the same genotype (clone)? And does the known mother (S. tuberosa) fit Umbucajazinho?

Idea
  Both are ~75% tuberosa: along each chromosome they alternate between tub/tub segments and tub/X
  segments (X = the non-tuberosa donor). Segment boundaries are crossovers, so:
    - clone / same genotype : the two have tub/X in the SAME windows        (discordance ~ 0)
    - siblings of tub x (tub x X) : independent paternal gametes            (discordance ~ 50% of all windows; tracts start/end at different places)
    - X/X windows (alt fraction ~1) are impossible in a child of a tub mother.

Sites ("X-specific alleles") from the joint tables of call_joint_snps.sh:
  S. tuberosa called homozygous (depth >= --min-dp-ref) for allele A, S. venulosa carries allele B
  (het or hom, depth >= --min-dp-ref), and the M-lineage accessions (--exclude-carriers, default
  mombin purpurea) are called and carry no B read  -> B is an X allele, not an M-shared one.
Per window and accession: read fraction of B summed over those sites (robust at 3-6x; no genotype call).
  f ~ 0 -> tub/tub,  f ~ 0.5 -> tub/X,  f ~ 1 -> X/X  (thresholds 0.15 and 0.75).
  The median f of S. venulosa is printed as a check of how well the X sites capture X ancestry.

Usage
  python3 ancestry_tracts.py --gt-dir resultados_fig4/gt --samples resultados_fig4/samples.txt \
      --focal bahiensis spondias_sp --out resultados_tracts
Outputs: windows.tsv (per window f and state for each focal), summary.txt, tracts.pdf
"""
import argparse, glob, gzip, os, sys
from collections import defaultdict
import numpy as np

p = argparse.ArgumentParser()
p.add_argument("--gt-dir", required=True); p.add_argument("--samples", required=True)
p.add_argument("--out", required=True)
p.add_argument("--tub", default="tuberosa"); p.add_argument("--ven", default="venulosa")
p.add_argument("--focal", nargs="+", default=["bahiensis", "spondias_sp"])
p.add_argument("--exclude-carriers", nargs="*", default=["mombin", "purpurea"])
p.add_argument("--min-dp-ref", type=int, default=4, help="min depth for tub, ven and excluded accessions")
p.add_argument("--max-dp", type=int, default=60, help="skip sites above this depth in any used accession")
p.add_argument("--window", type=int, default=2_000_000)
p.add_argument("--min-reads", type=int, default=60, help="min focal reads at X sites per window")
a = p.parse_args()

S = [l.strip() for l in open(a.samples) if l.strip()]
need = [a.tub, a.ven] + a.focal + a.exclude_carriers
miss = [x for x in need if x not in S]
if miss: sys.exit(f"not in samples file: {miss}")
it, iv = S.index(a.tub), S.index(a.ven)
ifoc = [S.index(x) for x in a.focal]; iex = [S.index(x) for x in a.exclude_carriers]
ns = len(S)

def parse(field):
    """-> (gt code 0/1/2 or -1, depth, ref reads, alt reads)"""
    try:
        gt, dp, ad = field.split(":")
        r, al = (int(v) for v in ad.split(",")[:2])
    except ValueError:
        return -1, 0, 0, 0
    if "." in gt: return -1, r + al, r, al
    x, y = gt.replace("|", "/").split("/")
    return (0 if x == y == "0" else 2 if x == y else 1), r + al, r, al

# win[(chr, w)] -> per focal [reads B, reads total], plus ven and sites
win = defaultdict(lambda: np.zeros((len(ifoc) + 1, 2)))
nsites = defaultdict(int)
for f in sorted(glob.glob(os.path.join(a.gt_dir, "*.tsv.gz"))):
    with gzip.open(f, "rt") as fh:
        for line in fh:
            t = line.rstrip("\n").split("\t")
            if len(t) != ns + 2: continue
            g = [parse(x) for x in t[2:]]
            gt_t, dt, rt, at = g[it]
            if gt_t not in (0, 2) or dt < a.min_dp_ref or dt > a.max_dp: continue
            # B = allele absent from tuberosa
            b_of = (lambda q: q[3]) if gt_t == 0 else (lambda q: q[2])
            if (at if gt_t == 0 else rt) > 0: continue          # tub must show no B read at all
            gv = g[iv]
            if gv[1] < a.min_dp_ref or gv[1] > a.max_dp or b_of(gv) < 2: continue
            bad = False
            for e in iex:
                ge = g[e]
                if ge[1] < a.min_dp_ref or b_of(ge) > 0: bad = True; break
            if bad: continue
            key = (t[0], int(t[1]) // a.window)
            for k, i in enumerate(ifoc):
                gi = g[i]
                if 0 < gi[1] <= a.max_dp:
                    win[key][k, 0] += b_of(gi); win[key][k, 1] += gi[1]
            win[key][-1, 0] += b_of(gv); win[key][-1, 1] += gv[1]
            nsites[key] += 1
    print(f"{os.path.basename(f)} done", file=sys.stderr)

os.makedirs(a.out, exist_ok=True)
keys = sorted(win, key=lambda k: (k[0], k[1]))
fven = np.array([win[k][-1, 0] / max(win[k][-1, 1], 1) for k in keys])
print(f"S. venulosa B-read fraction at X sites: median {np.median(fven):.2f} "
      "(~0.5 = one X copy everywhere, ~1 = X/X)", file=sys.stderr)

# state: 0 tub/tub, 1 tub/X, 2 X/X, -1 too few reads. Thresholds on f (expected 0, 0.5, 1)
def state(b, n):
    if n < a.min_reads: return -1, np.nan
    f = b / n
    return (0 if f < 0.15 else 1 if f < 0.75 else 2), f

rows, ST = [], []
for k in keys:
    st, fs = zip(*(state(*win[k][j]) for j in range(len(ifoc))))
    ST.append(st)
    rows.append((k[0], k[1] * a.window, nsites[k], *[f"{x:.3f}" for x in fs], *st))
ST = np.array(ST)
with open(os.path.join(a.out, "windows.tsv"), "w") as fh:
    fh.write("chrom\tstart\tX_sites\t" + "\t".join(f"f_{x}" for x in a.focal) + "\t"
             + "\t".join(f"state_{x}" for x in a.focal) + "\n")
    for r in rows: fh.write("\t".join(map(str, r)) + "\n")

out = []
for j, x in enumerate(a.focal):
    ok = ST[:, j] >= 0
    c = np.bincount(ST[ok, j], minlength=3)
    out.append(f"{x}: {ok.sum()} windows | tub/tub {c[0]} ({c[0]/ok.sum():.1%})  tub/X {c[1]} "
               f"({c[1]/ok.sum():.1%})  X/X {c[2]} ({c[2]/ok.sum():.1%})")
if len(a.focal) >= 2:
    s1, s2 = ST[:, 0], ST[:, 1]; ok = (s1 >= 0) & (s2 >= 0)
    disc = np.sum(s1[ok] != s2[ok]); anyx = np.sum(ok & ((s1 == 1) | (s2 == 1)))
    out.append(f"\n{a.focal[0]} vs {a.focal[1]}: {ok.sum()} windows called in both")
    out.append(f"  discordant windows: {disc} ({disc/max(ok.sum(),1):.1%} of all; "
               f"{disc/max(anyx,1):.1%} of windows where at least one is tub/X)")
    out.append("  expectation: same genotype ~0% (only noise at tract edges);\n"
               "  siblings of tub x (tub x X): ~50% of all windows (~67% of windows with X in at least one);\n"
               "  tub x bahiensis offspring: child's X windows are a subset (~half) of those of bahiensis.")
    sub = np.sum(ok & (s2 == 1) & (s1 == 0)); sup = np.sum(ok & (s1 == 1) & (s2 == 0))
    out.append(f"  windows tub/X only in {a.focal[0]}: {sup};  only in {a.focal[1]}: {sub}")
out.append("\nX/X windows in a child of a S. tuberosa mother should be ~0 (only noise / low depth).")
txt = "\n".join(out); print(txt)
open(os.path.join(a.out, "summary.txt"), "w").write(txt + "\n")

# plot
try:
    import matplotlib; matplotlib.use("Agg"); import matplotlib.pyplot as plt
    chroms = sorted({k[0] for k in keys}, key=lambda c: (len(c), c))
    fig, axes = plt.subplots(len(chroms), 1, figsize=(10, 0.55 * len(chroms) + 1), sharex=True, squeeze=False)
    col = {0: "#d9d9d9", 1: "#2c7fb8", 2: "#d7301f", -1: "white"}
    for ax, c in zip(axes[:, 0], chroms):
        idx = [i for i, k in enumerate(keys) if k[0] == c]
        for j in range(len(ifoc)):
            for i in idx:
                ax.barh(j, a.window / 1e6, left=keys[i][1] * a.window / 1e6, height=0.8,
                        color=col[int(ST[i, j])], edgecolor="none")
        ax.set_yticks(range(len(ifoc))); ax.set_yticklabels(a.focal, fontsize=6)
        ax.set_ylabel(c, rotation=0, ha="right", va="center", fontsize=7)
        for s in ax.spines.values(): s.set_visible(False)
    axes[-1, 0].set_xlabel("Mb")
    from matplotlib.patches import Patch
    fig.legend([Patch(color=col[i]) for i in (0, 1, 2)], ["tub/tub", "tub/X", "X/X"],
               loc="upper right", ncol=3, fontsize=7, frameon=False)
    fig.tight_layout(); fig.savefig(os.path.join(a.out, "tracts.pdf"))
except Exception as e:
    print(f"plot skipped: {e}", file=sys.stderr)
```
