## Supplementary for "Recurrent first-generation hybridization explains cytonuclear discordance in *Spondias*(Anacardiaceae)": call_joint_snps.sh

```
#!/usr/bin/env bash
# Joint SNP calling of all accessions (same BAMs, filters and depth windows as snp_density_v2.sh),
# exported as a compact per-chromosome table for diagnostic_trios.py.
#
# Output: resultados_fig4/gt/<chr>.tsv.gz  with columns CHROM POS [GT:DP:AD per sample]
#         resultados_fig4/samples.txt      sample order
# Requirements: samtools, bcftools >= 1.10
set -euo pipefail
export LC_ALL=C

REF="ref/Spondias_tuberosa.fa"
BAM_DIR="bam"
MIN_CHR_LEN=1000000
MIN_MAPQ=20
MIN_QUAL=30
JOBS=8
OUT="resultados_fig4"
mkdir -p "$OUT/gt"

ls "$BAM_DIR"/*.bam > "$OUT/bams.txt"
xargs -n1 basename -s .bam < "$OUT/bams.txt" > "$OUT/samples.txt"
awk -v m="$MIN_CHR_LEN" '$2 >= m {print $1}' "${REF}.fai" > "$OUT/chroms.txt"

run_chr() {
    chr="$1"
    bcftools mpileup -f "$REF" -b "$OUT/bams.txt" -r "$chr" -q "$MIN_MAPQ" -Q 20 \
            -a FORMAT/AD,FORMAT/DP --max-depth 1000 -Ou 2> /dev/null \
      | bcftools call -mv -Ou 2> /dev/null \
      | bcftools view -v snps -m2 -M2 -i "QUAL>=$MIN_QUAL" -Ou \
      | bcftools query -f '%CHROM\t%POS[\t%GT:%DP:%AD]\n' \
      | gzip -1 > "$OUT/gt/${chr}.tsv.gz"
    echo "done $chr"
}
export -f run_chr
export REF OUT MIN_MAPQ MIN_QUAL
xargs -a "$OUT/chroms.txt" -P "$JOBS" -I{} bash -c 'run_chr "$@"' _ {}
echo "Next: python3 diagnostic_trios.py"
```
