## Supplementary for "Recurrent first-generation hybridization explains cytonuclear discordance in *Spondias*(Anacardiaceae)": diagnostic_trios.py

```
#!/usr/bin/env python3
"""Diagnostic-site analysis for ALL focal x parent-pair combinations (revised Fig. 4).

For every pair of candidate parents (A, B) and every other accession H (focal):
  diagnostic site = A and B both called homozygous for different alleles (0/0 vs 1/1);
  H at that site is classified as A-like (homozygous for A's allele), heterozygous, or B-like.
Reported per trio: number of diagnostic sites, proportions, hybrid index
  HI = P(B-like) + 0.5 P(het)  (fraction of alleles from B), and interclass heterozygosity
  = P(het); expected values: F1 (0.5, 1.0), F2 (0.5, 0.5), backcross (0.25/0.75, 0.5),
  non-hybrid relative of A or B ~ (0 or 1, low).
Standard errors: delete-one block jackknife (blocks of --block bp along the chromosomes).

Genotype filters per sample (same as snp_density_v2.sh): depth in [--min-dp, max(--maxdp-factor x mean,
--maxdp-floor)], heterozygotes need minor-allele fraction >= --min-ab; otherwise set missing.

Usage:
  python3 diagnostic_trios.py --gt-dir resultados_fig4/gt --samples resultados_fig4/samples.txt \
      --depth resultados_v2/mean_depth.tsv --out resultados_fig4
"""
import argparse, glob, gzip, itertools, os, sys, warnings
warnings.filterwarnings("ignore", category=RuntimeWarning)
import numpy as np

p = argparse.ArgumentParser()
p.add_argument("--gt-dir", required=True)
p.add_argument("--samples", required=True)
p.add_argument("--depth", required=True, help="sample<TAB>mean depth (from snp_density_v2.sh)")
p.add_argument("--out", required=True)
p.add_argument("--min-dp", type=int, default=5)
p.add_argument("--maxdp-factor", type=float, default=2.5)
p.add_argument("--maxdp-floor", type=int, default=10)
p.add_argument("--min-ab", type=float, default=0.2)
p.add_argument("--block", type=int, default=5_000_000)
p.add_argument("--chunk", type=int, default=500_000)
a = p.parse_args()

samples = [l.strip() for l in open(a.samples) if l.strip()]
ns = len(samples)
md = dict(l.split()[:2] for l in open(a.depth) if l.strip())
maxdp = np.array([max(int(float(md[s]) * a.maxdp_factor + 0.5), a.maxdp_floor) for s in samples])
pairs = list(itertools.combinations(range(ns), 2))
npairs = len(pairs)
# counts[block][pair, focal, k]  k: 0 = A-like, 1 = het, 2 = B-like
blocks = {}
def bucket(key):
    if key not in blocks:
        blocks[key] = np.zeros((npairs, ns, 3), dtype=np.int64)
    return blocks[key]


def parse_gt(field):
    """GT:DP:AD -> 0/1/2 or -1 after filters."""
    gt, dp, ad = field.split(":")
    if "." in gt:
        return -1, 0
    x, y = gt.replace("|", "/").split("/")
    dpi = int(dp) if dp != "." else 0
    if x == y:
        return (0 if x == "0" else 2), dpi
    try:
        r, al = (int(v) for v in ad.split(",")[:2])
    except ValueError:
        return 1, dpi
    if r + al == 0 or min(r, al) / (r + al) < a.min_ab:
        return -1, dpi
    return 1, dpi


def process(G, D, bid):
    ok = (D >= a.min_dp) & (D <= maxdp[None, :])
    G = np.where(ok, G, -1)
    keys = np.unique(bid)
    for k in keys:
        sel = bid == k
        Gk = G[sel]
        acc = bucket(k)
        for pi, (i, j) in enumerate(pairs):
            gi, gj = Gk[:, i], Gk[:, j]
            m = ((gi == 0) & (gj == 2)) | ((gi == 2) & (gj == 0))
            if not m.any():
                continue
            sub = Gk[m]; si = sub[:, i]; sj = sub[:, j]
            for h in range(ns):
                if h == i or h == j:
                    continue
                gh = sub[:, h]
                acc[pi, h, 0] += int(np.sum(gh == si))
                acc[pi, h, 1] += int(np.sum(gh == 1))
                acc[pi, h, 2] += int(np.sum(gh == sj))


files = sorted(glob.glob(os.path.join(a.gt_dir, "*.tsv.gz")))
if not files:
    sys.exit(f"no *.tsv.gz in {a.gt_dir}")
nsites = 0
for f in files:
    G, D, B = [], [], []
    with gzip.open(f, "rt") as fh:
        for line in fh:
            t = line.rstrip("\n").split("\t")
            if len(t) != ns + 2:
                continue
            g = np.empty(ns, dtype=np.int8); d = np.empty(ns, dtype=np.int32)
            for s in range(ns):
                g[s], d[s] = parse_gt(t[2 + s])
            G.append(g); D.append(d); B.append(f"{t[0]}:{int(t[1]) // a.block}")
            if len(G) >= a.chunk:
                process(np.array(G), np.array(D), np.array(B)); nsites += len(G); G, D, B = [], [], []
    if G:
        process(np.array(G), np.array(D), np.array(B)); nsites += len(G)
    print(f"{os.path.basename(f)}: {nsites} SNPs processed", file=sys.stderr)

# ---------------------------------------------------------------- statistics + jackknife
keys = sorted(blocks)
C = np.stack([blocks[k] for k in keys])          # (nblocks, npairs, ns, 3)
tot = C.sum(0)


def stats(c):
    n = c.sum(-1)
    with np.errstate(invalid="ignore", divide="ignore"):
        het = c[..., 1] / n
        hi = (c[..., 2] + 0.5 * c[..., 1]) / n
    return n, het, hi

n_all, het_all, hi_all = stats(tot)
nb = len(keys)
jk_het = np.empty((nb,) + het_all.shape); jk_hi = np.empty_like(jk_het)
for b in range(nb):
    _, jk_het[b], jk_hi[b] = stats(tot - C[b])
se = lambda x: np.sqrt((nb - 1) / nb * np.nansum((x - np.nanmean(x, 0)) ** 2, 0))
se_het, se_hi = se(jk_het), se(jk_hi)

os.makedirs(a.out, exist_ok=True)
outp = os.path.join(a.out, "diagnostic_trios.tsv")
rows = []
for pi, (i, j) in enumerate(pairs):
    for h in range(ns):
        if h in (i, j) or n_all[pi, h] == 0:
            continue
        c = tot[pi, h]; n = n_all[pi, h]
        rows.append((samples[h], samples[i], samples[j], int(n), c[0] / n, c[1] / n, c[2] / n,
                     hi_all[pi, h], se_hi[pi, h], het_all[pi, h], se_het[pi, h]))
rows.sort(key=lambda r: (r[0], -r[9]))
with open(outp, "w") as fh:
    fh.write("focal\tparent_A\tparent_B\tn_diagnostic\tprop_A_like\tprop_het\tprop_B_like\t"
             "hybrid_index_B\tHI_se\tinterclass_het\thet_se\trank_by_het\n")
    rank = {}
    for r in rows:
        rank[r[0]] = rank.get(r[0], 0) + 1
        fh.write("\t".join([r[0], r[1], r[2], str(r[3])] + [f"{x:.4f}" for x in r[4:]] + [str(rank[r[0]])]) + "\n")
print(f"{nsites} SNPs, {nb} blocks of {a.block / 1e6:g} Mb -> {outp}", file=sys.stderr)
```
