## Supplementary for "Recurrent first-generation hybridization explains cytonuclear discordance in *Spondias*(Anacardiaceae)": kinship_paternity.py

```
#!/usr/bin/env python3
"""Maternity check and paternity exclusion for one offspring with a known mother.

Uses the joint genotype tables of call_joint_snps.sh (resultados_fig4/gt/*.tsv.gz).
Genotypes are kept only at depth in [--min-dp, max(2.5 x mean, 10)] and, for heterozygotes,
minor-allele fraction >= 0.2 (same filters as Figs 3-4). A stricter --min-dp (default 8) is used
here because single genotype errors matter for parent-offspring tests.

1. Pairwise IBS0 for every pair of accessions: fraction of sites, among those where both are called,
   at which they are homozygous for different alleles (0/0 vs 1/1). A parent-offspring pair must have
   IBS0 ~ 0 (only genotyping error); unrelated / different-species pairs have IBS0 > 0.
   Also KING-robust kinship (Manichaikul et al. 2010) as a descriptive value.
2. Paternal allele of the offspring: at sites where the mother is homozygous and the offspring is
   called, the allele the offspring did NOT receive from the mother is the father's.
   For each candidate father: exclusion rate = fraction of informative sites where the candidate is
   homozygous for the allele opposite to the paternal allele (a true father has ~error-rate exclusions).
   Also mean probability that the candidate transmits the paternal allele (1 for homozygous match,
   0.5 for heterozygous, 0 for opposite homozygote).

Usage:
  python3 kinship_paternity.py --gt-dir resultados_fig4/gt --samples resultados_fig4/samples.txt \
      --depth resultados_v2/mean_depth.tsv --mother tuberosa --offspring spondias_sp --out resultados_kinship
"""
import argparse, glob, gzip, itertools, os, sys
import numpy as np

p = argparse.ArgumentParser()
p.add_argument("--gt-dir", required=True); p.add_argument("--samples", required=True)
p.add_argument("--depth", required=True); p.add_argument("--out", required=True)
p.add_argument("--mother", default="tuberosa"); p.add_argument("--offspring", default="spondias_sp")
p.add_argument("--min-dp", type=int, default=8); p.add_argument("--maxdp-factor", type=float, default=2.5)
p.add_argument("--maxdp-floor", type=int, default=10); p.add_argument("--min-ab", type=float, default=0.2)
a = p.parse_args()

S = [l.strip() for l in open(a.samples) if l.strip()]; ns = len(S)
md = dict(l.split()[:2] for l in open(a.depth) if l.strip())
maxdp = np.array([max(int(float(md[s]) * a.maxdp_factor + 0.5), a.maxdp_floor, a.min_dp + 4) for s in S])
im, io = S.index(a.mother), S.index(a.offspring)

def parse(field):
    gt, dp, ad = field.split(":")
    if "." in gt: return -1, 0
    x, y = gt.replace("|", "/").split("/"); d = int(dp) if dp != "." else 0
    if x == y: return (0 if x == "0" else 2), d
    try:
        r, al = (int(v) for v in ad.split(",")[:2])
    except ValueError:
        return 1, d
    if r + al == 0 or min(r, al) / (r + al) < a.min_ab: return -1, d
    return 1, d

pairs = list(itertools.combinations(range(ns), 2))
n_both = np.zeros(len(pairs)); ibs0 = np.zeros(len(pairs)); hethet = np.zeros(len(pairs))
het_i = np.zeros(len(pairs)); het_j = np.zeros(len(pairs))
pat_n = np.zeros(ns); pat_excl = np.zeros(ns); pat_tp = np.zeros(ns)
mendel_sites = 0; mendel_err = 0

def process(G):
    global mendel_sites, mendel_err
    for k, (i, j) in enumerate(pairs):
        gi, gj = G[:, i], G[:, j]; ok = (gi >= 0) & (gj >= 0)
        gi, gj = gi[ok], gj[ok]
        n_both[k] += ok.sum(); ibs0[k] += np.sum(np.abs(gi - gj) == 2)
        hethet[k] += np.sum((gi == 1) & (gj == 1)); het_i[k] += np.sum(gi == 1); het_j[k] += np.sum(gj == 1)
    gm, go = G[:, im], G[:, io]
    inf = ((gm == 0) | (gm == 2)) & (go >= 0)
    gm, go, Gi = gm[inf], go[inf], G[inf]
    err = np.abs(gm - go) == 2                      # offspring homozygous opposite to homozygous mother
    mendel_sites += len(gm); mendel_err += int(err.sum())
    keep = ~err
    gm, go, Gi = gm[keep], go[keep], Gi[keep]
    pat = np.where(go == 1, 2 - gm, gm)            # father's allele coded 0 or 2 (homozygous code)
    for c in range(ns):
        if c in (im, io): continue
        gc = Gi[:, c]; okc = gc >= 0
        pc, gcc = pat[okc], gc[okc]
        pat_n[c] += okc.sum()
        pat_excl[c] += np.sum(np.abs(pc - gcc) == 2)
        pat_tp[c] += np.sum(1 - np.abs(pc - gcc) / 2)

files = sorted(glob.glob(os.path.join(a.gt_dir, "*.tsv.gz")))
for f in files:
    buf = []
    with gzip.open(f, "rt") as fh:
        for line in fh:
            t = line.rstrip("\n").split("\t")
            if len(t) != ns + 2: continue
            g = np.empty(ns, np.int8); d = np.empty(ns, np.int32)
            for s in range(ns): g[s], d[s] = parse(t[2 + s])
            g[(d < a.min_dp) | (d > maxdp)] = -1
            buf.append(g)
            if len(buf) >= 500_000: process(np.array(buf)); buf = []
    if buf: process(np.array(buf))
    print(f"{os.path.basename(f)} done", file=sys.stderr)

os.makedirs(a.out, exist_ok=True)
with open(os.path.join(a.out, "pairwise_IBS0_KING.tsv"), "w") as fh:
    fh.write("ind1\tind2\tsites_both_called\tIBS0\tKING_robust\n")
    for k, (i, j) in enumerate(pairs):
        king = (hethet[k] - 2 * ibs0[k]) / (het_i[k] + het_j[k]) if het_i[k] + het_j[k] else float("nan")
        fh.write(f"{S[i]}\t{S[j]}\t{int(n_both[k])}\t{ibs0[k] / max(n_both[k], 1):.5f}\t{king:.4f}\n")
with open(os.path.join(a.out, f"paternity_{a.offspring}.tsv"), "w") as fh:
    fh.write(f"# mother={a.mother} offspring={a.offspring} informative sites={mendel_sites} "
             f"Mendelian errors (opposite homozygotes)={mendel_err} ({100 * mendel_err / max(mendel_sites, 1):.3f}%)\n")
    fh.write("candidate_father\tsites\texclusion_rate\tmean_transmission_prob\n")
    for c in sorted(range(ns), key=lambda c: pat_excl[c] / max(pat_n[c], 1)):
        if c in (im, io) or pat_n[c] == 0: continue
        fh.write(f"{S[c]}\t{int(pat_n[c])}\t{pat_excl[c] / pat_n[c]:.5f}\t{pat_tp[c] / pat_n[c]:.4f}\n")
print(open(os.path.join(a.out, f"paternity_{a.offspring}.tsv")).read())
```
