## Supplementary for "Recurrent first-generation hybridization explains cytonuclear discordance in *Spondias*(Anacardiaceae)": plot_triangle.py

```
#!/usr/bin/env python3
"""Triangle plots (hybrid index x interclass heterozygosity) from diagnostic_trios.tsv.
One panel per focal accession: every tested parent pair in grey, the best pair (highest
interclass heterozygosity) in blue, the pair proposed in the manuscript as an open red circle.
Usage: python3 plot_triangle.py resultados_fig4/diagnostic_trios.tsv resultados_fig4/Figure4_triangle
"""
import csv, sys
import matplotlib; matplotlib.use("Agg")
import matplotlib.pyplot as plt

tsv, out = sys.argv[1], sys.argv[2]
rows = list(csv.DictReader(open(tsv), delimiter="\t"))
# EDIT names if your BAMs use other sample names
PROPOSED = {"venulosa": ("tuberosa", "mombin"), "bahiensis": ("tuberosa", "venulosa"),
            "spondias_sp": ("tuberosa", "bahiensis"), "cera": ("tuberosa", "purpurea")}
FOCAL = ["cera", "venulosa", "bahiensis", "spondias_sp", "umbuguela", "purpurea", "mombin", "tuberosa"]
TITLE = {"cera": "'Siriumbu'", "venulosa": "S. venulosa", "bahiensis": "S. bahiensis", "spondias_sp": "'Umbucajazinho'",
         "umbuguela": "'Umbuguela' (control)", "purpurea": "S. purpurea (control)", "mombin": "S. mombin (control)",
         "tuberosa": "S. tuberosa (control)"}
MIN_SITES = 1000
FOCAL = [f for f in FOCAL if any(r["focal"] == f for r in rows)]
fig, axes = plt.subplots(2, 4, figsize=(9.6, 5.2), sharex=True, sharey=True)
for ax, f in zip(axes.flat, FOCAL):
    sub = [r for r in rows if r["focal"] == f and int(r["n_diagnostic"]) >= MIN_SITES]
    ax.plot([0, 0.5, 1, 0], [0, 1, 0, 0], color="#bdbdb8", lw=0.8, zorder=0)
    for x, y, lab in [(0.5, 1, "F1"), (0.5, 0.5, "F2"), (0.25, 0.5, "BC"), (0.75, 0.5, "BC")]:
        ax.plot(x, y, "+", color="#9a9a96", ms=6, zorder=1); ax.text(x, y + 0.04, lab, ha="center", fontsize=6.5, color="#7a7a76")
    for r in sub:
        ax.plot(float(r["hybrid_index_B"]), float(r["interclass_het"]), "o", ms=3, color="#c9c9c4", zorder=2)
    if sub:
        b = max(sub, key=lambda r: float(r["interclass_het"]))
        ax.errorbar(float(b["hybrid_index_B"]), float(b["interclass_het"]), xerr=2 * float(b["HI_se"]),
                    yerr=2 * float(b["het_se"]), fmt="o", ms=6, color="#1c5cab", mec="white", zorder=4)
        ax.text(0.02, 0.96, f"best: {b['parent_A']} x {b['parent_B']}", transform=ax.transAxes, fontsize=6.5,
                va="top", color="#1c5cab")
    if f in PROPOSED:
        pr = next((r for r in sub if {r["parent_A"], r["parent_B"]} == set(PROPOSED[f])), None)
        if pr:
            ax.plot(float(pr["hybrid_index_B"]), float(pr["interclass_het"]), "o", ms=8, mfc="none",
                    mec="#e34948", mew=1.4, zorder=5)
    ax.set_title(TITLE.get(f, f), fontsize=8.5, loc="left")
    ax.set_xlim(-0.03, 1.03); ax.set_ylim(-0.03, 1.08)
    for s in ("top", "right"): ax.spines[s].set_visible(False)
for ax in axes[-1]: ax.set_xlabel("Hybrid index (fraction of parent B alleles)", fontsize=7.5)
for ax in axes[:, 0]: ax.set_ylabel("Interclass heterozygosity", fontsize=7.5)
for ax in axes.flat[len(FOCAL):]: ax.axis("off")
fig.tight_layout()
for e in ("png", "pdf"): fig.savefig(f"{out}.{e}", dpi=300)
print("saved", out)
```
