## Supplementary for "Recurrent first-generation hybridization explains cytonuclear discordance in *Spondias*(Anacardiaceae)": site_spectrum.py

```
#!/usr/bin/env python3
"""F1 or older (stabilised) hybrid lineage?  Per-site genotype spectrum at X-specific sites.

Same X-site definition as ancestry_tracts.py (allele B absent from S. tuberosa, present in S. venulosa,
absent from the M-lineage accessions). For each focal accession, only sites with depth in
[--min-dp, --max-dp] are used, and each site is classified from its reads:
    no B read            -> tub/tub (or X donor lacks B)
    B and A reads        -> het  (tub/X)
    only B reads         -> hom B (X/X)   <- impossible in an F1 tub x X; expected in an old hybrid lineage
Expectations
    F1 tub x X         : hom-B ~ error rate (compare with S. tuberosa itself, which is ~0 by construction,
                         and with the hom-B rate a het site would show by chance: 0.5^depth)
    old hybrid lineage : hom-B clearly above that (segments became homozygous over generations)
    B-fraction histogram among sites with B: F1 -> centred at ~0.5 (one copy; lower with reference bias)
Usage
  python3 site_spectrum.py --gt-dir resultados_fig4/gt --samples resultados_fig4/samples.txt \
      --focal bahiensis spondias_sp venulosa --out resultados_tracts
"""
import argparse, glob, gzip, os, sys
import numpy as np

p = argparse.ArgumentParser()
p.add_argument("--gt-dir", required=True); p.add_argument("--samples", required=True)
p.add_argument("--out", required=True)
p.add_argument("--tub", default="tuberosa"); p.add_argument("--ven", default="venulosa")
p.add_argument("--focal", nargs="+", default=["bahiensis", "spondias_sp", "venulosa"])
p.add_argument("--exclude-carriers", nargs="*", default=["mombin", "purpurea"])
p.add_argument("--min-dp-ref", type=int, default=4)
p.add_argument("--min-dp", type=int, default=8); p.add_argument("--max-dp", type=int, default=40)
a = p.parse_args()

S = [l.strip() for l in open(a.samples) if l.strip()]; ns = len(S)
it, iv = S.index(a.tub), S.index(a.ven)
ifoc = [S.index(x) for x in a.focal]; iex = [S.index(x) for x in a.exclude_carriers]

def ad(field):
    try:
        r, al = (int(v) for v in field.split(":")[2].split(",")[:2]); return r, al
    except (ValueError, IndexError):
        return 0, 0

cnt = {x: np.zeros(3, int) for x in a.focal}            # tub/tub, het, homB
exp_homB = {x: 0.0 for x in a.focal}                     # expected homB if every B-site were het
hist = {x: np.zeros(20, int) for x in a.focal}
for f in sorted(glob.glob(os.path.join(a.gt_dir, "*.tsv.gz"))):
    with gzip.open(f, "rt") as fh:
        for line in fh:
            t = line.rstrip("\n").split("\t")
            if len(t) != ns + 2: continue
            F = t[2:]
            rt, at = ad(F[it]); dt = rt + at
            if dt < a.min_dp_ref or dt > 60 or (rt > 0 and at > 0): continue
            Bi = 1 if rt > 0 else 0                       # index of B in (ref, alt)
            rv = ad(F[iv])
            if sum(rv) < a.min_dp_ref or rv[Bi] < 2: continue
            if any(sum(ad(F[e])) < a.min_dp_ref or ad(F[e])[Bi] > 0 for e in iex): continue
            for x, i in zip(a.focal, ifoc):
                c = ad(F[i]); d = sum(c)
                if d < a.min_dp or d > a.max_dp: continue
                b = c[Bi]
                k = 0 if b == 0 else (2 if b == d else 1)
                cnt[x][k] += 1
                if b > 0:
                    hist[x][min(int(b / d * 20), 19)] += 1
                    exp_homB[x] += 0.5 ** d / (1 - 0.5 ** d)     # P(all reads B | het, at least one B)
    print(f"{os.path.basename(f)} done", file=sys.stderr)

os.makedirs(a.out, exist_ok=True)
lines = [f"depth {a.min_dp}-{a.max_dp} per focal; X-specific sites as in ancestry_tracts.py",
         "accession\tsites\ttub/tub\thet\thomB\thomB/(het+homB)\texpected_if_all_het\tratio"]
for x in a.focal:
    n0, n1, n2 = cnt[x]; carried = n1 + n2
    e = exp_homB[x] / max(carried, 1)
    lines.append(f"{x}\t{n0+n1+n2}\t{n0}\t{n1}\t{n2}\t{n2/max(carried,1):.4f}\t{e:.4f}\t{(n2/max(carried,1))/max(e,1e-9):.1f}")
lines.append("\nB-read fraction histogram among sites carrying B (bins of 0.05):")
for x in a.focal:
    lines.append(f"{x:12s} " + " ".join(f"{v}" for v in hist[x]))
txt = "\n".join(lines); print(txt)
open(os.path.join(a.out, "site_spectrum.txt"), "w").write(txt + "\n")
```
