## Supplementary for "Recurrent first-generation hybridization explains cytonuclear discordance in *Spondias*(Anacardiaceae)": summarize_D.py

```
#!/usr/bin/env python3
"""Pick the hypothesis-driven trios out of ANGSD's jackKnife.R output and compare them with the
predictions of the competing models.

D is reported for the tree (((H1,H2),H3),Outgroup); in ANGSD, D = (ABBA - BABA)/(ABBA + BABA),
with ABBA = H2 and H3 share the derived allele, so D > 0 means excess allele sharing H2-H3 and
D < 0 means excess H1-H3. CHECK the sign with the positive controls (Siriumbu) before reading
the other lines: if the controls come out negative, the convention is reversed in your version.
|Z| >= 3 is taken as significant.

Usage: python3 summarize_D.py resultados_abbababa/abbababa_jk.txt [out.tsv]
"""
import sys

TESTS = [
    # (H1, H2, H3, label, model X prediction, alternative prediction)
    ("umbuguela", "cera", "tuberosa", "Positive control: Siriumbu shares alleles with S. tuberosa", "D>0", ""),
    ("tuberosa", "cera", "purpurea", "Positive control: Siriumbu shares alleles with S. purpurea", "D>0", ""),
    ("purpurea", "umbuguela", "tuberosa", "Negative control: Umbuguela not admixed with S. tuberosa", "D~0", ""),
    ("purpurea", "umbuguela", "mombin", "Negative control: Umbuguela not admixed with S. mombin", "D~0", ""),
    ("tuberosa", "bahiensis", "mombin", "S. bahiensis carries S. mombin ancestry?", "D~0",
     "D>0 if S. venulosa were a parent of S. bahiensis"),
    ("tuberosa", "spondias_sp", "mombin", "Umbucajazinho carries S. mombin ancestry?", "D~0",
     "D>0 if S. venulosa were a parent"),
    ("tuberosa", "bahiensis", "venulosa", "S. bahiensis shares alleles with S. venulosa (lineage X)", "D>0", "D>0"),
    ("tuberosa", "spondias_sp", "venulosa", "Umbucajazinho shares alleles with S. venulosa (lineage X)", "D>0", "D>0"),
    ("mombin", "venulosa", "tuberosa", "S. venulosa carries S. tuberosa-group ancestry", "D>0", "D>0"),
    ("mombin", "venulosa", "bahiensis", "S. venulosa carries ancestry shared with S. bahiensis", "D>0 (larger than line above)", ""),
    ("bahiensis", "spondias_sp", "venulosa", "S. bahiensis vs Umbucajazinho: same sharing with S. venulosa?", "D~0 (same lineage)", ""),
    ("bahiensis", "spondias_sp", "mombin", "S. bahiensis vs Umbucajazinho: same sharing with S. mombin?", "D~0", ""),
    ("bahiensis", "spondias_sp", "tuberosa", "Umbucajazinho closer to S. tuberosa than S. bahiensis is?", "D~0",
     "D>0 if Umbucajazinho were a backcross to S. tuberosa"),
    ("tuberosa", "bahiensis", "cera", "Siriumbu's S. tuberosa-group parent carries lineage X?", "?", ""),
    ("tuberosa", "venulosa", "cera", "Siriumbu shares alleles with S. venulosa beyond S. tuberosa?", "?", ""),
]

path = sys.argv[1]
out = sys.argv[2] if len(sys.argv) > 2 else None
lines = [l.rstrip("\n").split() for l in open(path) if l.strip()]
hdr = lines[0]
col = {h: i for i, h in enumerate(hdr)}
dkey = next(k for k in ("jackEst", "Dstat", "D") if k in col)
zkey = next(k for k in ("Z", "Zscore") if k in col)
sekey = next((k for k in ("SE", "jackSE") if k in col), None)
strip = lambda x: x.split("/")[-1].replace(".bam", "")
table = {}
for t in lines[1:]:
    h1, h2, h3 = strip(t[col["H1"]]), strip(t[col["H2"]]), strip(t[col["H3"]])
    table[(h1, h2, h3)] = (float(t[col[dkey]]), float(t[col[zkey]]), float(t[col[sekey]]) if sekey else float("nan"))

res = []
for h1, h2, h3, lab, pm, pa in TESTS:
    if (h1, h2, h3) in table:
        d, z, se = table[(h1, h2, h3)]
    elif (h2, h1, h3) in table:          # same trio with H1/H2 swapped: flip sign
        d, z, se = table[(h2, h1, h3)]; d, z = -d, -z
    else:
        res.append((h1, h2, h3, lab, "NA", "NA", "NA", "", pm, pa)); continue
    sig = "*" if abs(z) >= 3 else ""
    res.append((h1, h2, h3, lab, f"{d:+.4f}", f"{se:.4f}", f"{z:+.1f}", sig, pm, pa))

hdr_out = ["H1", "H2", "H3", "test", "D", "SE", "Z", "|Z|>=3", "model_X_prediction", "alternative"]
print("\t".join(hdr_out))
for r in res:
    print("\t".join(map(str, r)))
if out:
    with open(out, "w") as fh:
        fh.write("\t".join(hdr_out) + "\n")
        for r in res:
            fh.write("\t".join(map(str, r)) + "\n")
```
