## Supplementary for "Recurrent first-generation hybridization explains cytonuclear discordance in *Spondias*(Anacardiaceae)": trace_alleles.py

```
#!/usr/bin/env python3
"""Trace the alleles of the hybrids back to the candidate parents (new Fig. 4 design).

Works from the joint tables of call_joint_snps.sh (GT:DP:AD per sample), using read counts.
For every site where S. tuberosa (the known/candidate mother) has depth >= --min-dp and shows only one
allele (A), and a focal hybrid has depth in [--min-dp, --max-dp]:
  - hybrid has a read of the other allele (B) and reads of A  -> 'het with maternal allele'  (expected, F1)
  - hybrid has only B reads                                 -> 'maternal exclusion'          (impossible if
                                                                tuberosa is the mother; = error rate)
  - hybrid only A                                           -> uninformative
1. Maternal exclusion rate for each focal (bahiensis, spondias_sp): a true mother gives ~error rate;
   compare with the same rate for the other accessions (non-mothers) as a scale.
2. Paternal allele profile: at 'het with maternal allele' sites of each focal, the B allele is paternal.
   For every other accession: fraction of those sites where it carries B (>=1 read, depth >= --min-dp).
   The X donor is not sampled, so this shows which sampled lineage shares most alleles with it.
3. bahiensis vs spondias_sp concordance at paternal sites: among sites where both have depth in range
   and at least one carries B, how often only one of them carries it. Clone: only what read sampling
   explains (P(no B read | het, depth d) = 0.5^d); full/half sibs from an X father heterozygous at the
   site: ~50% of such sites.
Usage
  python3 trace_alleles.py --gt-dir resultados_fig4/gt --samples resultados_fig4/samples.txt --out resultados_trace
"""
import argparse, glob, gzip, os, sys
import numpy as np

p = argparse.ArgumentParser()
p.add_argument("--gt-dir", required=True); p.add_argument("--samples", required=True)
p.add_argument("--out", required=True)
p.add_argument("--mother", default="tuberosa")
p.add_argument("--focal", nargs=2, default=["bahiensis", "spondias_sp"])
p.add_argument("--min-dp", type=int, default=8); p.add_argument("--max-dp", type=int, default=40)
a = p.parse_args()

S = [l.strip() for l in open(a.samples) if l.strip()]; ns = len(S)
im = S.index(a.mother); i1, i2 = (S.index(x) for x in a.focal)
others = [i for i in range(ns) if i not in (im,)]

def ad(field):
    try:
        r, al = (int(v) for v in field.split(":")[2].split(",")[:2]); return r, al
    except (ValueError, IndexError):
        return 0, 0

# 1. exclusion: for every accession c != mother, sites where mother mono-allelic and c only shows B
excl_n = np.zeros(ns); excl_k = np.zeros(ns)
# 2. paternal profile per focal: [sites, carriers per accession, called per accession]
prof_n = {i1: 0, i2: 0}; prof_carry = {i1: np.zeros(ns), i2: np.zeros(ns)}; prof_called = {i1: np.zeros(ns), i2: np.zeros(ns)}
# 3. concordance
conc = np.zeros(3)          # both B, only focal1 B, only focal2 B
exp_miss = np.zeros(2)      # expected 'only other' counts from read sampling if both het
for f in sorted(glob.glob(os.path.join(a.gt_dir, "*.tsv.gz"))):
    with gzip.open(f, "rt") as fh:
        for line in fh:
            t = line.rstrip("\n").split("\t")
            if len(t) != ns + 2: continue
            C = [ad(x) for x in t[2:]]
            rm, am = C[im]; dm = rm + am
            if dm < a.min_dp or dm > 60 or (rm > 0 and am > 0) or dm == 0: continue
            Bi = 1 if rm > 0 else 0; Ai = 1 - Bi
            for c in others:
                d = sum(C[c])
                if a.min_dp <= d <= a.max_dp:
                    excl_n[c] += 1
                    if C[c][Ai] == 0: excl_k[c] += 1
            for fi in (i1, i2):
                cf = C[fi]; d = sum(cf)
                if not (a.min_dp <= d <= a.max_dp) or cf[Bi] < 2 or cf[Ai] < 2: continue
                prof_n[fi] += 1
                for c in range(ns):
                    if c in (im, fi): continue
                    if sum(C[c]) >= a.min_dp:
                        prof_called[fi][c] += 1
                        if C[c][Bi] > 0: prof_carry[fi][c] += 1
            c1, c2 = C[i1], C[i2]; d1, d2 = sum(c1), sum(c2)
            if a.min_dp <= d1 <= a.max_dp and a.min_dp <= d2 <= a.max_dp:
                b1, b2 = c1[Bi] >= 2, c2[Bi] >= 2
                z1, z2 = c1[Bi] == 0, c2[Bi] == 0
                if not ((b1 or z1) and (b2 or z2)) or (z1 and z2): continue
                conc[0 if (b1 and b2) else (1 if b1 else 2)] += 1
                exp_miss[0] += 0.5 ** d2 if b1 else 0      # P(no B read in focal2 | het)
                exp_miss[1] += 0.5 ** d1 if b2 else 0
    print(f"{os.path.basename(f)} done", file=sys.stderr)

os.makedirs(a.out, exist_ok=True)
L = [f"mother candidate: {a.mother}; depth {a.min_dp}-{a.max_dp}",
     "\n1. Maternal exclusion (accession shows no read of the only allele of the mother)",
     "accession\tsites\texclusion_rate"]
for c in sorted(others, key=lambda c: excl_k[c] / max(excl_n[c], 1)):
    if excl_n[c]: L.append(f"{S[c]}\t{int(excl_n[c])}\t{excl_k[c]/excl_n[c]:.5f}")
for fi in (i1, i2):
    L.append(f"\n2. Paternal-allele profile of {S[fi]} ({prof_n[fi]} het sites carrying the {a.mother} allele)")
    L.append("accession\tcalled\tshares_paternal_allele")
    for c in sorted(range(ns), key=lambda c: -prof_carry[fi][c] / max(prof_called[fi][c], 1)):
        if prof_called[fi][c]:
            L.append(f"{S[c]}\t{int(prof_called[fi][c])}\t{prof_carry[fi][c]/prof_called[fi][c]:.4f}")
tot = conc.sum()
L += [f"\n3. {a.focal[0]} vs {a.focal[1]} at non-maternal (B) alleles, sites with B in at least one: {int(tot)}",
      f"   both carry B: {int(conc[0])}  only {a.focal[0]}: {int(conc[1])}  only {a.focal[1]}: {int(conc[2])}",
      f"   discordant: {(conc[1]+conc[2])/max(tot,1):.4f}   expected from read sampling alone (clone): "
      f"{exp_miss.sum()/max(tot,1):.4f}",
      "   clone -> observed ~ expected;  sibs from a heterozygous X father -> far above (up to ~0.5 at X-polymorphic sites)"]
txt = "\n".join(L); print(txt)
open(os.path.join(a.out, "trace_alleles.txt"), "w").write(txt + "\n")
```
