## Supplementary for "Recurrent first-generation hybridization explains cytonuclear discordance in *Spondias*(Anacardiaceae)": its_pipeline.sh

```
#!/usr/bin/env bash
# rDNA (ITS1/ITS2) copy-type proportions and variant frequencies for every accession,
# directly from the genomic reads (rDNA is high copy: hundreds of reads per accession at 3-6x).
#
# Inputs : samples.tsv (same file used by map_reads.sh: sample <tab> reads.fastq.gz)
#          its_haplotypes.fasta (known haplotypes, aligned or not), its_types.tsv (haplotype -> type)
# Outputs: resultados_its/its_type_counts.tsv   reads of each haplotype type per accession
#          resultados_its/its_variant_freqs.tsv per-position allele counts on the S. tuberosa haplotype
# Requirements: bwa, samtools, bcftools, python3
set -euo pipefail
export LC_ALL=C

SAMPLES="samples.tsv"
HAPS="its_haplotypes.fasta"
TYPES="its_types.tsv"
TUB_REF_NAMES="2501_ITS1_Haplotipo1 2501_ITS2_Haplotipo1"   # S. tuberosa haplotypes used as coordinate reference
THREADS=16
OUT="resultados_its"
SCRIPT_DIR="$(cd "$(dirname "${BASH_SOURCE[0]}")" && pwd)"
mkdir -p "$OUT/reads" "$OUT/bam"

# ungapped references
awk '/^>/{print; next} {gsub("-",""); print}' "$HAPS" > "$OUT/its_all.fa"
awk -v keep="$TUB_REF_NAMES" 'BEGIN{n=split(keep,k," "); for(i=1;i<=n;i++) K[k[i]]=1}
     /^>/{p=(substr($1,2) in K)} p' "$OUT/its_all.fa" > "$OUT/its_tub.fa"
bwa index "$OUT/its_all.fa" 2> /dev/null; bwa index "$OUT/its_tub.fa" 2> /dev/null
samtools faidx "$OUT/its_tub.fa"

[ -s "$OUT/its_variant_freqs.tsv" ] || printf "accession\tregion\tpos\tref\tdepth\talleles(AD)\n" > "$OUT/its_variant_freqs.tsv"
while IFS=$'\t' read -r s r1 r2 <&3; do
    [ -z "$s" ] && continue
    echo "== $s"
    if [ ! -s "$r1" ]; then echo "   WARNING: $r1 not found, skipping"; continue; fi
    if grep -q "^$s"$'\t' "$OUT/its_variant_freqs.tsv"; then echo "   already done"; continue; fi
    # 1. reads hitting any known ITS haplotype (relaxed score so divergent types are kept)
    bwa mem -t "$THREADS" -T 25 "$OUT/its_all.fa" "$r1" 2> /dev/null \
      | samtools fastq -F 0x904 - 2> /dev/null > "$OUT/reads/$s.its.fastq"
    echo "   ITS reads: $(( $(wc -l < "$OUT/reads/$s.its.fastq") / 4 ))"
    # 2. same reads on the S. tuberosa haplotype -> allele counts per position (copy-variant frequencies)
    bwa mem -t "$THREADS" -T 25 "$OUT/its_tub.fa" "$OUT/reads/$s.its.fastq" 2> /dev/null \
      | samtools sort -o "$OUT/bam/$s.its_tub.bam" - && samtools index "$OUT/bam/$s.its_tub.bam"
    bcftools mpileup -f "$OUT/its_tub.fa" -d 1000000 -q 0 -Q 20 -a FORMAT/AD "$OUT/bam/$s.its_tub.bam" 2> /dev/null \
      | bcftools query -f '%CHROM\t%POS\t%REF\t%ALT\t[%AD]\n' \
      | awk -v s="$s" 'BEGIN{OFS="\t"} {n=split($5,a,","); d=0; for(i=1;i<=n;i++) d+=a[i];
             reg=($1 ~ /ITS1/) ? "ITS1" : "ITS2"; print s, reg, $2, $3, d, $3 (($4!="<*>")? ","$4 : "") ":" $5}' \
      >> "$OUT/its_variant_freqs.tsv"
done 3< "$SAMPLES"

# 3. type proportions
python3 "$SCRIPT_DIR/its_type_counts.py" --haplotypes "$HAPS" --types "$TYPES" \
        --reads-dir "$OUT/reads" --out "$OUT/its_type_counts.tsv"
```
