## Supplementary for "Recurrent first-generation hybridization explains cytonuclear discordance in *Spondias*(Anacardiaceae)": its_type_counts.py

```
#!/usr/bin/env python3
"""Count ITS1/ITS2 reads of each haplotype TYPE per accession (rDNA copy proportions).

Steps (run by its_pipeline.sh):
  1. reads of each accession are mapped with bwa mem to the known ITS haplotypes; mapped reads are
     extracted to <acc>.its.fastq (this script reads them);
  2. haplotypes are grouped into TYPES (identical or nearly identical sequences = one type) given in
     --types (TSV: haplotype_name <tab> type);
  3. type-specific k-mers (present in every haplotype of one type and in no other type) are built
     from the ungapped haplotypes, separately for ITS1 and ITS2;
  4. each read is assigned to the type with the most diagnostic k-mers (>= --min-kmers and at least
     --margin more than the second best); reads with ITS k-mers but no diagnostic ones are 'shared',
     reads matching nothing known are 'other' (e.g. an S. purpurea type not in the reference).

Output: TSV with counts and proportions per accession x region x type.
Usage:  python3 its_type_counts.py --haplotypes its_haplotypes.fasta --types its_types.tsv \
            --reads-dir its_reads --out its_type_counts.tsv
"""
import argparse, glob, os
from collections import defaultdict

p = argparse.ArgumentParser()
p.add_argument("--haplotypes", required=True); p.add_argument("--types", required=True)
p.add_argument("--reads-dir", required=True); p.add_argument("--out", required=True)
p.add_argument("-k", type=int, default=25); p.add_argument("--min-kmers", type=int, default=2)
p.add_argument("--margin", type=int, default=2)
a = p.parse_args()
K = a.k
comp = str.maketrans("ACGTN", "TGCAN")
rc = lambda s: s.translate(comp)[::-1]


def read_fasta(path):
    seqs, name = {}, None
    for l in open(path):
        l = l.strip()
        if l.startswith(">"):
            name = l[1:].split()[0]; seqs[name] = []
        elif name:
            seqs[name].append(l.upper().replace("-", ""))
    return {k: "".join(v) for k, v in seqs.items()}


hap = read_fasta(a.haplotypes)
types = {}
for l in open(a.types):
    if l.strip() and not l.startswith("#"):
        h, t = l.split()[:2]; types[h] = t
region = lambda h: "ITS1" if "ITS1" in h.upper() else ("ITS2" if "ITS2" in h.upper() else "ITS")

kmers_of = {h: {s[i:i + K] for s in (seq, rc(seq)) for i in range(len(s) - K + 1) if "N" not in s[i:i + K]
                and set(s[i:i + K]) <= set("ACGT")} for h, seq in hap.items() if h in types}
# per region: all k-mers, and k-mers diagnostic for one type (in every haplotype of it, absent elsewhere)
diag, allk = {}, {}
for reg in sorted({region(h) for h in kmers_of}):
    hs = [h for h in kmers_of if region(h) == reg]
    tset = sorted({types[h] for h in hs})
    allk[reg] = set().union(*(kmers_of[h] for h in hs))
    for t in tset:
        inside = set.intersection(*(kmers_of[h] for h in hs if types[h] == t))
        outside = set().union(*(kmers_of[h] for h in hs if types[h] != t)) if len(tset) > 1 else set()
        diag[(reg, t)] = inside - outside
    print(f"{reg}: " + ", ".join(f"{t}={len(diag[(reg, t)])} diagnostic {K}-mers" for t in tset))

rows = []
for fq in sorted(glob.glob(os.path.join(a.reads_dir, "*.its.fastq"))):
    acc = os.path.basename(fq).replace(".its.fastq", "")
    cnt = defaultdict(int)
    with open(fq) as fh:
        for i, line in enumerate(fh):
            if i % 4 != 1:
                continue
            s = line.strip().upper()
            km = {s[j:j + K] for j in range(len(s) - K + 1)}
            hit = False
            for reg in allk:
                if not km & allk[reg]:
                    continue
                hit = True
                score = sorted(((len(km & diag[(reg, t)]), t) for (r, t) in diag if r == reg), reverse=True)
                best, second = score[0], (score[1] if len(score) > 1 else (0, None))
                if best[0] >= a.min_kmers and best[0] - second[0] >= a.margin:
                    cnt[(reg, best[1])] += 1
                elif best[0] == 0:
                    cnt[(reg, "shared")] += 1
                else:
                    cnt[(reg, "ambiguous")] += 1
            if not hit:                       # mapped to ITS but no k-mer of any known haplotype
                cnt[("ITS", "unmatched_type")] += 1
    for reg in sorted(set(allk) | {"ITS"}):
        assigned = sum(v for (r, t), v in cnt.items() if r == reg and t not in ("shared", "ambiguous"))
        for (r, t), v in sorted(cnt.items()):
            if r != reg:
                continue
            prop = v / assigned if assigned and t not in ("shared", "ambiguous", "unmatched_type") else float("nan")
            rows.append((acc, reg, t, v, prop))

with open(a.out, "w") as fh:
    fh.write("accession\tregion\ttype\treads\tproportion_of_assigned\n")
    for r in rows:
        fh.write(f"{r[0]}\t{r[1]}\t{r[2]}\t{r[3]}\t{r[4]:.3f}\n")
print(open(a.out).read())
```
