## Supplementary for "Recurrent first-generation hybridization explains cytonuclear discordance in *Spondias*(Anacardiaceae)": plastid_typing.sh

```
#!/usr/bin/env bash
# Plastid haplotype of every accession without assembling: reads mapped to the S. tuberosa plastome
# (KU756562) and allele counts at the 381 SNPs where the S. bahiensis plastome (KU756561) differs.
#   tub-type   : ~100% tuberosa alleles   (as tuberosa and Umbucajazinho)
#   bah-type   : ~100% bahiensis alleles  (as S. bahiensis)
#   other      : mostly neither / mixed per site -> a third plastid lineage (e.g. mombin/purpurea)
# A second, independent check: fraction of sites where the accession carries a THIRD allele.
#
# Input : samples_organelle.tsv (sample <tab> R1 [<tab> R2]) -- raw reads, organelle reads NOT removed
#         genbank/KU756562.fasta, diagnostic_sites_KU756562.tsv (pos, tub_allele, bah_allele)
# Output: resultados_pt_typing/plastid_types.tsv
# Requirements: bwa, samtools, python3, seqtk (subsampling)
set -euo pipefail
export LC_ALL=C

SAMPLES="samples_organelle.tsv"
REF="genbank/KU756562.fasta"
SITES="diagnostic_sites_KU756562.tsv"
READS=4000000          # reads (or pairs) per accession; ~5-20% are plastid -> >>100x on the plastome
THREADS=16
OUT="resultados_pt_typing"
mkdir -p "$OUT"
[ -s "$REF.bwt" ] || bwa index "$REF" 2> /dev/null
samtools faidx "$REF"
chrom=$(head -1 "$REF" | cut -c2- | cut -d' ' -f1)
awk -v c="$chrom" 'NR>1{print c "\t" $1}' "$SITES" > "$OUT/sites.pos"

while IFS=$'\t' read -r s r1 r2 <&3; do
    [ -z "$s" ] && continue
    [ -s "$OUT/$s.counts" ] && { echo "$s already done"; continue; }
    echo "== $s"
    if [ -n "${r2:-}" ]; then
        bwa mem -t "$THREADS" "$REF" <(seqtk sample -s 7 "$r1" "$READS") <(seqtk sample -s 7 "$r2" "$READS") 2> /dev/null
    else
        bwa mem -t "$THREADS" "$REF" <(seqtk sample -s 7 "$r1" "$READS") 2> /dev/null
    fi | samtools view -b -F 0x904 -q 20 - | samtools sort -@ 4 -o "$OUT/$s.bam" - && samtools index "$OUT/$s.bam"
    # per-site base counts (A C G T)
    samtools mpileup -f "$REF" -l "$OUT/sites.pos" -Q 20 -q 20 -d 100000 "$OUT/$s.bam" 2> /dev/null \
      | python3 -c '
import sys, re
for l in sys.stdin:
    c, p, ref, d, bases = l.split("\t")[:5]
    b = re.sub(r"\^.", "", bases); b = re.sub(r"[$]", "", b)
    out = []; i = 0
    while i < len(b):                     # skip indel sequences +2AC / -1T
        ch = b[i]
        if ch in "+-":
            m = re.match(r"[+-](\d+)", b[i:]); i += len(m.group(0)) + int(m.group(1)); continue
        out.append(ref.upper() if ch in ".," else ch.upper()); i += 1
    print(p, *(out.count(x) for x in "ACGT"), sep="\t")
' > "$OUT/$s.counts"
done 3< "$SAMPLES"

python3 - "$SITES" "$OUT" <<'EOF' | tee "$OUT/plastid_types.tsv"
import sys, glob, os
sites = {}
for l in list(open(sys.argv[1]))[1:]:
    p, t, b = l.split(); sites[p] = (t, b)
print("accession\tsites_cov>=5\tmedian_depth\ttub_allele\tbah_allele\tthird_allele\tcall")
for f in sorted(glob.glob(os.path.join(sys.argv[2], "*.counts"))):
    acc = os.path.basename(f)[:-7]; T = B = O = n = 0; deps = []
    for l in open(f):
        p, *c = l.split(); c = dict(zip("ACGT", map(int, c))); d = sum(c.values())
        if p not in sites or d < 5: continue
        t, b = sites[p]; n += 1; deps.append(d)
        T += c[t] / d; B += c[b] / d; O += (d - c[t] - c[b]) / d
    if not n: print(f"{acc}\t0\t0\tnan\tnan\tnan\tno coverage"); continue
    T, B, O = T / n, B / n, O / n
    call = "tub-type" if T > 0.95 else "bah-type" if B > 0.95 else "other/mixed"
    deps.sort()
    print(f"{acc}\t{n}\t{deps[len(deps)//2]}\t{T:.3f}\t{B:.3f}\t{O:.3f}\t{call}")
EOF
echo "'other/mixed' with tub+bah ~ shared ancestral alleles: inspect $OUT/<acc>.counts; a third lineage"
echo "shows a mix of tub and bah alleles across sites (each site ~0 or ~1) plus some third alleles."
```
