## Supplementary for "Recurrent first-generation hybridization explains cytonuclear discordance in *Spondias*(Anacardiaceae)": plastome_compare.sh

```
#!/usr/bin/env bash
# Re-assemble the plastomes of S. bahiensis and Umbucajazinho (and S. tuberosa as control) from
# RAW reads (organelle reads NOT removed) with one pipeline, and count differences against each
# other and the GenBank records. If S. bahiensis and Umbucajazinho are the same genotype/lineage,
# their re-assembled plastomes must be identical.
#
# Input : samples_organelle.tsv  (sample <tab> R1.fastq.gz [<tab> R2.fastq.gz])
#         paired-end: give R1 and R2; single-end: leave the 3rd column out (GetOrganelle -u).
#         Raw reads (adapter-trimmed is fine), WITHOUT the chloroplast/mitochondria filtering step.
#         A subsample of ~5-10 M pairs is plenty (plastid reads are usually 5-20% of total).
# Requirements: GetOrganelle (get_organelle_from_reads.py), mafft, python3, seqtk (only if SUBSAMPLE>0)
# GenBank plastomes in genbank/: KU756561.fasta (S. bahiensis), KU756562.fasta (S. tuberosa)
set -euo pipefail
export LC_ALL=C

SAMPLES="samples_organelle.tsv"
ACCS="tuberosa bahiensis spondias_sp venulosa"   # venulosa optional: tells who is bah's maternal line
SUBSAMPLE=0          # pairs to keep per accession (e.g. 8000000); 0 = use files as given
SEED_FA="genbank/KU756562.fasta"                 # S. tuberosa plastome as seed (faster, same for all)
THREADS=16
OUT="resultados_plastome"
mkdir -p "$OUT/reads"

for s in $ACCS; do
    line=$(awk -F'\t' -v s="$s" '$1 == s' "$SAMPLES")
    [ -z "$line" ] && { echo "skip $s (not in $SAMPLES)"; continue; }
    r1=$(cut -f2 <<< "$line"); r2=$(cut -f3 -s <<< "$line")   # empty 3rd column = single-end
    [ -s "$OUT/$s/complete.fasta" ] && continue
    if [ "$SUBSAMPLE" -gt 0 ]; then          # same seed for R1 and R2 keeps pairs in sync
        seqtk sample -s 11 "$r1" "$SUBSAMPLE" | gzip > "$OUT/reads/${s}_R1.fq.gz"
        r1="$OUT/reads/${s}_R1.fq.gz"
        if [ -n "$r2" ]; then
            seqtk sample -s 11 "$r2" "$SUBSAMPLE" | gzip > "$OUT/reads/${s}_R2.fq.gz"
            r2="$OUT/reads/${s}_R2.fq.gz"
        fi
    fi
    if [ -n "$r2" ]; then IN=(-1 "$r1" -2 "$r2"); echo "$s: paired-end"
    else                  IN=(-u "$r1");          echo "$s: single-end"; fi
    rm -rf "$OUT/$s"
    get_organelle_from_reads.py "${IN[@]}" -o "$OUT/$s" -F embplant_pt -s "$SEED_FA" \
        -R 15 -k 21,45,65,85,105 -t "$THREADS" --reduce-reads-for-coverage 200 > "$OUT/$s.log" 2>&1 || true
    # GetOrganelle writes two isomers (SSC flip-flop); keep path 1, orientation is checked below
    first=$(ls "$OUT/$s"/*complete*path_sequence.fasta 2> /dev/null | head -1 || true)
    if [ -z "$first" ]; then
        echo "WARNING: $s did not circularise (see $OUT/$s.log and $OUT/$s/*.fastg in Bandage)"; continue
    fi
    awk -v s="$s" 'NR==1{print ">" s; next} /^>/{exit} {print}' "$first" > "$OUT/$s/complete.fasta"
    echo "$s: $(grep -v '>' "$OUT/$s/complete.fasta" | tr -d '\n' | wc -c) bp, \
base coverage $(grep -m1 -o 'Average .*coverage.*' "$OUT/$s/get_org.log.txt" 2> /dev/null | tail -1)"
done

cat "$OUT"/*/complete.fasta genbank/KU756561.fasta genbank/KU756562.fasta > "$OUT/all_plastomes.fasta"
mafft --auto --thread "$THREADS" "$OUT/all_plastomes.fasta" > "$OUT/all_plastomes.aln.fasta" 2> /dev/null

python3 - "$OUT/all_plastomes.aln.fasta" <<'EOF' | tee "$OUT/plastome_pairwise.txt"
import sys, itertools
seqs, n = {}, None
for l in open(sys.argv[1]):
    l = l.strip()
    if l.startswith(">"): n = l[1:].split()[0]; seqs[n] = []
    else: seqs[n].append(l.upper())
seqs = {k: "".join(v) for k, v in seqs.items()}
print("pairwise differences in the alignment (SNPs / indel columns):")
for a, b in itertools.combinations(seqs, 2):
    snp = sum(1 for x, y in zip(seqs[a], seqs[b]) if x != y and x in "ACGT" and y in "ACGT")
    gap = sum(1 for x, y in zip(seqs[a], seqs[b]) if (x == "-") != (y == "-"))
    print(f"  {a:14s} {b:14s} {snp:6d} SNPs {gap:6d} indel columns")
print("Note: thousands of differences between two records usually mean the SSC is in opposite\n"
      "orientation (isomers); re-run with the other GetOrganelle path for that sample.")
EOF
```
