## Supplementary for "Recurrent first-generation hybridization explains cytonuclear discordance in *Spondias*(Anacardiaceae)": simulate.py

```
#!/usr/bin/env python3
"""Simulated genotype tables (same format as call_joint_snps.sh) to validate the X-site tests.
16 chromosomes x 20 Mb, 3000 candidate X sites each, read depth ~ Poisson(6), sequencing error 0.5%.
At each site the X population carries the X allele B with probability 0.6 (as observed: the X parent
carries ~60% of the S. venulosa-defined X alleles); S. venulosa is given B at every site.
Scenarios (focal1, focal2):
  F1_clone   : one F1 tub x X and an identical copy
  F1_unrel   : two F1 tub x X with different X parents
  BC1        : tub x (tub x X), X segments from one crossover per chromosome per meiosis
  old_hybrid : stabilised lineage, 30% X ancestry in short blocks, genotypes in HWE
Writes sim/<scenario>/gt/*.tsv.gz and samples.txt.
"""
import gzip, os, sys
import numpy as np

rng = np.random.default_rng(42)
NCHR, L, NS, DEP, ERR, PX = 16, 20_000_000, 3000, 6, 0.005, 0.6
S = ["tuberosa", "venulosa", "focal1", "focal2", "mombin", "purpurea"]
base = os.path.dirname(os.path.abspath(__file__))

def field(nb):
    d = rng.poisson(DEP); p = nb / 2 * (1 - ERR) + (1 - nb / 2) * ERR
    b = rng.binomial(d, p); r = d - b
    gt = "0/0" if b == 0 else ("1/1" if r == 0 else "0/1")
    return f"{gt}:{d}:{r},{b}"

def gamete_F1(pos):            # X-indicator of a gamete from an F1 tub x X (one crossover)
    c = rng.uniform(0, L); first = rng.random() < 0.5
    return (pos < c) == first

for scen in ("F1_clone", "F1_unrel", "BC1", "old_hybrid"):
    out = os.path.join(base, scen, "gt"); os.makedirs(out, exist_ok=True)
    open(os.path.join(base, scen, "samples.txt"), "w").write("\n".join(S) + "\n")
    for ch in range(1, NCHR + 1):
        pos = np.sort(rng.choice(L, NS, replace=False))
        xb1 = rng.random(NS) < PX; xb2 = rng.random(NS) < PX           # X alleles of two X parents
        if scen == "BC1":
            g1, g2 = gamete_F1(pos), gamete_F1(pos)
        if scen == "old_hybrid":
            blk = (pos // 200_000)                                    # 200-kb ancestry blocks
            nb_ = blk.max() + 1
            a1 = (rng.random((2, nb_)) < 0.3)[:, blk]; a2 = (rng.random((2, nb_)) < 0.3)[:, blk]
        rows = []
        for i, p in enumerate(pos):
            if scen == "F1_clone":
                n1 = n2 = int(xb1[i])
            elif scen == "F1_unrel":
                n1, n2 = int(xb1[i]), int(xb2[i])
            elif scen == "BC1":
                n1, n2 = int(g1[i] and xb1[i]), int(g2[i] and xb1[i])
            else:
                n1 = int(a1[0, i] and xb1[i]) + int(a1[1, i] and xb1[i])
                n2 = int(a2[0, i] and xb1[i]) + int(a2[1, i] and xb1[i])
            row = [field(0), field(1), field(n1), field(n2), field(0), field(0)]
            rows.append(f"chr{ch}\t{p}\t" + "\t".join(row))
        with gzip.open(os.path.join(out, f"chr{ch}.tsv.gz"), "wt") as fh:
            fh.write("\n".join(rows) + "\n")
    print("done", scen, file=sys.stderr)
```
