## Supplementary for "Recurrent first-generation hybridization explains cytonuclear discordance in *Spondias*(Anacardiaceae)": build_tables.py

```
#!/usr/bin/env python3
"""Supplementary Tables S1-S12 -> tables/Supplementary_Tables.xlsx (one sheet per table + Contents)."""
import os, re, csv
from openpyxl import Workbook
from openpyxl.styles import Font, Alignment, PatternFill, Border, Side
from openpyxl.utils import get_column_letter

B = os.path.dirname(os.path.abspath(__file__)); D = os.path.join(B, "data")
NAME = {"tuberosa": "S. tuberosa", "spondias_sp": "'Umbucajazinho'", "bahiensis": "S. bahiensis",
        "venulosa": "S. venulosa × S. mombin (acc. 'venulosa')", "mombin": "S. mombin", "cera": "'Siriumbu'", "purpurea": "S. purpurea",
        "umbuguela": "S. purpurea 'Umbuguela'", "dulcis": "S. dulcis", "mirin": "S. dulcis 'Mirin'"}
ORDER = ["tuberosa", "spondias_sp", "bahiensis", "venulosa", "mombin", "cera", "purpurea", "umbuguela", "dulcis", "mirin"]
nm = lambda x: NAME.get(x, x)
F = "Arial"; HDR = PatternFill("solid", fgColor="E9E9E6"); thin = Side(style="thin", color="BFBFBF")

def rd(p): return list(csv.reader(open(os.path.join(D, p)), delimiter="\t"))
def num(v):
    try:
        f = float(v); return int(f) if re.fullmatch(r"-?\d+", v.strip()) else f
    except (ValueError, AttributeError):
        return v

wb = Workbook(); contents = wb.active; contents.title = "Contents"
TABLES = []
def sheet(code, title, header, rows, notes=(), fmt=None, widths=None):
    ws = wb.create_sheet(code)
    ws["A1"] = f"Table {code}. {title}"; ws["A1"].font = Font(name=F, bold=True, size=11)
    r0 = 3
    for j, h in enumerate(header, 1):
        c = ws.cell(row=r0, column=j, value=h); c.font = Font(name=F, bold=True, size=9); c.fill = HDR
        c.alignment = Alignment(wrap_text=True, vertical="top"); c.border = Border(bottom=thin)
    for i, row in enumerate(rows, r0 + 1):
        for j, v in enumerate(row, 1):
            c = ws.cell(row=i, column=j, value=num(v) if isinstance(v, str) else v); c.font = Font(name=F, size=9)
            if fmt and j in fmt and isinstance(c.value, (int, float)): c.number_format = fmt[j]
    rn = r0 + len(rows) + 2
    for k, n in enumerate(notes):
        c = ws.cell(row=rn + k, column=1, value=n); c.font = Font(name=F, size=8, italic=True, color="555555")
    for j in range(1, len(header) + 1):
        w = (widths or {}).get(j) or min(max(len(str(header[j - 1])), *(len(str(r[j - 1])) for r in rows if len(r) >= j)) + 2, 42)
        ws.column_dimensions[get_column_letter(j)].width = w
    ws.row_dimensions[r0].height = 30; ws.freeze_panes = ws.cell(row=r0 + 1, column=1)
    TABLES.append((code, title))
    return ws

# S1 accessions and sequencing
m = {r[0]: r for r in rd("mapping_summary.tsv")[1:]}
READTYPE = {"bahiensis": "single-end", "spondias_sp": "single-end"}
rows = []
for s in ORDER:
    r = m[s]
    rows.append([s, nm(s), READTYPE.get(s, "paired-end (used as single reads)"), "[to fill]", int(r[2]), float(r[3]), float(r[4]),
                 float(r[5]), float(r[6])])
sheet("S1", "Accessions, sequencing data and mapping to the S. tuberosa reference genome (BWA-MEM).",
      ["Sample ID", "Accession", "Reads (library)", "Voucher / locality", "Reads used", "Mapped (%)", "MAPQ ≥ 20 (%)",
       "Duplicates (%)", "Mean depth (MAPQ ≥ 20)"], rows,
      ["Reads from chloroplast and mitochondria removed before nuclear analyses. S. mombin: paired-end library only "
       "(mate-pair reads, from a different individual, were discarded).",
       "Sample IDs are the names used in all scripts and source-data files. Voucher and locality: to be completed by the authors.",
       "Sample ID 'venulosa': collected and identified as S. venulosa; re-identified here as S. venulosa ♀ × S. mombin ♂ (plastid and majority ETS type identical to GenBank S. venulosa; 40% S. mombin ETS copies; Table S13).",
       "Duplicates were removed with samtools markdup (-r -s)."],
      fmt={6: "0.0", 7: "0.0", 8: "0.0", 9: "0.00", 5: "#,##0"})

# S2 distance-based tests
ds = {r[0]: r for r in rd("skmer_delta_scores.tsv")[1:]}; dv = {r[0]: r for r in rd("vcf2dis_delta_scores.tsv")[1:]}
rows = [[t, float(ds[t][1]), float(ds[t][2]), float(dv[t][1]), float(dv[t][2])] for t in ds]
rows.append(["", "", "", "", ""])
tr = rd("triplet_summary.tsv")
fixq = lambda v: v if v.startswith("S.") or v in ("-", "") or re.match(r"^-?[\d.]+$", v) else ("'" + v + "'" if " x " not in v and not v.startswith("(") else v)
tr = [["Focal", "Proposed pair", "Rank (Skmer)", "Rank (SNP)", "Best pair (Skmer)", "e (Skmer)", "Best pair (SNP)", "e (SNP)"]] + \
     [[fixq(x).replace("(controle)", "(control)").replace("Umbucajazinho", "'Umbucajazinho'").replace("Siriumbu", "'Siriumbu'").replace("''", "'") for x in r] for r in tr[1:]]
rows = [[fixq(r[0])] + r[1:] for r in rows]
ws = sheet("S2", "Tree-likeness (Holland δ scores) and triplet tests of the proposed parent pairs on nuclear distances.",
           ["Taxon", "δ (Skmer)", "Q residual (Skmer)", "δ (SNP, VCF2Dis)", "Q residual (SNP)"], rows,
           ["δ: Holland et al. (2002); 0 = perfectly tree-like quartets. Triplet test: for each focal taxon, every pair of "
            "other taxa was ranked by how well the focal is explained as intermediate (excess e = d(A,F)+d(F,B)-d(A,B), "
            "lower = better). Full rankings: sheet S2b."], fmt={2: "0.0000", 3: "0.00000", 4: "0.0000", 5: "0.00000"})
r0 = ws.max_row - 1 - 0
start = 3 + len(rows) - len([1]) + 1
for i, t in enumerate(tr):
    for j, v in enumerate(t, 1):
        c = ws.cell(row=3 + len(rows) + 1 + i, column=j, value=num(v)); c.font = Font(name=F, size=9, bold=(i == 0))
        if i == 0: c.fill = HDR
sk = rd("skmer_triplet_scan.tsv"); sn = rd("vcf2dis_triplet_scan.tsv")
rows = [["Skmer"] + r for r in sk[1:]] + [["SNP (VCF2Dis)"] + r for r in sn[1:]]
sheet("S2b", "Triplet scan, all focal taxa and parent pairs (full ranking).", ["Distance"] + sk[0], rows,
      ["balance = d(A,F)/(d(A,F)+d(F,B)); 0.5 = equidistant (F1-like)."])

# S3 repeats
cp = rd("cluster_proportions.tsv")
sheet("S3", "RepeatExplorer2 comparative clustering: nuclear genome proportion (%) of each annotated cluster.",
      cp[0], cp[1:], ["Proportions after removing organelle clusters; reads per accession: ~111,000 (equal sampling).",
                       "Sheet S3b: composition by repeat category; S3c: two-parent mixture fits."])
cc = rd("composition_by_category.tsv"); sheet("S3b", "Repeat composition by category (% of nuclear reads).", cc[0], cc[1:])
ar = rd("all_repeats_mixture_scan.tsv"); sa = rd("satellites_mixture_scan.tsv")
sheet("S3c", "Two-parent mixture fits of repeat profiles (all 117 nuclear clusters and 21 satellite clusters).",
      ["Cluster set"] + ar[0], [["all repeats"] + r for r in ar[1:]] + [["satellites"] + r for r in sa[1:]],
      ["focal ≈ α·A + (1−α)·B fitted by least squares; gain = reduction of residual relative to the best single taxon."])

# S4 heterozygosity
an = {r[0]: r for r in rd("heterozygosity_angsd.tsv")[1:]}; sd = {r[0]: r for r in rd("snp_density.tsv")[1:]}
rows = [[s, nm(s), float(an[s][1]), float(an[s][3]), int(sd[s][2]), int(sd[s][3]), int(sd[s][4]), float(sd[s][6]),
         float(sd[s][7]), float(sd[s][8])] for s in ORDER]
sheet("S4", "Genome-wide heterozygosity and divergence from the S. tuberosa reference.",
      ["Sample ID", "Accession", "Mean depth", "Heterozygous sites per kb (ANGSD, genotype likelihoods)",
       "Callable bp (hard calls)", "Heterozygous SNPs (hard calls)", "Homozygous ALT SNPs", "Heterozygous per kb (hard calls)",
       "Hom-ALT per kb", "Divergence from reference (%)"], rows,
      ["ANGSD: realSFS single-sample SFS, -minMapQ 20 -minQ 20 -C 50 -baq 1, depth 3 to 2.5× mean per sample.",
       "Hard calls: bcftools, numerator and denominator restricted to the same depth window (5 to max(2.5× mean, 10)); "
       "heterozygotes with minor-allele fraction < 0.2 removed. Hard calls over-count heterozygotes at low depth; "
       "ANGSD values are used in the text."],
      fmt={3: "0.00", 4: "0.00", 5: "#,##0", 6: "#,##0", 7: "#,##0", 8: "0.00", 9: "0.00", 10: "0.000"})

# S5 diagnostic trios
dt = rd("diagnostic_trios.tsv")
rows = [[nm(r[0]), nm(r[1]), nm(r[2])] + r[3:] for r in dt[1:]]
sheet("S5", "Hybrid index and interclass heterozygosity for every focal accession and pair of sampled taxa (triangle plots, Fig. S3).",
      dt[0], rows, ["Diagnostic sites: homozygous and different in the two candidate parents (depth ≥ 5). SE: block jackknife (5-Mb blocks).",
                    "Interclass heterozygosity < 1 for S. bahiensis and 'Umbucajazinho' with S. tuberosa × S. venulosa reflects that "
                    "the S. venulosa accession is a S. venulosa × S. mombin hybrid, not the actual parent (see Fig. 4, Fig. S9)."])

# S6 D statistics
dts = rd("D_tests.tsv")
rows = [[nm(r[0]), nm(r[1]), nm(r[2])] + r[3:] for r in dts[1:]]
sheet("S6", "ABBA-BABA tests of the specific hypotheses (Fig. S4).", dts[0], rows,
      ["ANGSD -doAbbababa 1 (one random read per site), outgroup S. dulcis consensus, 5-Mb block jackknife. "
       "D > 0: H2 shares more derived alleles with H3 than H1 does. Full set of trios: sheet S6b."])
ab = [l.rstrip("\n").split("\t") for l in open(os.path.join(D, "abbababa_jk.txt"))]
rows = [[nm(r[0]), nm(r[1]), nm(r[2])] + r[3:9] for r in ab[1:] if len(r) >= 9]
sheet("S6b", "ABBA-BABA, all trios of ingroup accessions.", ab[0][:9], rows)

# S7 kinship
kk = rd("ibs0_king.tsv")
rows = [[nm(r[0]), nm(r[1])] + r[2:] for r in kk[1:]]
ws = sheet("S7", "Pairwise IBS0 and KING-robust kinship; paternity exclusion for 'Umbucajazinho' (mother S. tuberosa 2501).",
           ["Accession 1", "Accession 2", "Sites called in both", "IBS0", "KING-robust"], rows,
           ["Genotypes at depth 8 to max(2.5× mean, 10). KING-robust assumes a single population and is inflated for pairs of "
            "hybrids of the same parental species (both heterozygous at fixed differences); it is reported descriptively.",
            "Paternity: sheet S7b."], fmt={4: "0.00000", 5: "0.0000", 3: "#,##0"})
pt = [l.rstrip("\n").split("\t") for l in open(os.path.join(D, "paternity.tsv"))]
sheet("S7b", "Paternal exclusion rates for 'Umbucajazinho' given S. tuberosa 2501 as mother.",
      ["Candidate father", "Informative sites", "Exclusion rate", "Mean transmission probability"],
      [[nm(r[0])] + r[1:] for r in pt[2:]], [pt[0][0].lstrip("# ")], fmt={3: "0.0000", 4: "0.0000", 2: "#,##0"})

# S8 S. venulosa-specific sites: windows + spectrum
w = rd("windows.tsv")
sheet("S8", "X-allele read fraction in 2-Mb windows for S. bahiensis and 'Umbucajazinho' (Fig. 4A, B).",
      ["Chromosome", "Window start (bp)", "V sites", "V fraction S. bahiensis", "V fraction 'Umbucajazinho'",
       "State S. bahiensis", "State 'Umbucajazinho'"], w[1:],
      ["V (S. venulosa-specific) site: allele absent from S. tuberosa (depth ≥ 4, no read), present in the 'venulosa' accession (≥ 2 reads), absent from "
       "S. mombin and S. purpurea (depth ≥ 4, no read). State: 0 tub/tub (f < 0.15), 1 tub/X (0.15–0.75), 2 X/X (> 0.75), "
       "−1 fewer than 60 reads."])
ss = open(os.path.join(D, "site_spectrum.txt")).read().splitlines()
rows = []
for l in ss:
    t = l.split("\t")
    if len(t) == 8 and t[0] in NAME:
        rows.append([nm(t[0])] + t[1:])
hist = [l.split() for l in ss if "\t" not in l and re.match(r"^(bahiensis|spondias_sp|venulosa) +\d", l)]
ws = sheet("S8b", "Per-site genotype spectrum at S. venulosa-specific (V) sites (depth 8–40; Fig. 4C).",
           ["Accession", "Sites", "tub/tub (no V read)", "Heterozygous", "Homozygous V", "Hom V / carrying sites",
            "Expected if all heterozygous", "Observed / expected"], rows,
           ["Expected = mean over carrying sites of 0.5^d/(1−0.5^d), the chance that all reads of a heterozygote show the V allele.",
            "Histogram of X-read fraction among carrying sites (20 bins of 0.05) below."])
r = ws.max_row + 2
ws.cell(row=r, column=1, value="Bin").font = Font(name=F, bold=True, size=9)
for j in range(20): ws.cell(row=r, column=2 + j, value=f"{j*0.05:.2f}–{(j+1)*0.05:.2f}").font = Font(name=F, size=8)
for k, h in enumerate(hist):
    ws.cell(row=r + 1 + k, column=1, value=nm(h[0])).font = Font(name=F, size=9)
    for j, v in enumerate(h[1:]): ws.cell(row=r + 1 + k, column=2 + j, value=int(v)).font = Font(name=F, size=9)

# S9 allele tracing
tx = open(os.path.join(D, "trace_alleles.txt")).read()
sec1 = re.findall(r"^(\w+)\t(\d+)\t([\d.]+)$", tx.split("2. Paternal")[0], re.M)
rows = [["Maternal exclusion (vs S. tuberosa 2501)", nm(a), int(b), float(c)] for a, b, c in sec1]
for focal in ("bahiensis", "spondias_sp"):
    blk = tx.split(f"Paternal-allele profile of {focal}")[1].split("\n\n")[0]
    for a, b, c in re.findall(r"^(\w+)\t(\d+)\t([\d.]+)$", blk, re.M):
        rows.append([f"Paternal-allele sharing of {nm(focal)}", nm(a), int(b), float(c)])
d3 = re.search(r"both carry B: (\d+)\s+only bahiensis: (\d+)\s+only spondias_sp: (\d+)", tx)
dd = re.search(r"discordant: ([\d.]+)\s+expected .*?: ([\d.]+)", tx)
rows += [["Concordance S. bahiensis vs 'Umbucajazinho'", "both carry non-2501 allele", int(d3.group(1)), ""],
         ["", "only S. bahiensis", int(d3.group(2)), ""], ["", "only 'Umbucajazinho'", int(d3.group(3)), ""],
         ["", "discordance (observed)", "", float(dd.group(1))], ["", "discordance expected for a clone", "", float(dd.group(2))]]
sheet("S9", "Allele tracing from S. tuberosa 2501: maternal exclusion, paternal-allele profiles and clone test.",
      ["Test", "Accession / class", "Sites", "Rate / fraction"], rows,
      ["Sites where 2501 shows a single allele (depth 8–60). Exclusion: accession shows no read of that allele. "
       "Paternal allele: the non-2501 allele at sites where the hybrid has reads of both alleles. Clone expectation: "
       "P(no read of a carried allele) = 0.5^depth."], fmt={4: "0.0000", 3: "#,##0"})

# S10 rDNA
ic = rd("its_type_counts.tsv")
sheet("S10", "rDNA (ITS1, ITS2) copy types per accession from genomic reads (25-mer typing; Fig. 4D, Fig. S6).",
      ["Sample ID", "Accession", "Region", "Type", "Reads", "Proportion of assigned"],
      [[r[0], nm(r[0])] + r[1:] for r in ic[1:]],
      ["Types: T = S. tuberosa haplotypes (2501_ITS1_H1, 2501_ITS2_H1/H2, 2503_ITS1_H1, 2503_ITS2_h3); X (= V, S. venulosa type) = S. bahiensis non-T "
       "haplotypes (2503_ITS1_H2, 2503_ITS2_h4); M = S. mombin haplotypes (2504). shared = ITS k-mers but none diagnostic; "
       "ambiguous = best and second type within 2 k-mers; unmatched = mapped but no k-mer of a known haplotype.",
       "Validation with simulated mixtures: estimates within ±6 percentage points of the true proportions (Fig. S6A)."],
      fmt={6: "0.000"})
vf = rd("its_variant_freqs.tsv")
sheet("S10b", "Per-position allele counts of ITS reads on the S. tuberosa haplotype.", vf[0], vf[1:],
      ["[Partial: S. bahiensis, 'Siriumbu', S. dulcis, S. dulcis 'Mirin'. Re-run its_pipeline.sh (resumes) to add the remaining accessions.]"])

# S11 plastomes
pc = rd("plastome_pairwise_corrected.tsv")
rows = [[nm(r[0]) if r[0] in NAME else r[0], nm(r[1]) if r[1] in NAME else r[1]] + r[2:] for r in pc[1:]]
sheet("S11", "Pairwise SNPs between plastomes re-assembled with GetOrganelle and GenBank records (SSC orientation corrected).",
      ["Plastome 1", "Plastome 2", "SNPs total", "SNPs outside SSC", "SNPs in SSC", "Note"], rows,
      ["Re-assembled: S. tuberosa 162,075 bp; 'Umbucajazinho' 162,075 bp; S. bahiensis 162,233 bp (k-mer coverage ~30×). "
       "S. venulosa did not circularise. Raw (uncorrected) comparison: sheet S11b; diagnostic positions: S11c."])
raw = [l.strip() for l in open(os.path.join(D, "plastome_pairwise_raw.txt")) if "SNPs" in l and "pairwise" not in l]
rows = []
for l in raw:
    t = l.split(); rows.append([nm(t[0]) if t[0] in NAME else t[0], nm(t[1]) if t[1] in NAME else t[1], int(t[2]), int(t[4])])
sheet("S11b", "Pairwise differences before orientation correction (MAFFT alignment of GetOrganelle path 1).",
      ["Plastome 1", "Plastome 2", "SNPs", "Indel columns"], rows,
      ["Thousands of differences between re-assembled and GenBank records come from the SSC flip-flop isomer (Fig. S7A)."])
dsx = rd("diagnostic_sites_KU756562.tsv")
sheet("S11c", "The 381 SNPs between the S. tuberosa-type (KU756562) and S. bahiensis (KU756561) plastomes.",
      ["Position on KU756562", "S. tuberosa allele", "S. bahiensis allele"], dsx[1:],
      ["Used by plastid_typing.sh to type the plastome of any accession from raw reads."])

# S12 software
sw = [["Read mapping", "BWA-MEM", "[version]", "default; samtools fixmate/sort/markdup -r -s; MAPQ ≥ 20 downstream"],
      ["SAM/BAM, calling", "samtools / bcftools", "[version] (htslib 1.16)", "mpileup -q 20 -Q 20, call -mv, biallelic SNPs, QUAL ≥ 30"],
      ["Genotype likelihoods, D statistics", "ANGSD", "0.940", "-GL 2 -doSaf 1 / realSFS; -doAbbababa 1, -blockSize 5000000, jackKnife.R"],
      ["Reference-free distances", "Skmer", "[version]", "default"],
      ["SNP distances", "VCF2Dis", "[version]", "p-distance matrix"],
      ["Networks, δ scores, triplets", "custom Python (fig1/analysis.py)", "-", "NJ; circular split network fitted by NNLS; Holland δ"],
      ["Repeats", "RepeatExplorer2", "[version]", "comparative clustering, ~111,000 reads per accession"],
      ["Plastome assembly", "GetOrganelle", "[version]", "-F embplant_pt -R 15 -k 21,45,65,85,105, seed KU756562"],
      ["Alignment", "MAFFT", "[version]", "--auto"],
      ["Plastome tree", "FastTree", "[version]", "GTR, SH-like support (as in Fig. 1A)"],
      ["Subsampling", "seqtk", "[version]", "sample -s (same seed for R1/R2)"],
      ["X-site, spectrum, allele tracing, rDNA typing", "custom Python", "-",
       "ancestry_tracts.py, site_spectrum.py, trace_alleles.py, its_type_counts.py (k = 25), validated by simulation (Fig. S8, S6A)"]]
sheet("S12", "Software, versions and main parameters.", ["Step", "Software", "Version", "Main parameters"], sw,
      ["All scripts are provided in the code archive (Supplementary Data) [GitHub/Zenodo DOI to be added]."], widths={4: 90})

# S13 GenBank comparison
t13 = rd(os.path.join("genbank", "table_S13.tsv"))
sheet("S13", "Comparison of each accession with GenBank sequences of other authors (psbA-trnH, nrDNA ETS; Fig. S9).",
      t13[0], t13[1:],
      ["Consensus: majority-rule consensus of reads mapped to a S. tuberosa record; records ≤1 diff = GenBank records of the best species within one difference.",
       "ETS copy types: reads assigned to the GenBank species of their best hits, hybrid taxa (S. bahiensis, Spondias sp.) excluded; the S. tuberosa ETS type is shared with some S. mombin and S. purpurea records and appears as 'unresolved' (99.9% of S. tuberosa reads).",
       "GenBank sequences mostly from Machado et al. (2015) and later work of the same group. Sheets S13b (records per species and locus) and S13c (read assignment per locus)."],
      fmt={i: "0.000" for i in range(10, 16)})
gs = rd(os.path.join("genbank", "genbank_summary.tsv"))
sheet("S13b", "GenBank records used, per locus and species.", gs[0], gs[1:])
ra = rd(os.path.join("genbank", "read_assignment.tsv"))
sheet("S13c", "Read assignment to GenBank species per accession and locus.", ra[0], ra[1:])

# contents
contents["A1"] = "Supplementary Tables — Spondias hybridization"; contents["A1"].font = Font(name=F, bold=True, size=12)
contents["A3"] = "Sheet"; contents["B3"] = "Content"
for c in ("A3", "B3"): contents[c].font = Font(name=F, bold=True, size=9); contents[c].fill = HDR
for i, (code, t) in enumerate(TABLES, 4):
    a = contents.cell(row=i, column=1, value=code); a.hyperlink = f"#'{code}'!A1"; a.font = Font(name=F, size=9, color="1F4E9E", underline="single")
    contents.cell(row=i, column=2, value=t).font = Font(name=F, size=9)
contents.column_dimensions["A"].width = 8; contents.column_dimensions["B"].width = 120
os.makedirs(os.path.join(B, "tables"), exist_ok=True)
out = os.path.join(B, "tables", "Supplementary_Tables.xlsx"); wb.save(out); print(out, len(TABLES), "sheets")
```
