## Supplementary for "Recurrent first-generation hybridization explains cytonuclear discordance in *Spondias*(Anacardiaceae)": figure1.py

```
"""Draft of a revised Fig. 1: plastome vs nuclear tanglegram + split networks."""
import json, re
import numpy as np
import matplotlib
matplotlib.use("Agg")
import matplotlib.pyplot as plt
from matplotlib.lines import Line2D
from analysis import read_phylip, nj, ORDER

plt.rcParams.update({"font.family": "DejaVu Sans", "font.size": 8.5,
                     "svg.fonttype": "none", "pdf.fonttype": 42})

# ------------------------------------------------------------------ labels / colours
LAB = {
    "S. tuberosa": r"$\it{S.}$ $\it{tuberosa}$", "Umbucajazinho": "'Umbucajazinho'",
    "S. bahiensis": r"$\it{S.}$ $\it{bahiensis}$", "S. venulosa": r"$\it{S.}$ $\it{venulosa}$",
    "S. mombin": r"$\it{S.}$ $\it{mombin}$", "Siriumbu": "'Siriumbu'",
    "S. purpurea": r"$\it{S.}$ $\it{purpurea}$", "S. purpurea 'Umbuguela'": r"$\it{S.}$ $\it{purpurea}$ 'Umbuguela'",
    "S. dulcis": r"$\it{S.}$ $\it{dulcis}$", "S. dulcis 'Mirin'": r"$\it{S.}$ $\it{dulcis}$ 'Mirin'",
}
PLASTID = {  # observed plastome group (data, not inference)
    "S. tuberosa": "tub", "Umbucajazinho": "tub", "S. bahiensis": "tub", "S. venulosa": "tub",
    "S. mombin": "mom", "Siriumbu": "pur", "S. purpurea": "pur", "S. purpurea 'Umbuguela'": "pur",
    "S. dulcis": "dul", "S. dulcis 'Mirin'": "dul",
}
COL = {"tub": "#2F7D4A", "pur": "#7B4FA0", "mom": "#C7702A", "dul": "#7A7A7A"}
INK = "#222222"; MUTED = "#8A8A8A"


# ------------------------------------------------------------------ newick
class Node:
    def __init__(self, name=None, length=0.0, support=None):
        self.name, self.length, self.support, self.children = name, length, support, []

    def leaves(self):
        return [self] if not self.children else [l for c in self.children for l in c.leaves()]


def parse_newick(s):
    s = s.strip().rstrip(";")
    toks = re.findall(r"'[^']*'|[(),:]|[^(),:']+", s)
    pos = 0

    def node():
        nonlocal pos
        n = Node()
        if toks[pos] == "(":
            pos += 1
            n.children.append(node())
            while toks[pos] == ",":
                pos += 1
                n.children.append(node())
            assert toks[pos] == ")"; pos += 1
        if pos < len(toks) and toks[pos] not in "(),:":
            lab = toks[pos].strip("'"); pos += 1
            if n.children:
                try: n.support = float(lab)
                except ValueError: n.name = lab
            else:
                n.name = lab
        if pos < len(toks) and toks[pos] == ":":
            pos += 1; n.length = float(toks[pos]); pos += 1
        return n
    return node()


def collapse(n, minlen):
    """Collapse internal branches <= minlen (FastTree floor) into polytomies."""
    new = []
    for c in n.children:
        collapse(c, minlen)
        if c.children and c.length <= minlen + 1e-12:
            new.extend(c.children)
        else:
            new.append(c)
    n.children = new


# ------------------------------------------------------------------ NJ -> rooted Node
def nj_rooted(D, outgroup):
    codes = [f"T{i}" for i in range(len(ORDER))]
    t = parse_newick(nj(D, codes))
    # build undirected graph
    adj, lens = {}, {}
    cnt = [0]

    def walk(n, parent):
        nid = n.name if n.name else f"I{cnt[0]}"; cnt[0] += 1 if not n.name else 0
        adj.setdefault(nid, [])
        if parent is not None:
            adj[nid].append(parent); adj[parent].append(nid)
            lens[frozenset((nid, parent))] = n.length
        for c in n.children:
            walk(c, nid)
    walk(t, None)
    og = {f"T{ORDER.index(o)}" for o in outgroup}

    def side(a, b):  # leaves reachable from b without passing a
        stack, seen, out = [b], {a}, set()
        while stack:
            x = stack.pop(); seen.add(x)
            if x.startswith("T"): out.add(x)
            stack += [y for y in adj[x] if y not in seen]
        return out
    for e in lens:
        a, b = tuple(e)
        if side(a, b) == og: break
        if side(b, a) == og: a, b = b, a; break
    L = lens[frozenset((a, b))]

    def build(x, parent, length):
        n = Node(ORDER[int(x[1:])] if x.startswith("T") else None, length)
        for y in adj[x]:
            if y != parent:
                n.children.append(build(y, x, lens[frozenset((x, y))]))
        return n
    root = Node()
    root.children = [build(a, b, L / 2), build(b, a, L / 2)]
    return root


# ------------------------------------------------------------------ cladogram layout
def depth(n):
    return 0 if not n.children else 1 + max(depth(c) for c in n.children)


def order_children(n, key):
    for c in n.children:
        order_children(c, key)
    n.children.sort(key=lambda c: np.mean([key(l.name) for l in c.leaves()]))


def layout(n, ypos, x_of):
    """leaves at x=0, internal nodes to the left (negative), cladogram."""
    if not n.children:
        n.x, n.y = 0.0, ypos[n.name]
    else:
        for c in n.children:
            layout(c, ypos, x_of)
        n.x = -depth(n) * x_of
        n.y = np.mean([min(c.y for c in n.children), max(c.y for c in n.children)])


def draw_tree(ax, n, flip=1.0, x0=0.0, sup_fmt=None):
    for c in n.children:
        ax.plot([x0 + flip * n.x, x0 + flip * n.x], [n.y, c.y], color=INK, lw=1.1, solid_capstyle="round")
        ax.plot([x0 + flip * n.x, x0 + flip * c.x], [c.y, c.y], color=INK, lw=1.1, solid_capstyle="round")
        if c.children and c.support is not None and sup_fmt:
            ax.text(x0 + flip * c.x - flip * 0.06, c.y + 0.18, sup_fmt(c.support), fontsize=7,
                    color=MUTED, ha="right" if flip > 0 else "left", va="bottom")
        draw_tree(ax, c, flip, x0, sup_fmt)


# ------------------------------------------------------------------ split network (median network, equal angle)
def split_network(ax, D, info, min_frac=0.008, title=""):
    order = info["order"]; n = len(order)
    pos = {t: k for k, t in enumerate(order)}
    nontriv = sum(s["weight"] for s in info["splits"] if not s["trivial"])
    splits = []
    for s in info["splits"]:
        taxa = set(s["taxa"])
        if order[0] in taxa:
            taxa = set(order) - taxa
        if not s["trivial"] and s["weight"] < min_frac * nontriv:
            continue
        ks = sorted(pos[t] for t in taxa)
        ang = np.pi * (ks[0] + ks[-1]) / n  # mid-arc angle (taxon k at 2*pi*k/n)
        splits.append((taxa, s["weight"], np.array([np.cos(ang), np.sin(ang)])))
    # pendant edges for taxa lacking a trivial split in the fit (weight 0)
    have = {next(iter(t)) for t, w, v in splits if len(t) == 1}
    m = len(splits)
    vec = lambda taxon: tuple(int(taxon in t) for t, w, v in splits)
    nodes = {vec(t) for t in order}
    leafnode = {t: vec(t) for t in order}
    # median closure
    changed = True
    while changed:
        changed = False
        cur = list(nodes)
        for i in range(len(cur)):
            for j in range(i + 1, len(cur)):
                for k in range(j + 1, len(cur)):
                    med = tuple(int(a + b + c >= 2) for a, b, c in zip(cur[i], cur[j], cur[k]))
                    if med not in nodes:
                        nodes.add(med); changed = True
    W = np.array([w for t, w, v in splits]); V = np.array([v for t, w, v in splits])
    xy = {nd: (np.array(nd)[:, None] * W[:, None] * V).sum(0) for nd in nodes}
    nl = list(nodes)
    for i in range(len(nl)):
        for j in range(i + 1, len(nl)):
            diff = [k for k in range(m) if nl[i][k] != nl[j][k]]
            if len(diff) == 1:
                a, b = xy[nl[i]], xy[nl[j]]
                ax.plot([a[0], b[0]], [a[1], b[1]], color=INK, lw=0.9, solid_capstyle="round")
    allxy = np.array(list(xy.values())); span = np.ptp(allxy, 0).max()
    centre = allxy.mean(0)
    texts = []
    for t in order:
        p = xy[leafnode[t]]
        d = p - centre; d = d / (np.linalg.norm(d) + 1e-12)
        ax.plot(*p, "o", ms=4.2, color=COL[PLASTID[t]], zorder=3, mec="white", mew=0.6)
        lp = p + d * span * 0.04
        ha = "left" if d[0] > 0.3 else ("right" if d[0] < -0.3 else "center")
        va = "bottom" if d[1] > 0.3 else ("top" if d[1] < -0.3 else "center")
        texts.append(ax.text(*lp, LAB[t], ha=ha, va=va, fontsize=7.6, color=INK))
    ax._labels = texts
    # scale bar
    sb = 10 ** np.floor(np.log10(span / 6)); sb = sb * (2 if span / sb > 14 else 1)
    x0, y0 = allxy[:, 0].min(), allxy[:, 1].min() - span * 0.10
    ax.plot([x0, x0 + sb], [y0, y0], color=INK, lw=1)
    ax.text(x0 + sb / 2, y0 - span * 0.012, f"{sb:g}", ha="center", va="top", fontsize=7, color=MUTED)
    ax.set_aspect("equal"); ax.axis("off")
    pad = span * 0.32
    ax.set_xlim(allxy[:, 0].min() - pad, allxy[:, 0].max() + pad)
    ax.set_ylim(allxy[:, 1].min() - pad * 0.75, allxy[:, 1].max() + pad * 0.6)
    ax.set_title(title, fontsize=9, loc="left", color=INK)


def repel(ax, texts, iters=200):
    """Nudge overlapping labels apart vertically (display coords)."""
    r = ax.figure.canvas.get_renderer()
    inv = ax.transData.inverted()
    for _ in range(iters):
        moved = False
        boxes = [t.get_window_extent(r).expanded(1.04, 1.12) for t in texts]
        for i in range(len(texts)):
            for j in range(i + 1, len(texts)):
                if boxes[i].overlaps(boxes[j]):
                    a, b = texts[i], texts[j]
                    up, dn = (a, b) if boxes[i].y0 + boxes[i].y1 >= boxes[j].y0 + boxes[j].y1 else (b, a)
                    for t, sgn in ((up, 1), (dn, -1)):
                        x, y = ax.transData.transform(t.get_position())
                        t.set_position(inv.transform((x, y + sgn * 1.5)))
                    moved = True
        if not moved:
            break


# ------------------------------------------------------------------ main
if __name__ == "__main__":
    # plastome tree
    cp = parse_newick(open("data/cloro.nwk").read())
    rename = {"Spondias mirin": "S. dulcis 'Mirin'", "Spondias dulcis": "S. dulcis", "KY828469": "S. mombin",
              "Spondias cera": "Siriumbu", "Spondias purpurea umbuguela": "S. purpurea 'Umbuguela'",
              "Spondias purpurea": "S. purpurea", "Spondias venulosa": "S. venulosa", "KU756561": "S. bahiensis",
              "Spondias sp": "Umbucajazinho", "KU756562": "S. tuberosa"}
    for l in cp.leaves():
        l.name = rename[l.name]
    collapse(cp, 0.00055)

    Dsk = read_phylip("data/skmer.phy"); Dvc = read_phylip("data/vcf2dis.phy")
    nuc = nj_rooted(Dsk, ["S. dulcis", "S. dulcis 'Mirin'"])

    # leaf order: plastome tree in a fixed reading order, nuclear tree rotated to match
    pref = ["S. dulcis", "S. dulcis 'Mirin'", "S. mombin", "S. tuberosa", "Umbucajazinho", "S. bahiensis",
            "S. venulosa", "Siriumbu", "S. purpurea", "S. purpurea 'Umbuguela'"]
    order_children(cp, lambda t: pref.index(t))
    yl = {l.name: -k for k, l in enumerate(cp.leaves())}
    # nuclear tree: try every rotation of every internal node, keep the one with fewest crossings
    internals = []
    def collect(n):
        if n.children:
            internals.append(n); [collect(c) for c in n.children]
    collect(nuc)
    import itertools as it
    best = None
    for flips in it.product([0, 1], repeat=len(internals)):
        for n, f in zip(internals, flips):
            n.children.sort(key=lambda c: np.mean([-yl[l.name] for l in c.leaves()]), reverse=bool(f))
        r = [l.name for l in nuc.leaves()]
        cross = sum(1 for a, b in it.combinations(ORDER, 2)
                    if (yl[a] - yl[b]) * (r.index(b) - r.index(a)) < 0)
        disp = sum(abs(-yl[t] - r.index(t)) for t in ORDER)
        if best is None or (cross, disp) < best[0]:
            best = ((cross, disp), flips)
    for n, f in zip(internals, best[1]):
        n.children.sort(key=lambda c: np.mean([-yl[l.name] for l in c.leaves()]), reverse=bool(f))
    yr = {l.name: -k for k, l in enumerate(nuc.leaves())}

    fig = plt.figure(figsize=(7.2, 7.6))
    axT = fig.add_axes([0.0, 0.50, 1.0, 0.47])
    xs = 0.55
    layout(cp, yl, xs); layout(nuc, yr, xs)
    gap = 7.6  # distance between leaf tips of the two trees
    draw_tree(axT, cp, 1.0, 0.0, sup_fmt=lambda s: f"{s:.2f}")
    draw_tree(axT, nuc, -1.0, gap)
    for t in ORDER:
        c = COL[PLASTID[t]]
        axT.text(0.12, yl[t], LAB[t], va="center", ha="left", fontsize=8, color=INK)
        axT.text(gap - 0.12, yr[t], LAB[t], va="center", ha="right", fontsize=8, color=INK)
        axT.plot([2.95, gap - 2.95], [yl[t], yr[t]], color=c, lw=1.6, alpha=0.85, solid_capstyle="round")
        axT.plot(0.04, yl[t], "o", ms=3.6, color=c, mec="white", mew=0.5, zorder=3)
        axT.plot(gap - 0.04, yr[t], "o", ms=3.6, color=c, mec="white", mew=0.5, zorder=3)
    axT.set_xlim(-depth(cp) * xs - 0.4, gap + depth(nuc) * xs + 0.4)
    axT.set_ylim(-len(ORDER) + 0.2, 1.4)
    axT.axis("off")
    axT.text(-depth(cp) * xs - 0.3, 1.05, "A  Plastome (ML)", fontsize=9.5, weight="bold", color=INK)
    axT.text(gap + depth(nuc) * xs + 0.3, 1.05, "Nuclear (Skmer distances, NJ)  B", fontsize=9.5,
             weight="bold", color=INK, ha="right")

    axC = fig.add_axes([0.0, 0.03, 0.5, 0.45]); axD = fig.add_axes([0.5, 0.03, 0.5, 0.45])
    split_network(axC, Dsk, json.load(open("results/skmer_ingroup_circular_splits.json")),
                  title="")
    split_network(axD, Dvc, json.load(open("results/vcf2dis_ingroup_circular_splits.json")),
                  title="")
    fig.text(0.015, 0.475, "C  Split network, Skmer distances", fontsize=9.5, weight="bold", color=INK)
    fig.text(0.515, 0.475, "D  Split network, SNP distances", fontsize=9.5, weight="bold", color=INK)
    fig.canvas.draw()
    for ax in (axC, axD):
        repel(ax, ax._labels)
    handles = [Line2D([], [], color=COL[k], lw=2.2, label=l) for k, l in
               [("tub", r"$\it{S.}$ $\it{tuberosa}$-type plastome"), ("pur", r"$\it{S.}$ $\it{purpurea}$-type plastome"),
                ("mom", r"$\it{S.}$ $\it{mombin}$ plastome"), ("dul", r"$\it{S.}$ $\it{dulcis}$ plastome")]]
    fig.legend(handles=handles, loc="lower center", ncol=4, frameon=False, fontsize=7.6,
               bbox_to_anchor=(0.5, 0.0))
    for ext in ("png", "pdf", "svg"):
        fig.savefig(f"results/Figure1_draft.{ext}", dpi=300)
    print("saved")
```
