## Supplementary for "Recurrent first-generation hybridization explains cytonuclear discordance in *Spondias*(Anacardiaceae)": figure2.py

```
"""Draft of a revised Fig. 2 from the RepeatExplorer2 comparative run."""
import csv
import numpy as np
import matplotlib
matplotlib.use("Agg")
import matplotlib.pyplot as plt
from matplotlib.colors import PowerNorm, LinearSegmentedColormap
from matplotlib.patches import Patch

plt.rcParams.update({"font.family": "DejaVu Sans", "font.size": 8, "pdf.fonttype": 42, "svg.fonttype": "none"})
INK, MUTED, GRID = "#222222", "#6b6b6b", "#e6e6e3"

ACC = ["S. tuberosa", "Umbucajazinho", "S. bahiensis", "S. venulosa", "S. mombin", "Siriumbu",
       "S. purpurea", "S. purpurea 'Umbuguela'", "S. dulcis", "S. dulcis 'Mirin'"]
LAB = {"S. tuberosa": r"$\it{S.\,tuberosa}$", "Umbucajazinho": "'Umbucajazinho'",
       "S. bahiensis": r"$\it{S.\,bahiensis}$", "S. venulosa": r"$\it{S.\,venulosa}$",
       "S. mombin": r"$\it{S.\,mombin}$", "Siriumbu": "'Siriumbu'", "S. purpurea": r"$\it{S.\,purpurea}$",
       "S. purpurea 'Umbuguela'": "'Umbuguela'", "S. dulcis": r"$\it{S.\,dulcis}$",
       "S. dulcis 'Mirin'": "'Mirin'"}

# ---------------------------------------------------------------- data
comp = {r[0]: [float(x) for x in r[1:]] for r in csv.reader(open("results/composition_by_category.tsv"), delimiter="\t")
        if r[0] not in ("category",)}
hdr = next(csv.reader(open("results/composition_by_category.tsv"), delimiter="\t"))[1:]
idx = [hdr.index(a) for a in ACC]
get = lambda k: np.array([comp[k][i] for i in idx]) if k in comp else np.zeros(len(ACC))
GROUPS = [  # (label, members, colour) — categorical slots in fixed order
    ("Satellite DNA", ["Satellite DNA"], "#2a78d6"),
    ("rDNA (45S + 5S)", ["45S rDNA", "5S rDNA"], "#eb6834"),
    ("Ty1/copia", ["Ty1/copia Angela", "Ty1/copia other"], "#1baf7a"),
    ("Ty3/gypsy Athila", ["Ty3/gypsy Athila"], "#eda100"),
    ("Ty3/gypsy CRM", ["Ty3/gypsy CRM"], "#e87ba4"),
    ("Ty3/gypsy other", ["Ty3/gypsy Tat/Retand", "Ty3/gypsy other"], "#008300"),
    ("LTR unclassified", ["LTR unclassified"], "#6250d6"),
    ("LINE + DNA transposons", ["LINE", "DNA transposons"], "#e34948"),
    ("Unclassified repeats", ["Unclassified"], "#b5b5b0"),
]

rows = list(csv.reader(open("results/cluster_proportions.tsv"), delimiter="\t"))
h2 = rows[0]; cidx = [h2.index(a) for a in ACC]
sat = {r[0]: (r[2], np.array([float(r[i]) for i in cidx])) for r in rows[1:] if r[1] == "Satellite DNA"}
SAT_ORDER = [  # rows grouped by where each family occurs
    ("Shared by all", ["CL14", "CL24"]),
    (r"$\it{S.\,tuberosa}$ group", ["CL2", "CL5", "CL44"]),
    (r"$\it{S.\,mombin}$ group", ["CL3", "CL33", "CL36"]),
    (r"$\it{S.\,purpurea}$ group", ["CL1", "CL7", "CL9", "CL29", "CL21", "CL37", "CL60"]),
    (r"$\it{S.\,dulcis}$ group", ["CL4", "CL13", "CL43", "CL55", "CL70", "CL93"]),
]

mix = list(csv.DictReader(open("results/all_repeats_mixture_scan.tsv"), delimiter="\t"))
PROPOSED = {"Siriumbu": ("S. tuberosa", "S. purpurea"), "S. venulosa": ("S. tuberosa", "S. mombin"),
            "S. bahiensis": ("S. tuberosa", "S. venulosa"), "Umbucajazinho": ("S. tuberosa", "S. bahiensis")}
FOCAL = ["Siriumbu", "S. venulosa", "S. bahiensis", "Umbucajazinho",
         "S. purpurea 'Umbuguela'", "S. purpurea", "S. mombin", "S. tuberosa"]

# ---------------------------------------------------------------- figure
fig = plt.figure(figsize=(7.4, 11.2))

# A: composition
axA = fig.add_axes([0.10, 0.765, 0.60, 0.205])
x = np.arange(len(ACC)); bottom = np.zeros(len(ACC))
for lab, mem, col in GROUPS:
    v = sum(get(m) for m in mem)
    axA.bar(x, v, 0.72, bottom=bottom, color=col, edgecolor="white", linewidth=0.8, label=lab)
    bottom += v
for i, t in enumerate(bottom):
    axA.text(i, t + 0.5, f"{t:.1f}", ha="center", va="bottom", fontsize=7, color=MUTED)
axA.set_xticks(x); axA.set_xticklabels([LAB[a] for a in ACC], rotation=40, ha="right")
axA.set_ylabel("Nuclear genome proportion (%)", color=INK)
axA.set_ylim(0, 36); axA.yaxis.grid(True, color=GRID, lw=0.6); axA.set_axisbelow(True)
for s in ("top", "right"): axA.spines[s].set_visible(False)
for s in ("left", "bottom"): axA.spines[s].set_color("#9a9a96")
axA.tick_params(colors=INK, length=2)
axA.legend(handles=[Patch(color=c, label=l) for l, m, c in GROUPS][::-1], frameon=False, fontsize=7.2,
           loc="upper left", bbox_to_anchor=(1.01, 1.0), handlelength=1.1, handleheight=1.1)
fig.text(0.015, 0.978, "A  Repeat composition (RepeatExplorer2, comparative clustering)", fontsize=9.5,
         weight="bold", color=INK)

# B: satellite heatmap
order_rows = [(g, c) for g, cl in SAT_ORDER for c in cl]
M = np.array([sat[c][1] for g, c in order_rows])
axB = fig.add_axes([0.37, 0.29, 0.45, 0.365])
cmap = LinearSegmentedColormap.from_list("blue", ["#f6f9fe", "#cde2fb", "#86b6ef", "#3987e5", "#1c5cab", "#0d366b"])
im = axB.imshow(M, aspect="auto", cmap=cmap, norm=PowerNorm(0.45, vmin=0, vmax=7.5), interpolation="nearest")
for i in range(M.shape[0]):
    for j in range(M.shape[1]):
        v = M[i, j]
        if v >= 0.05:
            axB.text(j, i, f"{v:.1f}" if v >= 0.95 else f"{v:.2f}", ha="center", va="center", fontsize=5.8,
                     color="white" if v > 1.6 else INK)
axB.set_xticks(range(len(ACC))); axB.set_xticklabels([LAB[a] for a in ACC], rotation=40, ha="right")
axB.set_yticks(range(len(order_rows)))
axB.set_yticklabels([f"{c}  {sat[c][0].split('/')[0]}" for g, c in order_rows], fontsize=6.6)
axB.tick_params(length=0, colors=INK)
for s in axB.spines.values(): s.set_visible(False)
# group separators and labels
k = 0
for g, cl in SAT_ORDER:
    if k: axB.axhline(k - 0.5, color="white", lw=2.2)
    axB.text(-0.37, k + (len(cl) - 1) / 2, g, ha="right", va="center", fontsize=7.2, color=INK,
             transform=axB.get_yaxis_transform())
    k += len(cl)
for j in (3.5, 4.5, 7.5):
    axB.axvline(j, color="white", lw=2.2)
cax = fig.add_axes([0.84, 0.47, 0.013, 0.18])
cb = fig.colorbar(im, cax=cax, ticks=[0, 0.5, 1, 2, 4, 7]); cb.outline.set_visible(False)
cb.ax.tick_params(labelsize=6.5, length=2, colors=INK); cb.set_label("% of nuclear reads", fontsize=7, color=INK)
fig.text(0.015, 0.675, "B  Satellite DNA clusters", fontsize=9.5, weight="bold", color=INK)

# C: mixture test
axC = fig.add_axes([0.30, 0.055, 0.40, 0.145])
fig.text(0.015, 0.215, "C  Two-parent mixture fit of the repeatome (117 nuclear clusters)", fontsize=9.5, weight="bold", color=INK)
for i, h in enumerate(FOCAL):
    sub = sorted([r for r in mix if r["focal"] == h], key=lambda r: float(r["residual"]))
    best = sub[0]; g = float(best["gain_vs_single"])
    axC.plot([0, g], [i, i], color="#cfcfca", lw=1.2, zorder=1)
    axC.plot(g, i, "o", ms=6, color="#1c5cab", mec="white", mew=0.8, zorder=3)
    ab = {"S. tuberosa": "tub", "Umbucajazinho": "Umbj", "S. bahiensis": "bah", "S. venulosa": "ven",
          "S. mombin": "mom", "Siriumbu": "Sir", "S. purpurea": "pur", "S. purpurea 'Umbuguela'": "Umbg",
          "S. dulcis": "dul", "S. dulcis 'Mirin'": "mir"}
    if g > 0.15:
        axC.text(1.02, i, f"{ab[best['parent_A']]} × {ab[best['parent_B']]}  (α = {float(best['alpha_A']):.2f})",
                 va="center", fontsize=6.6, color=MUTED, transform=axC.get_yaxis_transform())
    if h in PROPOSED:
        p = next(r for r in sub if {r["parent_A"], r["parent_B"]} == set(PROPOSED[h]))
        axC.plot(float(p["gain_vs_single"]), i, "o", ms=6, mfc="white", mec="#e34948", mew=1.4, zorder=2)
axC.set_yticks(range(len(FOCAL))); axC.set_yticklabels([LAB[a] for a in FOCAL], fontsize=7.2)
axC.set_ylim(len(FOCAL) - 0.5, -0.5); axC.set_xlim(-0.03, 1.0)
axC.axhline(3.5, color="#9a9a96", lw=0.6, ls=(0, (2, 2)))
axC.text(0.98, 3.62, "controls", ha="right", va="top", fontsize=6.6, color=MUTED)
axC.set_xticks([0, 0.5, 1]); axC.xaxis.grid(True, color=GRID, lw=0.6); axC.set_axisbelow(True)
axC.set_xlabel("Residual reduction\nvs. best single taxon", fontsize=7, color=INK)
for s in ("top", "right"): axC.spines[s].set_visible(False)
for s in ("left", "bottom"): axC.spines[s].set_color("#9a9a96")
axC.tick_params(colors=INK, length=2, labelsize=7)
fig.legend(handles=[plt.Line2D([], [], ls="", marker="o", ms=6, color="#1c5cab", mec="white", label="best pair"),
                    plt.Line2D([], [], ls="", marker="o", ms=6, mfc="white", mec="#e34948", mew=1.4,
                               label="pair proposed in the manuscript")],
           loc="lower right", bbox_to_anchor=(0.99, 0.03), frameon=False, fontsize=7)

for ext in ("png", "pdf", "svg"):
    fig.savefig(f"results/Figure2_draft.{ext}", dpi=300)
print("saved")
```
