## Supplementary for "Recurrent first-generation hybridization explains cytonuclear discordance in *Spondias*(Anacardiaceae)": figure3.py

```
import csv
import matplotlib; matplotlib.use("Agg")
import matplotlib.pyplot as plt
plt.rcParams.update({"font.family":"DejaVu Sans","font.size":8.5,"pdf.fonttype":42})
snp={r["Sample"]:r for r in csv.DictReader(open("snp.tsv"),delimiter="\t")}
ang={r["Sample"]:r for r in csv.DictReader(open("angsd.tsv"),delimiter="\t")}
ORDER=["tuberosa","spondias_sp","bahiensis","venulosa","mombin","cera","purpurea","umbuguela","dulcis","mirin"]
LAB={"tuberosa":r"$\it{S.\,tuberosa}$","spondias_sp":"'Umbucajazinho'","bahiensis":r"$\it{S.\,bahiensis}$",
 "venulosa":r"$\it{S.\,venulosa}$","mombin":r"$\it{S.\,mombin}$","cera":"'Siriumbu'","purpurea":r"$\it{S.\,purpurea}$",
 "umbuguela":"'Umbuguela'","dulcis":r"$\it{S.\,dulcis}$","mirin":"'Mirin'"}
INK,MUTED,GRID="#222222","#6b6b6b","#e6e6e3"; C1,C2="#1c5cab","#eb6834"
fig,(a,b)=plt.subplots(1,2,figsize=(7.2,3.6),gridspec_kw={"width_ratios":[1.35,1]},sharey=True)
y=list(range(len(ORDER)))
for i,s in enumerate(ORDER):
    h_a=float(ang[s]["Het_per_kb"]); h_g=float(snp[s]["Heterozygosity_per_kb"])
    a.plot([h_a,h_g],[i,i],color="#d6d6d1",lw=1.2,zorder=1)
    a.plot(h_g,i,"o",ms=6,mfc="white",mec=C2,mew=1.5,zorder=2)
    a.plot(h_a,i,"o",ms=6.5,color=C1,mec="white",mew=0.8,zorder=3)
    a.text(max(h_a,h_g)+1.0,i,f"{h_a:.1f}",va="center",fontsize=7.2,color=INK)
    d=float(snp[s]["Divergence_from_ref_pct"])
    b.plot([0,d],[i,i],color="#d6d6d1",lw=1.2); b.plot(d,i,"o",ms=6,color="#555555",mec="white",mew=0.8)
    b.text(d+0.12,i,f"{d:.2f}",va="center",fontsize=7.2,color=INK)
a.set_yticks(y); a.set_yticklabels([LAB[s] for s in ORDER]); a.invert_yaxis()
a.set_xlim(0,44); b.set_xlim(0,6.3)
a.set_xlabel("Heterozygous sites per kb",color=INK); b.set_xlabel("Divergence from the reference (%)",color=INK)
for ax in (a,b):
    ax.xaxis.grid(True,color=GRID,lw=0.6); ax.set_axisbelow(True); ax.tick_params(length=0,colors=INK)
    for sp in ax.spines.values(): sp.set_visible(False)
fig.text(0.01,0.955,"A  Heterozygosity",fontsize=9.5,weight="bold",color=INK)
fig.text(0.585,0.955,r"B  Divergence from $\it{S.\,tuberosa}$",fontsize=9.5,weight="bold",color=INK)
h1=plt.Line2D([],[],ls="",marker="o",ms=6.5,color=C1,mec="white",label="genotype likelihoods (ANGSD; value shown)")
h2=plt.Line2D([],[],ls="",marker="o",ms=6,mfc="white",mec=C2,mew=1.5,label="hard genotype calls (≥5 reads)")
fig.legend(handles=[h1,h2],loc="lower left",bbox_to_anchor=(0.16,0.0),ncol=2,frameon=False,fontsize=7.2)
fig.subplots_adjust(left=0.16,right=0.97,top=0.90,bottom=0.21,wspace=0.12)
for e in ("png","pdf"): fig.savefig(f"Figure3_draft.{e}",dpi=300)
for s in ORDER: print(s, ang[s]["Het_per_kb"], snp[s]["Heterozygosity_per_kb"], round(float(ang[s]["Het_per_kb"])/float(snp[s]["Heterozygosity_per_kb"]),2), snp[s]["HET_removed_lowAB"], snp[s]["HET"], round(int(snp[s]["HET_removed_lowAB"])/(int(snp[s]["HET"])+int(snp[s]["HET_removed_lowAB"])),3))
```
