## Supplementary for "Recurrent first-generation hybridization explains cytonuclear discordance in *Spondias*(Anacardiaceae)": figure4.py

```
#!/usr/bin/env python3
"""Figure 4 - S. bahiensis and Umbucajazinho are reciprocal F1 hybrids S. tuberosa x X.
A  X-allele read fraction in 2-Mb windows along the genome
B  distribution of window values vs. expectation for a backcross (tub x F1)
C  per-site X-allele read fraction at X-specific sites (single copy = F1)
D  rDNA (ITS1 / ITS2) copy types
E  plastome differences (orientation-corrected) and the inferred crosses
Inputs in data/ ; outputs Figure4.pdf/.png and Table_Fig4_summary.tsv
"""
import os, re
import numpy as np
import matplotlib
matplotlib.use("Agg")
import matplotlib.pyplot as plt
from matplotlib.patches import FancyBboxPatch

D = os.path.join(os.path.dirname(os.path.abspath(__file__)), "data")
OUT = os.path.dirname(os.path.abspath(__file__))
INK, MUTED, GRID = "#222222", "#6b6b6b", "#e6e6e3"
C_TUB, C_X, C_M = "#2a78d6", "#eb6834", "#1baf7a"           # ancestry/type colours (validated set)
C_BAH, C_UMB, C_VEN = "#222222", "#eb6834", "#a8a8a3"        # accessions (bah dark, Umbj orange, ven grey)
plt.rcParams.update({"font.family": "DejaVu Sans", "font.size": 7.5, "axes.edgecolor": MUTED,
                     "axes.linewidth": 0.6, "xtick.color": INK, "ytick.color": INK,
                     "axes.labelcolor": INK, "pdf.fonttype": 42})
IT = lambda s: r"$\it{" + s.replace(" ", r"\ ") + "}$"

# ---------- data
W = [l.rstrip("\n").split("\t") for l in open(os.path.join(D, "windows.tsv"))][1:]
W = [w for w in W if w[3] != "nan" and int(w[2]) >= 500]
chrom_order = sorted({w[0] for w in W}, key=lambda c: int(re.sub(r"\D", "", c)))
W.sort(key=lambda w: (chrom_order.index(w[0]), int(w[1])))
fb = np.array([float(w[3]) for w in W]); fu = np.array([float(w[4]) for w in W])
nsite = np.array([int(w[2]) for w in W])

ss = open(os.path.join(D, "site_spectrum.txt")).read().splitlines()
spec, hist = {}, {}
for l in ss:
    t = l.split("\t")
    if len(t) == 8 and t[0] in ("bahiensis", "spondias_sp", "venulosa"):
        spec[t[0]] = dict(sites=int(t[1]), tub=int(t[2]), het=int(t[3]), homB=int(t[4]),
                          rate=float(t[5]), exp=float(t[6]))
    m = re.match(r"^(bahiensis|spondias_sp|venulosa)\s+([\d ]+)$", l)
    if m: hist[m.group(1)] = np.array(list(map(int, m.group(2).split())))

its = {}
for l in list(open(os.path.join(D, "its_type_counts.tsv")))[1:]:
    acc, reg, typ, n, _ = l.split("\t")
    if typ in ("T", "X", "M"): its.setdefault((acc, reg), {})[typ] = int(n)

# ---------- figure
fig = plt.figure(figsize=(7.2, 8.6))
gs = fig.add_gridspec(3, 2, height_ratios=[1.0, 1.0, 1.05], hspace=0.55, wspace=0.32,
                      left=0.13, right=0.98, top=0.95, bottom=0.05)

# A  windows along the genome
axA = fig.add_subplot(gs[0, :])
x = np.arange(len(W)); starts = {}
for i, w in enumerate(W): starts.setdefault(w[0], [i, i]); starts[w[0]][1] = i
for k, c in enumerate(chrom_order):
    a0, a1 = starts[c]
    if k % 2 == 0: axA.axvspan(a0 - 0.5, a1 + 0.5, color="#f3f3f1", lw=0, zorder=0)
    axA.text((a0 + a1) / 2, -0.035, c.replace("chr", ""), ha="center", va="top", fontsize=6.5, color=MUTED)
axA.axhspan(-0.02, 0.05, color=C_TUB, alpha=0.10, lw=0, zorder=0)
axA.text(len(W) - 0.5, 0.012, "tub/tub windows expected here in any backcross (none observed)",
         ha="right", va="bottom", fontsize=6.3, color=C_TUB)
axA.plot(x, fb, "o", ms=3.6, color=C_BAH, mec="white", mew=0.4, label=IT("S. bahiensis"), zorder=3)
axA.plot(x, fu, "o", ms=3.6, mfc="none", mec=C_UMB, mew=0.9, label="Umbucajazinho", zorder=4)
axA.set_xlim(-1, len(W)); axA.set_ylim(-0.02, 0.6); axA.set_xticks([])
axA.set_ylabel(IT("venulosa") + "-allele read fraction")
axA.yaxis.grid(True, color=GRID, lw=0.6); axA.set_axisbelow(True)
for s in ("top", "right", "bottom"): axA.spines[s].set_visible(False)
axA.text(0.5, -0.20, "Chromosome (2-Mb windows)", transform=axA.transAxes, ha="center", color=INK)
r = np.corrcoef(fb, fu)[0, 1]
axA.legend(loc="upper left", ncol=2, frameon=False, fontsize=7, handletextpad=0.3)
axA.text(0.99, 0.97, f"mean {np.average(fb, weights=nsite):.3f} vs {np.average(fu, weights=nsite):.3f};  "
         f"r = {r:.2f};  {len(W)} windows, {nsite.sum():,} " + IT("venulosa") + "-specific sites",
         transform=axA.transAxes, ha="right", va="top", fontsize=6.5, color=MUTED)

# B  distribution of window values vs backcross expectation
axB = fig.add_subplot(gs[1, 0])
bins = np.linspace(0, 0.8, 33)
mean, sd = fb.mean(), fb.std()
rng = np.random.default_rng(3)
bc = np.where(rng.random(20000) < 0.5, rng.normal(0, 0.02, 20000), rng.normal(2 * mean, sd * 1.4, 20000))
hb, _ = np.histogram(fb, bins); hu, _ = np.histogram(fu, bins); hbc, _ = np.histogram(bc, bins)
ctr = (bins[:-1] + bins[1:]) / 2; wd = bins[1] - bins[0]
axB.bar(ctr - wd * 0.22, hb / hb.sum(), width=wd * 0.42, color=C_BAH, label=IT("S. bahiensis"))
axB.bar(ctr + wd * 0.22, hu / hu.sum(), width=wd * 0.42, color=C_UMB, label="Umbucajazinho")
axB.step(bins[:-1], hbc / hbc.sum(), where="post", color=C_TUB, lw=1.2, ls="--",
         label="expected, backcross\n" + IT("tub") + r" $\times$ F1")
axB.set_xlabel(IT("venulosa") + "-allele read fraction per window"); axB.set_ylabel("Fraction of windows")
axB.legend(frameon=False, fontsize=6.5, loc="upper right")
axB.yaxis.grid(True, color=GRID, lw=0.6); axB.set_axisbelow(True)
for s in ("top", "right"): axB.spines[s].set_visible(False)

# C  per-site spectrum
axC = fig.add_subplot(gs[1, 1])
hx = np.arange(11) / 10                       # bins centred on 0, 0.1, ..., 1 (0.5 = one copy)
for acc, col, lab, lw in (("venulosa", C_VEN, "acc. 'venulosa'", 2.2), ("bahiensis", C_BAH, IT("S. bahiensis"), 1.4),
                          ("spondias_sp", C_UMB, "Umbucajazinho", 1.4)):
    v = hist[acc]; h = np.array([v[0]] + [v[2*k-1] + v[2*k] for k in range(1, 10)] + [v[19]], float)
    h = h / h.sum()
    axC.plot(hx, h, color=col, lw=lw, label=lab, drawstyle="steps-mid")
axC.axvline(0.5, color=MUTED, lw=0.6, ls=":"); axC.set_ylim(0, 0.40); axC.set_xlim(-0.02, 1.02)
axC.set_xlabel(IT("venulosa") + "-allele read fraction per site\n(sites carrying the allele, depth 8-40)")
axC.set_ylabel("Fraction of sites")
axC.yaxis.grid(True, color=GRID, lw=0.6); axC.set_axisbelow(True)
for s in ("top", "right"): axC.spines[s].set_visible(False)
axC.legend(frameon=False, fontsize=6.5, loc="upper left")
txt = "homozygous " + IT("venulosa") + " sites,\nobs. / exp. if all het\n"
for acc, lab in (("bahiensis", IT("S. bahiensis")), ("spondias_sp", "Umbucajazinho")):
    txt += f"{lab}: {100*spec[acc]['rate']:.2f} / {100*spec[acc]['exp']:.2f}%\n"
txt += "older hybrid lineage: ~18%"
axC.text(0.99, 0.98, txt, transform=axC.transAxes, ha="right", va="top", fontsize=5.8, color=INK,
         bbox=dict(boxstyle="round,pad=0.3", fc="white", ec=GRID))

# D  ITS copy types
axD = fig.add_subplot(gs[2, 0])
accs = [("tuberosa", "S. tuberosa"), ("spondias_sp", "Umbucajazinho"), ("bahiensis", "S. bahiensis"),
        ("venulosa", "acc. 'venulosa'"), ("mombin", "S. mombin")]
y = 0; yt, yl = [], []
for acc, lab in accs:
    for reg in ("ITS1", "ITS2"):
        c = its.get((acc, reg), {}); n = sum(c.values())
        left = 0
        for typ, col in (("T", C_TUB), ("X", C_X), ("M", C_M)):
            v = c.get(typ, 0) / n
            if v > 0:
                axD.barh(y, v, left=left, height=0.78, color=col, edgecolor="white", lw=1.0)
                if v > 0.12: axD.text(left + v / 2, y, f"{100*v:.0f}", ha="center", va="center",
                                      fontsize=5.8, color="white")
            left += v
        axD.text(1.01, y, reg, va="center", fontsize=5.8, color=MUTED)
        y += 1
    yt.append(y - 1.5); yl.append(lab if lab in ("Umbucajazinho", "acc. 'venulosa'") else IT(lab)); y += 0.5
axD.set_yticks(yt); axD.set_yticklabels(yl); axD.invert_yaxis()
axD.set_xlim(0, 1); axD.set_xlabel("Proportion of rDNA copies (reads)", labelpad=1)
for s in ("top", "right", "left"): axD.spines[s].set_visible(False)
axD.tick_params(axis="y", length=0)
from matplotlib.patches import Patch
axD.legend([Patch(color=C_TUB), Patch(color=C_X), Patch(color=C_M)],
           [IT("tuberosa") + " type (T)", IT("venulosa") + " type (V)", IT("mombin") + " type (M)"],
           frameon=False, fontsize=6.2, ncol=3, loc="upper center", bbox_to_anchor=(0.45, -0.13),
           handlelength=1.0, columnspacing=0.8)

# E  plastomes + crosses
axE = fig.add_subplot(gs[2, 1]); axE.axis("off"); axE.set_xlim(0, 1); axE.set_ylim(0, 1)
names = ["S. tuberosa", "Umbucajazinho", "S. bahiensis"]
M = np.array([[0, 0, 381], [0, 0, 381], [381, 381, 0]])
x0, y0, cs = 0.30, 0.93, 0.15
for i, nm in enumerate(names):
    axE.text(x0 - 0.02, y0 - (i + 0.5) * cs * 0.75, nm if nm == "Umbucajazinho" else IT(nm),
             ha="right", va="center", fontsize=6.5)
    axE.text(x0 + (i + 0.5) * cs, y0 + 0.02, ["tub", "Umbj", "bah"][i], ha="center", va="bottom", fontsize=6.5)
    for j in range(3):
        v = M[i, j]
        axE.add_patch(plt.Rectangle((x0 + j * cs, y0 - (i + 1) * cs * 0.75), cs - 0.006, cs * 0.75 - 0.006,
                                    color="#d9d9d6" if v else "#f3f3f1", lw=0))
        axE.text(x0 + (j + 0.5) * cs, y0 - (i + 0.5) * cs * 0.75, str(v), ha="center", va="center",
                 fontsize=7, color=INK, weight="bold" if v else "normal")
axE.text(x0 + 3 * cs + 0.02, y0 - 1.1 * cs * 0.75, "SNPs between\nplastomes\n(re-assembled;\n= GenBank\nKU756562 /\nKU756561)",
         fontsize=5.6, color=MUTED, va="center")
# crosses
yb = 0.36
for xc, mom, dad, child, pl in ((0.25, "S. tuberosa", "S. venulosa", "Umbucajazinho", "tuberosa"),
                                (0.75, "S. venulosa", "S. tuberosa", "S. bahiensis", "venulosa")):
    fmt = lambda n: n if n in ("Umbucajazinho",) else IT(n)
    col = C_TUB if mom != "S. venulosa" else C_X
    axE.text(xc, yb + 0.12, fmt(mom) + " ♀", ha="center", va="center", fontsize=6.8, color=INK,
             bbox=dict(boxstyle="round,pad=0.35", fc="white", ec=col, lw=1.2))
    axE.text(xc, yb + 0.03, "×  " + fmt(dad) + " ♂", ha="center", va="center", fontsize=6.8)
    axE.annotate("", xy=(xc, yb - 0.08), xytext=(xc, yb - 0.02),
                 arrowprops=dict(arrowstyle="-|>", color=MUTED, lw=0.8))
    axE.text(xc, yb - 0.13, fmt(child), ha="center", va="center", fontsize=7.2, weight="bold")
    axE.text(xc, yb - 0.21, "F1 · plastome of " + IT("S. " + pl),
             ha="center", va="center", fontsize=6.0, color=MUTED)
axE.text(0.5, 0.0, "Reciprocal F1: same nuclear composition (A-D),\ndifferent maternal lineages (plastome)",
         ha="center", fontsize=6.0, color=INK)

for ax, lab, ttl in ((axA, "A", IT("S. venulosa") + " ancestry along the genome"), (axB, "B", "No tub/tub segments"),
                     (axC, "C", "One " + IT("S. venulosa") + " copy per site"), (axD, "D", "rDNA copy types"),
                     (axE, "E", "Plastomes and inferred crosses")):
    bb = ax.get_position()
    fig.text(bb.x0 - 0.065 if lab != "E" else bb.x0 - 0.01, bb.y1 + 0.012, lab, fontsize=10, weight="bold", color=INK)
    fig.text(bb.x0 - 0.035 if lab != "E" else bb.x0 + 0.02, bb.y1 + 0.013, ttl, fontsize=8, color=INK)

fig.savefig(os.path.join(OUT, "Figure4.pdf")); fig.savefig(os.path.join(OUT, "Figure4.png"), dpi=300)

# ---------- summary table
rows = [("Measure", "S. tuberosa", "S. bahiensis", "Umbucajazinho", "acc. venulosa (S. venulosa x S. mombin)", "Expected F1 tub x ven", "Expected tub x bahiensis")]
rows.append(("S. venulosa-allele read fraction, 2-Mb windows (mean)", "0 (by definition)", f"{np.average(fb, weights=nsite):.3f}",
             f"{np.average(fu, weights=nsite):.3f}", "-", "uniform, no 0 windows", "half of S. bahiensis, ~75% windows at 0"))
rows.append(("Windows with no S. venulosa allele (tub/tub)", "-", "0 / 144", "0 / 144", "-", "0", "~75%"))
for acc, col in (("bahiensis", 2), ("spondias_sp", 3), ("venulosa", 4)): pass
def sp(a): s = spec[a]; return f"{100*s['rate']:.2f}% (exp. {100*s['exp']:.2f}%)"
rows.append(("Homozygous venulosa among carrying sites", "-", sp("bahiensis"), sp("spondias_sp"), sp("venulosa"), "~error", "~error"))
for reg in ("ITS1", "ITS2"):
    def pr(a):
        c = its[(a, reg)]; n = sum(c.values()); return " : ".join(f"{t}{100*c.get(t,0)/n:.0f}" for t in ("T", "X", "M")).replace("X", "V")
    rows.append((f"{reg} copy types (T : V : M, %)", pr("tuberosa"), pr("bahiensis"), pr("spondias_sp"), pr("venulosa"),
                 "same in reciprocal F1s", "V halved relative to S. bahiensis"))
rows.append(("Plastome SNPs vs S. tuberosa", "0", "381 (= KU756561)", "0 (= KU756562)", "not assembled", "mother-dependent", "0"))
with open(os.path.join(OUT, "Table_Fig4_summary.tsv"), "w") as fh:
    for r in rows: fh.write("\t".join(r) + "\n")
print("done")

# ---------- trace_alleles rows (added to the summary table)
tr = open(os.path.join(D, "trace_alleles.txt")).read()
ex = dict(re.findall(r"^(\w+)\t\d+\t([\d.]+)$", tr.split("2. Paternal")[0], re.M))
def share(focal, other):
    blk = tr.split(f"Paternal-allele profile of {focal}")[1].split("\n\n")[0]
    return float(re.search(rf"^{other}\t\d+\t([\d.]+)", blk, re.M).group(1))
disc = re.search(r"discordant: ([\d.]+)\s+expected .*?: ([\d.]+)", tr)
extra = [
 ("Maternal exclusion vs S. tuberosa 2501", "-", f"{100*float(ex['bahiensis']):.2f}%", f"{100*float(ex['spondias_sp']):.2f}%",
  f"{100*float(ex['venulosa']):.2f}%", "~error (any tub parent)", "~error"),
 ("Paternal alleles shared with S. venulosa", "-", f"{share('bahiensis','venulosa'):.2f}", f"{share('spondias_sp','venulosa'):.2f}",
  "-", "high if father is S. venulosa", "-"),
 ("Paternal alleles shared with S. bahiensis / Umbucajazinho", "-", f"{share('bahiensis','spondias_sp'):.2f}", f"{share('spondias_sp','bahiensis'):.2f}",
  "-", "-", "-"),
 ("Discordance bah vs Umbj at non-2501 alleles", "-", f"{float(disc.group(1)):.3f} (clone exp. {float(disc.group(2)):.4f})", "", "-",
  "> clone (different parents)", "-"),
]
with open(os.path.join(OUT, "Table_Fig4_summary.tsv"), "a") as fh:
    for r in extra: fh.write("\t".join(r) + "\n")
```
