## Supplementary for "Recurrent first-generation hybridization explains cytonuclear discordance in *Spondias*(Anacardiaceae)": figure5.py

```
#!/usr/bin/env python3
"""Figure 5 - hybridization model and synthesis of evidence."""
import os
import matplotlib
matplotlib.use("Agg")
import matplotlib.pyplot as plt
from matplotlib.patches import FancyBboxPatch, Patch
from matplotlib.lines import Line2D

OUT = os.path.dirname(os.path.abspath(__file__))
INK, MUTED, GRID = "#222222", "#6b6b6b", "#e6e6e3"
C = {"tub": "#2a78d6", "X": "#eb6834", "mom": "#1baf7a", "pur": "#6250d6"}
plt.rcParams.update({"font.family": "DejaVu Sans", "font.size": 7.5, "pdf.fonttype": 42})
it = lambda s: r"$\it{" + s.replace(" ", r"\ ") + "}$"

fig = plt.figure(figsize=(7.2, 8.2))
ax = fig.add_axes([0.02, 0.51, 0.96, 0.47]); ax.axis("off"); ax.set_xlim(0, 10); ax.set_ylim(0, 6)

def node(x, y, text, col, sub=None, w=1.85, h=0.62, fill=None, ls="-"):
    ax.add_patch(FancyBboxPatch((x - w / 2, y - h / 2), w, h, boxstyle="round,pad=0.04,rounding_size=0.12",
                                fc=fill or "white", ec=col, lw=1.6, ls=ls))
    ax.text(x, y + (0.09 if sub else 0), text, ha="center", va="center", fontsize=7.6, color=INK, weight="bold")
    if sub: ax.text(x, y - 0.17, sub, ha="center", va="center", fontsize=5.9, color=MUTED)

def edge(x0, y0, x1, y1, col, maternal, fr=0.55):
    ax.annotate("", xy=(x1, y1), xytext=(x0, y0),
                arrowprops=dict(arrowstyle="-|>", color=col, lw=2.0 if maternal else 1.3,
                                ls="-" if maternal else (0, (4, 2.5)), shrinkA=2, shrinkB=2, mutation_scale=9))
    xm, ym = x0 + fr * (x1 - x0), y0 + fr * (y1 - y0)
    ax.text(xm, ym, "♀" if maternal else "♂", fontsize=8.5, color=col, ha="center", va="center",
            bbox=dict(fc="white", ec="none", pad=0.4))

# parental lineages (top)
yp = 5.1
P = {"pur": (1.1, it("S. purpurea"), None), "tub": (3.9, it("S. tuberosa"), ""),
     "X": (6.6, it("S. venulosa"), "identified via GenBank"), "mom": (9.0, it("S. mombin"), "lineage")}
for k, (x, t, s) in P.items():
    node(x, yp, t, C[k], s or None, fill="#fbfbfa")
ax.text(6.6, yp + 0.52, "non-introgressed parent not sampled", ha="center", fontsize=6, color=C["X"])

# hybrids (bottom)
yh = 2.25
H = {"sir": (1.2, "'Siriumbu'", "F1"), "umb": (3.7, "'Umbucajazinho'", "F1"),
     "bah": (6.2, it("S. bahiensis"), "F1"), "ven": (8.75, it("S. venulosa") + " × " + it("S. mombin"), "acc. 'venulosa' · F1 / recent")}
for k, (x, t, s) in H.items(): node(x, yh, t, MUTED, s, w=2.3 if k == "ven" else 2.15)

edge(1.1, yp - 0.33, 1.05, yh + 0.33, C["pur"], True);  edge(3.65, yp - 0.33, 1.6, yh + 0.33, C["tub"], False)
edge(3.85, yp - 0.33, 3.65, yh + 0.33, C["tub"], True); edge(6.35, yp - 0.33, 4.15, yh + 0.33, C["X"], False, 0.3)
edge(6.6, yp - 0.33, 6.35, yh + 0.33, C["X"], True);  edge(4.1, yp - 0.33, 5.85, yh + 0.33, C["tub"], False, 0.78)
edge(6.85, yp - 0.33, 8.5, yh + 0.33, C["X"], True);  edge(9.0, yp - 0.33, 9.05, yh + 0.33, C["mom"], False)

# reciprocal bracket
ax.annotate("", xy=(3.0, 0.72), xytext=(6.9, 0.72), arrowprops=dict(arrowstyle="<->", color=INK, lw=0.8))
ax.text(4.95, 0.5, "reciprocal F1 crosses: same nuclear composition, different plastomes", ha="center", va="top", fontsize=6.3, color=INK)
# per-hybrid key evidence
ev = {"sir": "IH 0.95 · δ highest\nplastome " + it("purpurea") + "-type",
      "umb": "no tub/tub windows · ETS 25% " + it("ven") + "\nplastome = 2501 (0 SNPs)",
      "bah": "no tub/tub windows · ETS 18% " + it("ven") + "\nplastome = GenBank " + it("venulosa") + " (48/51)",
      "ven": "ETS " + it("ven") + " 58 : " + it("mom") + " 40 · rDNA 62 : 38\nplastome = GenBank " + it("venulosa")}
for k, (x, _, _) in H.items():
    ax.text(x, yh - 0.62, ev[k], ha="center", va="top", fontsize=5.8, color=MUTED, linespacing=1.35)
ax.text(0.0, 5.95, "A", fontsize=11, weight="bold"); ax.text(0.3, 5.95, "Hybridization model", fontsize=8.5, weight="bold", va="baseline")
ax.legend([Line2D([], [], color=INK, lw=2), Line2D([], [], color=INK, lw=1.3, ls=(0, (4, 2.5)))],
          ["maternal parent (plastome donor)", "paternal parent"], frameon=False, fontsize=6.3,
          loc="lower left", bbox_to_anchor=(0.0, -0.02), ncol=2)

# ---------------- B evidence matrix
bx = fig.add_axes([0.02, 0.03, 0.96, 0.43]); bx.axis("off"); bx.set_xlim(0, 10); bx.set_ylim(0, 10.6)
bx.text(0.0, 10.25, "B", fontsize=11, weight="bold"); bx.text(0.3, 10.25, "Synthesis of the evidence", fontsize=8.5, weight="bold")
cols = ["'Siriumbu'\n" + it("pur") + " ♀ × " + it("tub"), "'Umbucajazinho'\n" + it("tub") + " ♀ × " + it("ven"),
        it("S. bahiensis") + "\n" + it("ven") + " ♀ × " + it("tub"), "acc. 'venulosa'\n" + it("ven") + " ♀ × " + it("mom")]
rows = [
 ("Nuclear distances, δ / triplets (Fig. 1, S2)", ["best pair " + it("tub") + "×" + it("pur"), "best " + it("tub") + "×" + it("ven"), "best " + it("tub") + "×" + it("ven"), "best Umbj×" + it("mom")], [2, 1, 2, 1]),
 ("Repeat mixture (Fig. 2)", ["gain 0.87 (bah×pur)", "≈ S. bahiensis", "gain 0.13", "gain 0.29 (Umbj×mom)"], [2, 1, 1, 2]),
 ("Satellites (Fig. 2B)", [it("tub") + " + " + it("pur") + " groups", it("tub") + " group only", it("tub") + " group only", it("tub") + " + " + it("mom") + " groups"], [2, 1, 1, 2]),
 ("Heterozygosity /kb (Fig. 3)", ["16.6", "13.3", "13.4", "20.5"], [2, 2, 2, 2]),
 ("Interclass heterozygosity (Fig. S3)", ["0.95", "0.74*", "0.74*", "0.89*"], [2, 1, 1, 2]),
 ("D statistics (Fig. S4)", ["+0.96 / +0.95", "+0.71 with ven", "+0.71 with ven", "+0.80 with tub group"], [2, 2, 2, 2]),
 ("S. venulosa-specific sites (Fig. 4A–C)", ["–", "one copy, all windows · F1", "one copy, all windows · F1", "–"], [0, 2, 2, 0]),
 ("rDNA ITS types (Fig. 4D)", ["T 88 : M 12†", "T 69 : V 31", "T 74 : V 26", "V 62 : M 38"], [1, 2, 2, 2]),
 ("nrDNA ETS vs GenBank (Fig. S9)", [it("tub") + " 85 : " + it("pur") + " 14", it("tub") + " 75 : " + it("ven") + " 25", it("tub") + " 82 : " + it("ven") + " 18", it("ven") + " 58 : " + it("mom") + " 40"], [2, 2, 2, 2]),
 ("Plastome / psbA-trnH (Fig. 1A, 4E, S9)", [it("purpurea") + "-type", it("tuberosa") + " (= 2501)", it("venulosa") + " (48/51 GenBank)", it("venulosa") + " (48/51 GenBank)"], [2, 2, 2, 2]),
 ("Paternal-allele profile (Table S9)", ["–", "78% in " + it("ven") + " vs 41%", "78% in " + it("ven") + " vs 41%", "–"], [0, 2, 2, 0]),
]
x0, cw, top, rh = 3.05, 1.73, 9.3, 0.72
fillc = {2: "#dbe9f8", 1: "#f1f6fc", 0: "white"}
for j, c in enumerate(cols):
    bx.text(x0 + (j + 0.5) * cw, top + 0.15, c, ha="center", va="bottom", fontsize=6.4, weight="bold", linespacing=1.3)
for i, (lab, cells, lev) in enumerate(rows):
    y = top - (i + 1) * rh
    bx.text(0.0, y + rh / 2, lab, va="center", fontsize=6.3)
    for j, (t, l) in enumerate(zip(cells, lev)):
        bx.add_patch(plt.Rectangle((x0 + j * cw + 0.03, y + 0.04), cw - 0.06, rh - 0.08, fc=fillc[l], ec=GRID, lw=0.5))
        bx.text(x0 + (j + 0.5) * cw, y + rh / 2, t, ha="center", va="center", fontsize=5.9)
yb = top - (len(rows) + 1) * rh
bx.legend([Patch(fc=fillc[2], ec=GRID), Patch(fc=fillc[1], ec=GRID)], ["supports the cross directly", "consistent / indirect"],
          frameon=False, fontsize=6.2, loc="upper left", bbox_to_anchor=(0.0, (yb + 0.1) / 10.6), ncol=2)
bx.text(0.0, yb - 0.55, "* below 1 because the parents are represented by proxies (for S. bahiensis and 'Umbucajazinho', the hybrid S. venulosa accession;\n   for acc. 'venulosa', 'Umbucajazinho').   † S. purpurea ITS type not in the reference.   T, V, M: S. tuberosa, S. venulosa, S. mombin rDNA types.",
        ha="left", va="top", fontsize=5.6, color=MUTED)
fig.savefig(os.path.join(OUT, "Figure5.pdf")); fig.savefig(os.path.join(OUT, "Figure5.png"), dpi=300)
print("ok")
```
