## Supplementary for "Recurrent first-generation hybridization explains cytonuclear discordance in *Spondias*(Anacardiaceae)": genbank_s9.py

```
#!/usr/bin/env python3
"""Fig. S9 and Table S13: our accessions compared with GenBank sequences of other authors
(psbA-trnH, rps16, nrDNA ETS; mostly Machado et al. 2015 and later)."""
import os, csv, collections
import numpy as np
import matplotlib
matplotlib.use("Agg")
import matplotlib.pyplot as plt
from matplotlib.patches import Patch

B = os.path.dirname(os.path.abspath(__file__)); G = os.path.join(B, "data", "genbank")
INK, MUTED, GRID = "#222222", "#6b6b6b", "#e6e6e3"
plt.rcParams.update({"font.family": "DejaVu Sans", "font.size": 7.5, "pdf.fonttype": 42, "axes.edgecolor": MUTED,
                     "axes.titlesize": 8.5, "axes.titleweight": "bold", "axes.titlelocation": "left"})
ORDER = ["tuberosa", "spondias_sp", "bahiensis", "venulosa", "mombin", "siriumbu", "purpurea", "umbuguela", "dulcis", "mirin"]
NAME = {"tuberosa": "S. tuberosa", "spondias_sp": "'Umbucajazinho'", "bahiensis": "S. bahiensis",
        "venulosa": "S. venulosa × S. mombin\n(acc. 'venulosa')", "mombin": "S. mombin", "siriumbu": "'Siriumbu'",
        "purpurea": "S. purpurea", "umbuguela": "S. purpurea 'Umbuguela'", "dulcis": "S. dulcis", "mirin": "S. dulcis 'Mirin'"}
def it(n):
    out = []
    for line in n.split("\n"):
        out.append(" ".join(w if (w.startswith("'") or w.startswith("(") or w in ("×", "acc.")) else r"$\it{" + w + "}$" for w in line.split(" ")))
    return "\n".join(out)

# ETS read classes
CLASS = {"Spondias_venulosa": "ven", "Spondias_macrocarpa|Spondias_venulosa": "ven",
         "Spondias_mombin": "mom", "Spondias_mombin|Spondias_purpurea": "mom",
         "Spondias_purpurea": "pur", "Spondias_purpurea|Spondias_venulosa": "pur",
         "Spondias_dulcis": "dul", "Spondias_dulcis|Spondias_malayana": "dul", "Spondias_malayana": "dul",
         "Spondias_malayana|Spondias_pinnata": "dul", "ambiguous": "tub"}
LAB = {"tub": "unresolved / S. tuberosa type", "ven": "S. venulosa type", "mom": "S. mombin type",
       "pur": "S. purpurea type", "dul": "S. dulcis type", "oth": "other"}
COL = {"tub": "#2a78d6", "ven": "#eb6834", "mom": "#1baf7a", "pur": "#6250d6", "dul": "#9a9a96", "oth": "#e6e6e3"}
ets = collections.defaultdict(collections.Counter)
for r in csv.DictReader(open(os.path.join(G, "read_assignment.tsv")), delimiter="\t"):
    if r["locus"] == "ETS": ets[r["accession"]][CLASS.get(r["GenBank_species"], "oth")] += int(r["reads"])
# psbA-trnH consensus: records within 1 difference per GenBank species
SP = ["Spondias_tuberosa", "Spondias_venulosa", "Spondias_bahiensis", "Spondias_mombin", "Spondias_purpurea", "Spondias_dulcis"]
ps = {}; ets_cons = {}
for r in csv.DictReader(open(os.path.join(G, "consensus_best_hits.tsv")), delimiter="\t"):
    a, b = r["records_within_1_difference"].split("/")
    if r["locus"] == "psbA-trnH": ps[(r["accession"], r["GenBank_species"])] = (int(a), int(b), float(r["identity"]))
    if r["locus"] == "ETS": ets_cons[(r["accession"], r["GenBank_species"])] = (int(a), int(b), float(r["identity"]))

fig, (a, b) = plt.subplots(1, 2, figsize=(7.2, 4.2), gridspec_kw=dict(width_ratios=[1.2, 1], wspace=0.12))
y = np.arange(len(ORDER))
for i, acc in enumerate(ORDER):
    c = ets[acc]; tot = sum(c.values()); left = 0
    for k in ("tub", "ven", "mom", "pur", "dul", "oth"):
        v = c.get(k, 0) / tot
        if v:
            a.barh(i, v, left=left, height=0.7, color=COL[k], edgecolor="white", lw=0.8)
            if v >= 0.1: a.text(left + v / 2, i, f"{100*v:.0f}", ha="center", va="center", fontsize=5.8,
                                color="white" if k != "dul" else INK)
        left += v
    a.text(0.995, i - 0.42, f"n = {tot:,}", va="bottom", ha="right", fontsize=5.2, color=MUTED)
a.set_yticks(y); a.set_yticklabels([it(NAME[s]) for s in ORDER], fontsize=6.3); a.invert_yaxis()
a.set_xlim(0, 1); a.set_xlabel("Proportion of ETS reads"); a.tick_params(axis="y", length=0)
for s in ("top", "right", "left"): a.spines[s].set_visible(False)
a.set_title("A  nrDNA ETS copy types (reads vs GenBank)")
a.legend([Patch(color=COL[k]) for k in ("tub", "ven", "mom", "pur", "dul")], [LAB[k] for k in ("tub", "ven", "mom", "pur", "dul")],
         frameon=False, fontsize=5.8, ncol=3, loc="upper center", bbox_to_anchor=(0.45, -0.1), handlelength=1)
M = np.array([[ps.get((acc, sp), (0, 0, np.nan))[2] for sp in SP] for acc in ORDER])
im = b.imshow(M, cmap="Oranges", vmin=0.96, vmax=1.0, aspect="auto")
for i, acc in enumerate(ORDER):
    for j, sp in enumerate(SP):
        k, n, idt = ps.get((acc, sp), (0, 0, np.nan))
        t = f"{100*idt:.1f}" + (f"\n{k}/{n}" if k else "")
        b.text(j, i, t, ha="center", va="center", fontsize=5.2, linespacing=1.0,
               color="white" if idt > 0.99 else INK, weight="bold" if k else "normal")
cb = fig.colorbar(im, ax=b, fraction=0.05, pad=0.02); cb.set_label("identity of consensus to best record", fontsize=5.8); cb.ax.tick_params(labelsize=5.5)
b.set_xticks(range(len(SP))); b.set_xticklabels([it(s.replace("Spondias_", "S. ")) for s in SP], rotation=40, ha="right", fontsize=6.2)
b.set_yticks(y); b.set_yticklabels([]); b.tick_params(length=0)
for s in b.spines.values(): s.set_visible(False)
b.set_title("B  Plastid psbA-trnH identity (%)")
fig.subplots_adjust(left=0.2, right=0.9, top=0.92, bottom=0.22)
fig.savefig(os.path.join(B, "figs", "FigS9_GenBank_comparison.pdf")); fig.savefig(os.path.join(B, "figs", "FigS9_GenBank_comparison.png"), dpi=300)

# Table S13 rows
rows = []
for acc in ORDER:
    c = ets[acc]; tot = sum(c.values())
    best = max(SP, key=lambda sp: (ps.get((acc, sp), (0, 1, 0))[0] / max(ps.get((acc, sp), (0, 1, 0))[1], 1), ps.get((acc, sp), (0, 1, 0))[2]))
    k, n, idt = ps[(acc, best)]
    eb = max(ets_cons and [sp for (aa, sp) in ets_cons if aa == acc], key=lambda sp: (ets_cons[(acc, sp)][2], ets_cons[(acc, sp)][0] / max(ets_cons[(acc, sp)][1], 1)))
    ek, en, eidt = ets_cons[(acc, eb)]
    rows.append([acc, NAME[acc].replace("\n", " "), best.replace("Spondias_", "S. "), f"{idt:.4f}", f"{k}/{n}",
                 eb.replace("Spondias_", "S. "), f"{eidt:.4f}", f"{ek}/{en}", tot] + [round(c.get(x, 0) / tot, 3) for x in ("tub", "ven", "mom", "pur", "dul", "oth")])
with open(os.path.join(G, "table_S13.tsv"), "w") as f:
    f.write("\t".join(["Sample ID", "Accession", "psbA-trnH best GenBank species", "identity", "records ≤1 diff",
                       "ETS consensus best species", "identity", "records ≤1 diff", "ETS reads classified",
                       "unresolved/S. tuberosa type", "S. venulosa type", "S. mombin type", "S. purpurea type", "S. dulcis type", "other"]) + "\n")
    for r in rows: f.write("\t".join(map(str, r)) + "\n")
for r in rows: print(r[:3], r[4], r[9:15])
```
