## Supplementary for "Recurrent first-generation hybridization explains cytonuclear discordance in *Spondias*(Anacardiaceae)": supp_figs.py

```
#!/usr/bin/env python3
"""Supplementary figures S1-S8 (PDF + PNG) from data/ and sim/."""
import os, re, csv, glob, math
import numpy as np
import matplotlib
matplotlib.use("Agg")
import matplotlib.pyplot as plt
from matplotlib.patches import Patch

B = os.path.dirname(os.path.abspath(__file__)); D = os.path.join(B, "data"); F = os.path.join(B, "figs")
SIM = os.path.join(B, "sim")
INK, MUTED, GRID, LIGHT = "#222222", "#6b6b6b", "#e6e6e3", "#c9c9c4"
C1, C2, C3, RED = "#2a78d6", "#eb6834", "#1baf7a", "#e34948"
plt.rcParams.update({"font.family": "DejaVu Sans", "font.size": 7.5, "axes.edgecolor": MUTED,
                     "axes.linewidth": 0.6, "xtick.color": INK, "ytick.color": INK, "axes.labelcolor": INK,
                     "pdf.fonttype": 42, "axes.titlesize": 8.5, "axes.titleweight": "bold",
                     "axes.titlelocation": "left"})
NAME = {"tuberosa": "S. tuberosa", "spondias_sp": "'Umbucajazinho'", "bahiensis": "S. bahiensis",
        "venulosa": "acc. 'venulosa'", "mombin": "S. mombin", "cera": "'Siriumbu'", "purpurea": "S. purpurea",
        "umbuguela": "S. purpurea 'Umbuguela'", "dulcis": "S. dulcis", "mirin": "S. dulcis 'Mirin'"}
ORDER = ["tuberosa", "spondias_sp", "bahiensis", "venulosa", "mombin", "cera", "purpurea", "umbuguela", "dulcis", "mirin"]
def it(n):   # italics for Latin parts
    out = []
    for w in n.split(" "):
        out.append(w if (w.startswith("'") or w in ("acc.", "×", "(control)")) else r"$\it{" + w + "}$")
    return " ".join(out)
def clean(ax, keep=("left", "bottom")):
    for s in ("top", "right", "left", "bottom"):
        if s not in keep: ax.spines[s].set_visible(False)
def save(fig, name):
    fig.savefig(os.path.join(F, name + ".pdf")); fig.savefig(os.path.join(F, name + ".png"), dpi=300); plt.close(fig)
def tsv(p): return list(csv.DictReader(open(os.path.join(D, p)), delimiter="\t"))

# ---------------- S1 data quality
m = {r["Sample"]: r for r in tsv("mapping_summary.tsv")}
fig, axs = plt.subplots(1, 4, figsize=(7.2, 3.0), sharey=True)
y = np.arange(len(ORDER))
specs = [("Reads_in", 1e6, "Reads (millions)", None), ("Mapped_pct", 1, "Reads mapped (%)", "MAPQ20_pct"),
         ("Duplicate_pct", 1, "Duplicates (%)", None), ("Mean_depth_MAPQ20", 1, "Mean depth (MAPQ ≥ 20)", None)]
for ax, (k, sc, lab, k2) in zip(axs, specs):
    v = np.array([float(m[s][k]) / sc for s in ORDER])
    ax.hlines(y, 0, v, color=LIGHT, lw=1.2); ax.plot(v, y, "o", ms=4.2, color=C1, mec="white", mew=0.6,
                                                    label="mapped" if k2 else None)
    if k2:
        v2 = np.array([float(m[s][k2]) for s in ORDER])
        ax.plot(v2, y, "o", ms=5, mfc="white", mec=C2, mew=1.2, label="MAPQ ≥ 20")
        ax.legend(frameon=False, fontsize=6.3, loc="lower left", bbox_to_anchor=(0, 1.0), ncol=2,
                  handletextpad=0.2, columnspacing=0.6)
    for yi, vi in zip(y, v): ax.text(vi, yi - 0.28, f"{vi:.1f}", fontsize=5.6, color=MUTED, ha="center", va="bottom")
    ax.set_xlabel(lab); ax.xaxis.grid(True, color=GRID, lw=0.6); ax.set_axisbelow(True); clean(ax, ("bottom",))
    ax.set_xlim(0, max(v.max(), (v2.max() if k2 else 0)) * 1.15); ax.tick_params(axis="y", length=0)
axs[0].set_yticks(y); axs[0].set_yticklabels([it(NAME[s]) for s in ORDER]); axs[0].invert_yaxis()
fig.tight_layout(); save(fig, "FigS1_data_quality")

# ---------------- S2 delta scores + triplet test
ds = {r["taxon"]: float(r["delta"]) for r in tsv("skmer_delta_scores.tsv")}
dv = {r["taxon"]: float(r["delta"]) for r in tsv("vcf2dis_delta_scores.tsv")}
tax = sorted(ds, key=lambda t: -ds[t])
fig, a = plt.subplots(figsize=(4.6, 3.1))
yy = np.arange(len(tax))
a.barh(yy - 0.2, [ds[t] for t in tax], height=0.38, color=C1, label="Skmer distances")
a.barh(yy + 0.2, [dv[t] for t in tax], height=0.38, color=C2, label="SNP distances (VCF2Dis)")
qn = lambda t: it(t if t.startswith("S.") else "'" + t + "'")
a.set_yticks(yy); a.set_yticklabels([qn(t) for t in tax]); a.invert_yaxis(); a.set_xlabel("Holland δ score")
a.legend(frameon=False, fontsize=6.3, loc="lower left", bbox_to_anchor=(0, 1.0), ncol=2)
a.xaxis.grid(True, color=GRID, lw=0.6); a.set_axisbelow(True)
clean(a, ("bottom",)); a.tick_params(axis="y", length=0)
fig.tight_layout(); save(fig, "FigS2_distance_tests")

# ---------------- S3 triangle plots
rows = tsv("diagnostic_trios.tsv")
PROP = {"venulosa": ("tuberosa", "mombin"), "bahiensis": ("tuberosa", "venulosa"),
        "spondias_sp": ("tuberosa", "bahiensis"), "cera": ("tuberosa", "purpurea")}
FOC = ["cera", "venulosa", "bahiensis", "spondias_sp", "umbuguela", "purpurea", "mombin", "tuberosa"]
fig, axes = plt.subplots(2, 4, figsize=(7.2, 4.4), sharex=True, sharey=True)
for ax, f in zip(axes.flat, FOC):
    sub = [r for r in rows if r["focal"] == f and int(r["n_diagnostic"]) >= 1000]
    ax.plot([0, 0.5, 1, 0], [0, 1, 0, 0], color="#bdbdb8", lw=0.8, zorder=0)
    for x, yv, lab in [(0.5, 1, "F1"), (0.5, 0.5, "F2"), (0.25, 0.5, "BC"), (0.75, 0.5, "BC")]:
        ax.plot(x, yv, "+", color="#9a9a96", ms=5, zorder=1); ax.text(x, yv + 0.045, lab, ha="center", fontsize=5.8, color=MUTED)
    for r in sub: ax.plot(float(r["hybrid_index_B"]), float(r["interclass_het"]), "o", ms=2.6, color=LIGHT, zorder=2)
    bst = max(sub, key=lambda r: float(r["interclass_het"]))
    ax.errorbar(float(bst["hybrid_index_B"]), float(bst["interclass_het"]), xerr=2 * float(bst["HI_se"]),
                yerr=2 * float(bst["het_se"]), fmt="o", ms=5, color=C1, mec="white", zorder=4)
    lab = NAME[bst["parent_A"]].replace("S. purpurea 'Umbuguela'", "'Umbuguela'") + " ×\n" + \
          NAME[bst["parent_B"]].replace("S. purpurea 'Umbuguela'", "'Umbuguela'")
    ax.text(0.03, 0.97, "best: " + lab, transform=ax.transAxes, fontsize=5.6, va="top", color=C1)
    if f in PROP:
        pr = next((r for r in sub if {r["parent_A"], r["parent_B"]} == set(PROP[f])), None)
        if pr: ax.plot(float(pr["hybrid_index_B"]), float(pr["interclass_het"]), "o", ms=7.5, mfc="none",
                       mec=RED, mew=1.2, zorder=5)
    t = it(NAME[f].replace("S. purpurea 'Umbuguela'", "'Umbuguela'")) + (" (control)" if f in ("umbuguela", "purpurea", "mombin", "tuberosa") else "")
    ax.set_title(t, fontsize=7.5, fontweight="normal")
    ax.set_xlim(-0.03, 1.03); ax.set_ylim(-0.03, 1.1); clean(ax)
for ax in axes[-1]: ax.set_xlabel("Hybrid index")
for ax in axes[:, 0]: ax.set_ylabel("Interclass heterozygosity")
h = [plt.Line2D([], [], ls="", marker="o", ms=3, color=LIGHT), plt.Line2D([], [], ls="", marker="o", ms=5, color=C1),
     plt.Line2D([], [], ls="", marker="o", ms=7, mfc="none", mec=RED)]
fig.legend(h, ["all tested pairs of sampled taxa", "pair with highest interclass heterozygosity (±2 SE)",
               "pair proposed in the original manuscript"], frameon=False, ncol=3, fontsize=6.3, loc="lower center")
fig.tight_layout(rect=(0, 0.05, 1, 1)); save(fig, "FigS3_triangle_plots")

# ---------------- S4 D statistics
dt = tsv("D_tests.tsv")
def lab(r):
    return f"D({NAME[r['H1']]}, {NAME[r['H2']]}; {NAME[r['H3']]})".replace("S. purpurea 'Umbuguela'", "'Umbuguela'")
fig, ax = plt.subplots(figsize=(7.2, 4.6))
yy = np.arange(len(dt))
for i, r in enumerate(dt):
    d, se = float(r["D"]), float(r["SE"]); sig = abs(float(r["Z"])) >= 3
    ax.errorbar(d, i, xerr=3 * se, fmt="o", ms=4.5, color=C1 if sig else MUTED, mfc=C1 if sig else "white",
                mec=C1 if sig else MUTED, elinewidth=1)
    ax.text(1.04, i, r["test"].replace("Positive control: ", "control: ").replace("Negative control: ", "control: "),
            va="center", fontsize=5.8, color=INK, transform=ax.get_yaxis_transform())
ax.axvline(0, color=MUTED, lw=0.6)
ax.set_yticks(yy); ax.set_yticklabels([lab(r) for r in dt], fontsize=6); ax.invert_yaxis()
ax.set_xlim(-1.02, 1.02); ax.set_xlabel("Patterson's D (± 3 SE, 5-Mb block jackknife)")
ax.xaxis.grid(True, color=GRID, lw=0.6); ax.set_axisbelow(True); clean(ax, ("bottom",)); ax.tick_params(axis="y", length=0)
ax.legend([plt.Line2D([], [], ls="", marker="o", color=C1), plt.Line2D([], [], ls="", marker="o", mfc="white", mec=MUTED)],
          ["|Z| ≥ 3", "|Z| < 3"], frameon=False, fontsize=6.3, loc="lower left", bbox_to_anchor=(0.55, 0.0))
fig.subplots_adjust(left=0.34, right=0.62, top=0.97, bottom=0.11); save(fig, "FigS4_D_statistics")

# ---------------- S5 kinship
kk = tsv("ibs0_king.tsv"); n = len(ORDER); M = np.full((n, n), np.nan); K = np.full((n, n), np.nan)
for r in kk:
    i, j = ORDER.index(r["ind1"]), ORDER.index(r["ind2"])
    M[i, j] = M[j, i] = float(r["IBS0"]); K[i, j] = K[j, i] = float(r["KING_robust"])
fig, (a, b) = plt.subplots(1, 2, figsize=(7.2, 3.4), gridspec_kw=dict(width_ratios=[1.25, 1]))
im = a.imshow(np.log10(np.where(np.isnan(M), np.nan, M + 1e-5)), cmap="Blues_r", vmin=-4, vmax=-0.4)
for i in range(n):
    for j in range(n):
        if i != j and not np.isnan(M[i, j]):
            a.text(j, i, f"{M[i,j]:.3f}" if M[i, j] >= 0.001 else f"{M[i,j]:.4f}", ha="center", va="center",
                   fontsize=4.6, color="white" if M[i, j] < 0.003 else INK)
short = [NAME[s].replace("S. purpurea 'Umbuguela'", "'Umbuguela'").replace("S. dulcis 'Mirin'", "'Mirin'") for s in ORDER]
a.set_xticks(range(n)); a.set_xticklabels([it(s) for s in short], rotation=60, ha="right", fontsize=6)
a.set_yticks(range(n)); a.set_yticklabels([it(s) for s in short], fontsize=6); a.tick_params(length=0)
for s in a.spines.values(): s.set_visible(False)
cb = fig.colorbar(im, ax=a, fraction=0.04, pad=0.02); cb.set_label("IBS0 (log10)", fontsize=6.5); cb.ax.tick_params(labelsize=5.5)
a.set_title("A  Opposite-homozygote rate (IBS0)")
p = [l.rstrip("\n").split("\t") for l in open(os.path.join(D, "paternity.tsv")) if not l.startswith("#")][1:]
yy = np.arange(len(p)); v = [100 * float(x[2]) for x in p]
b.barh(yy, v, color=[C1 if x[0] in ("bahiensis",) else LIGHT for x in p], height=0.6)
for yi, vi in zip(yy, v): b.text(vi + 0.6, yi, f"{vi:.1f}%", va="center", fontsize=6)
b.set_yticks(yy); b.set_yticklabels([it(NAME[x[0]].replace("S. purpurea 'Umbuguela'", "'Umbuguela'")) for x in p]); b.invert_yaxis()
mend = re.search(r"\(([\d.]+)%\)", open(os.path.join(D, "paternity.tsv")).readline()).group(1)
b.axvline(float(mend), color=RED, lw=0.8, ls="--"); b.text(float(mend) + 6, 1.4, f"dashed: Mendelian error rate\nwith the mother ({mend}%)",
                                                          fontsize=5.8, color=RED, va="center")
b.set_xlabel("Paternal exclusion rate (%)"); clean(b, ("bottom",)); b.tick_params(axis="y", length=0)
b.set_title("B  Paternity exclusion")
b.xaxis.grid(True, color=GRID, lw=0.6); b.set_axisbelow(True)
fig.tight_layout(); save(fig, "FigS5_kinship")

# ---------------- S6 rDNA: k-mer validation + all accessions
fig, (ax, bx) = plt.subplots(2, 1, figsize=(7.2, 5.6), gridspec_kw=dict(hspace=0.8))
sim = [l.rstrip("\n").split("\t") for l in open(os.path.join(SIM, "its", "its_sim_counts.tsv"))][1:]
truth = {"T50_X50": (0.5, 0.5, 0), "T75_X25": (0.75, 0.25, 0), "T875_X125": (0.875, 0.125, 0), "T60_X25_M15": (0.6, 0.25, 0.15)}
xs = 0; ticks = []; labs = []
for nm, tv in truth.items():
    for reg in ("ITS1", "ITS2"):
        got = {t: float(pp) for a_, r_, t, nn, pp in sim if a_ == nm and r_ == reg and t in "TXM"}
        left = 0
        for t, col in (("T", C1), ("X", C2), ("M", C3)):
            vv = got.get(t, 0); ax.bar(xs, vv, bottom=left, width=0.7, color=col, edgecolor="white", lw=0.8); left += vv
        ax.text(xs, -0.06, reg, ha="center", va="top", fontsize=5.5, color=MUTED)
        xs += 1
    tl = 0
    for vv in tv:
        if vv: tl += vv; ax.hlines(tl, xs - 2.4, xs - 0.6, color=INK, lw=0.8, ls="--")
    ticks.append(xs - 1.5); labs.append("true " + " : ".join(f"{t}{round(100*v,1):g}" for t, v in zip("TXM", tv) if v)); xs += 0.8
ax.set_xticks(ticks); ax.set_xticklabels(labs, fontsize=6.3); ax.tick_params(axis="x", length=0, pad=14)
ax.set_ylabel("Estimated proportion"); ax.set_ylim(0, 1)
ax.set_title("A  k-mer typing of simulated read mixtures (dashed = true proportions)", pad=14)
clean(ax); ax.legend([Patch(color=C1), Patch(color=C2), Patch(color=C3)], ["T", "V", "M"], frameon=False, ncol=3,
                    fontsize=6.3, loc="lower right", bbox_to_anchor=(1, 1.0))
its = {}
for l in list(open(os.path.join(D, "its_type_counts.tsv")))[1:]:
    acc, reg, typ, nn, _ = l.split("\t")
    its.setdefault((acc, reg), {})[typ] = int(nn)
xs = 0; ticks = []
for acc in ORDER:
    for reg in ("ITS1", "ITS2"):
        c = its[(acc, reg)]; tot = sum(c.get(t, 0) for t in "TXM"); left = 0
        for t, col in (("T", C1), ("X", C2), ("M", C3)):
            vv = c.get(t, 0) / tot; bx.bar(xs, vv, bottom=left, width=0.7, color=col, edgecolor="white", lw=0.8); left += vv
        bx.text(xs, -0.06, reg[-1], ha="center", va="top", fontsize=5.5, color=MUTED); xs += 1
    ticks.append(xs - 1.5); xs += 0.6
bx.set_xticks(ticks); bx.set_xticklabels([it(NAME[a_].replace("S. purpurea 'Umbuguela'", "'Umbuguela'").replace("S. dulcis 'Mirin'", "'Mirin'")) for a_ in ORDER],
                                         fontsize=6.3, rotation=30, ha="right")
bx.tick_params(axis="x", length=0, pad=12); bx.set_ylim(0, 1); bx.set_ylabel("Proportion of assigned reads")
bx.set_title("B  rDNA copy types in all accessions (1 = ITS1, 2 = ITS2)", pad=6)
bx.text(1.0, -0.42, "Reference types come from cloned haplotypes of S. tuberosa (T), S. venulosa (V, from S. bahiensis) and S. mombin (M). Taxa whose own rDNA type is not in the\nreference (S. purpurea group, S. dulcis group) are assigned by shared k-mers only; their proportions are not interpreted.",
        transform=bx.transAxes, ha="right", va="top", fontsize=5.6, color=MUTED)
clean(bx); fig.subplots_adjust(top=0.92, bottom=0.2); save(fig, "FigS6_rDNA")

# ---------------- S7 plastomes: SNP density before / after SSC correction
seqs, nm = {}, None
for l in open(os.path.join(D, "all_plastomes.aln.fasta")) if os.path.exists(os.path.join(D, "all_plastomes.aln.fasta")) else []:
    l = l.strip()
    if l.startswith(">"): nm = l[1:].split()[0]; seqs[nm] = []
    else: seqs[nm].append(l.upper())
seqs = {k: "".join(v) for k, v in seqs.items()}
fig, (a, b) = plt.subplots(2, 1, figsize=(7.2, 3.8), sharex=False)
W = 2000
pairs = [("spondias_sp", "KU756562.1", "'Umbucajazinho' (re-assembled) vs KU756562 [overlaps]", C2),
         ("bahiensis", "KU756561.1", "S. bahiensis (re-assembled) vs KU756561", INK),
         ("KU756561.1", "KU756562.1", "KU756561 vs KU756562 (GenBank records)", C1)]
L = len(next(iter(seqs.values())))
for s1, s2, lb, col in pairs:
    x1, x2 = seqs[s1], seqs[s2]
    cnt = [sum(1 for p, q in zip(x1[i:i + W], x2[i:i + W]) if p != q and p in "ACGT" and q in "ACGT") for i in range(0, L, W)]
    a.plot(np.arange(len(cnt)) * W / 1000, cnt, color=col, lw=1.1, label=lb.replace("S. ", "S. "))
a.axvspan(116.932, 138.346, color="#f3f3f1", zorder=0); a.text(127.6, 330, "SSC in\nopposite\norientation", ha="center", fontsize=6, color=MUTED, va="center")
a.set_ylabel(f"SNPs per {W//1000} kb"); a.set_title("A  Raw alignment of the re-assembled plastomes (GetOrganelle path 1)")
a.legend(frameon=False, fontsize=6.2, loc="upper left"); clean(a); a.set_xlabel("Alignment position (kb)")
dsites = [int(l.split()[0]) for l in list(open(os.path.join(D, "diagnostic_sites_KU756562.tsv")))[1:]]
hst, ed = np.histogram(dsites, bins=np.arange(0, 162039 + W, W))
b.bar(ed[:-1] / 1000, hst, width=W / 1000 * 0.9, align="edge", color=INK)
b.set_ylabel(f"SNPs per {W//1000} kb"); b.set_xlabel("Position on KU756562 (kb)")
b.set_title("B  Positions of the 381 SNPs between the two plastome types (SSC corrected)")
clean(b); fig.tight_layout(); save(fig, "FigS7_plastomes")

# ---------------- S8 validation of the X-site tests by simulation
scen = [("F1_clone", "F1, identical pair"), ("F1_unrel", "F1, different X parents"), ("BC1", "Backcross tub × F1"),
        ("old_hybrid", "Older hybrid lineage (30% X)")]
fig, axs = plt.subplots(1, 3, figsize=(7.2, 2.7))
bins = np.linspace(0, 0.7, 29)
for (s, lb), col in zip(scen, (INK, C3, C1, C2)):
    w = [l.split("\t") for l in open(os.path.join(SIM, s, "tracts", "windows.tsv"))][1:]
    f = np.array([float(x[3]) for x in w if x[3] != "nan"]); hh, _ = np.histogram(f, bins)
    axs[0].step(bins[:-1], hh / hh.sum(), where="post", color=col, lw=1.3, label=lb)
axs[0].set_xlabel("X-allele read fraction per 2-Mb window"); axs[0].set_ylabel("Fraction of windows")
axs[0].set_title("A  Window distribution"); clean(axs[0]); axs[0].legend(frameon=False, fontsize=5.6, loc="upper right")
rat, dis, exp = [], [], []
for s, lb in scen:
    sp = open(os.path.join(SIM, s, "spec", "site_spectrum.txt")).read().splitlines()[2].split("\t"); rat.append(float(sp[7]))
    t = re.search(r"discordant: ([\d.]+)\s+expected .*?: ([\d.]+)", open(os.path.join(SIM, s, "trace", "trace_alleles.txt")).read())
    dis.append(float(t.group(1))); exp.append(float(t.group(2)))
real_rat = [2.7, 2.3]; xx = np.arange(len(scen))
axs[1].bar(xx, rat, color=[INK, C3, C1, C2], width=0.6)
axs[1].axhspan(min(real_rat), max(real_rat), color=RED, alpha=0.15, lw=0)
axs[1].text(-0.4, max(real_rat) + 0.25, "observed S. bahiensis /\n'Umbucajazinho' (2.3-2.7)", fontsize=5.4, color=RED, ha="left")
axs[1].set_xticks(xx); axs[1].set_xticklabels(["F1\nclone", "F1\nunrel.", "BC1", "older\nlineage"], fontsize=6)
axs[1].set_ylabel("X/X observed / expected if all het"); axs[1].set_title("B  Site spectrum test"); clean(axs[1])
axs[2].bar(xx - 0.18, dis, width=0.34, color=INK, label="observed in simulation")
axs[2].bar(xx + 0.18, exp, width=0.34, color=LIGHT, label="expected for a clone")
axs[2].axhline(0.118, color=RED, lw=0.9, ls="--"); axs[2].text(3.4, 0.135, "observed S. bahiensis vs\n'Umbucajazinho' (0.118)", fontsize=5.4, color=RED, ha="right", bbox=dict(fc="white", ec="none", pad=0.5))
axs[2].set_xticks(xx); axs[2].set_xticklabels(["F1\nclone", "F1\nunrel.", "BC1", "older\nlineage"], fontsize=6)
axs[2].set_ylabel("Discordance at non-maternal alleles"); axs[2].set_title("C  Allele tracing test"); clean(axs[2])
axs[2].legend(frameon=False, fontsize=5.6, loc="upper left", bbox_to_anchor=(0, 0.93))
fig.tight_layout(); save(fig, "FigS8_simulations")
print("figures written to", F)
```
