## Supplementary for "Recurrent first-generation hybridization explains cytonuclear discordance in *Spondias*(Anacardiaceae)": compare_loci.sh

```
#!/usr/bin/env bash
# Is our S. venulosa the S. venulosa of other authors?  Reads of every accession are compared with the
# GenBank sequences downloaded by fetch_genbank.sh, locus by locus (psbA-trnH, rps16, ETS, ITS).
#  1. read-level assignment: each read is mapped to ALL GenBank sequences of the locus (bwa mem -a);
#     a read is assigned to a species when all its best-scoring hits belong to that species
#     -> proportion of reads per GenBank species (multi-copy ETS/ITS: shows mixtures of copy types)
#  2. consensus: reads mapped to one reference of the locus, majority consensus (samtools consensus),
#     then identity of the consensus to every GenBank sequence -> best hits (plastid haplotype)
# Input : samples_organelle.tsv (sample <tab> R1 [<tab> R2]) - raw reads (organelle reads kept)
# Output: resultados_venulosa_check/read_assignment.tsv, consensus_best_hits.tsv, <locus>/*.fa
# Requirements: bwa, samtools, seqtk, mafft, python3
set -uo pipefail
export LC_ALL=C
SAMPLES="samples_organelle.tsv"; GB="genbank_loci"; OUT="resultados_venulosa_check"
READS=6000000; THREADS=16
SCRIPT_DIR="$(cd "$(dirname "${BASH_SOURCE[0]}")" && pwd)"
mkdir -p "$OUT/reads"

# subsample once per accession (R1 only is enough; single-end and paired-end treated alike)
while IFS=$'\t' read -r s r1 r2 <&3; do
    [ -z "$s" ] && continue
    [ -s "$OUT/reads/$s.fq.gz" ] || seqtk sample -s 3 "$r1" "$READS" | gzip -1 > "$OUT/reads/$s.fq.gz"
done 3< "$SAMPLES"

for f in "$GB"/*.fasta; do
    lc=$(basename "$f" .fasta); [ "$lc" = all ] && continue
    mkdir -p "$OUT/$lc"
    awk '/^>/{print; next}{gsub(/[^ACGTacgtNn]/,""); print toupper($0)}' "$f" > "$OUT/$lc/ref_all.fa"
    bwa index "$OUT/$lc/ref_all.fa" 2> /dev/null
    # single reference for the consensus: longest S. tuberosa sequence (else longest overall)
    python3 - "$OUT/$lc/ref_all.fa" "$OUT/$lc/ref_one.fa" <<'EOF'
import sys
s, h = {}, None
for l in open(sys.argv[1]):
    l = l.strip()
    if l.startswith(">"): h = l[1:]; s[h] = ""
    else: s[h] += l
tub = {k: v for k, v in s.items() if "tuberosa" in k} or s
k = max(tub, key=lambda k: len(tub[k])); open(sys.argv[2], "w").write(f">{k.split('|')[0]}\n{tub[k]}\n")
EOF
    bwa index "$OUT/$lc/ref_one.fa" 2> /dev/null; samtools faidx "$OUT/$lc/ref_one.fa"
    while IFS=$'\t' read -r s r1 r2 <&3; do
        [ -z "$s" ] && continue
        [ -s "$OUT/$lc/$s.cons.fa" ] && { echo "== $lc  $s (done)"; continue; }
        echo "== $lc  $s"
        LOG="$OUT/$lc/$s.log"
        (   # errors go to the per-sample log; a failure does not stop the other samples
        set -e
        # 1. reads hitting the locus, all alignments, for read-level assignment
        bwa mem -t "$THREADS" -a -T 40 "$OUT/$lc/ref_all.fa" "$OUT/reads/$s.fq.gz" 2>> "$LOG" \
          | samtools view -F 4 - | cut -f1,3,12- > "$OUT/$lc/$s.hits.txt"
        # 2. consensus on the single reference (mapped reads only)
        bwa mem -t "$THREADS" -T 40 "$OUT/$lc/ref_one.fa" "$OUT/reads/$s.fq.gz" 2>> "$LOG" \
          | samtools view -b -F 4 - | samtools sort -o "$OUT/$lc/$s.bam" - 2>> "$LOG"
        samtools index "$OUT/$lc/$s.bam"
        echo "   reads on locus: $(samtools view -c "$OUT/$lc/$s.bam")"
        # majority consensus from mpileup (any samtools version; no bcftools consensus)
        samtools mpileup -f "$OUT/$lc/ref_one.fa" -Q 20 -d 100000 "$OUT/$lc/$s.bam" 2>> "$LOG" \
          | python3 "$SCRIPT_DIR/pileup_consensus.py" "$s" 3 > "$OUT/$lc/$s.cons.fa"
        [ "$(grep -v '>' "$OUT/$lc/$s.cons.fa" | tr -d 'N\n' | wc -c)" -ge 100 ] || { echo "no consensus" >> "$LOG"; exit 1; }
        ) || echo "   FAILED: see $LOG"
    done 3< "$SAMPLES"
done
python3 "$SCRIPT_DIR/summarize_check.py" "$OUT" "$GB"
```
