## Supplementary for "Recurrent first-generation hybridization explains cytonuclear discordance in *Spondias*(Anacardiaceae)": fetch_genbank.sh

```
#!/usr/bin/env bash
# Download Spondias sequences of the loci used by Machado et al. (2015, 2025): plastid psbA-trnH and
# rps16 intron, nuclear rDNA ETS (and ITS when present) from GenBank (NCBI E-utilities).
# Output: genbank/<locus>.fasta with headers  >ACCESSION|Species_name|locus
# Requirements: curl, python3. Run on a machine with internet access.
set -euo pipefail
export LC_ALL=C
OUT="genbank_loci"; mkdir -p "$OUT"
EU="https://eutils.ncbi.nlm.nih.gov/entrez/eutils"
TERM='Spondias[Organism] AND (psbA-trnH OR trnH-psbA OR "psbA-trnH" OR rps16 OR "external transcribed spacer" OR ETS OR "internal transcribed spacer")'
# 1. search (history server) and fetch all records in FASTA
curl -s -G "$EU/esearch.fcgi" --data-urlencode "db=nucleotide" --data-urlencode "term=$TERM" \
     --data-urlencode "usehistory=y" --data-urlencode "retmax=0" > "$OUT/esearch.xml"
COUNT=$(grep -o '<Count>[0-9]*' "$OUT/esearch.xml" | head -1 | tr -dc '0-9')
WEB=$(grep -o '<WebEnv>[^<]*' "$OUT/esearch.xml" | sed 's/<WebEnv>//')
KEY=$(grep -o '<QueryKey>[^<]*' "$OUT/esearch.xml" | sed 's/<QueryKey>//')
echo "records found: $COUNT"
: > "$OUT/all.fasta"
for ((s=0; s<COUNT; s+=500)); do
    curl -s -G "$EU/efetch.fcgi" --data-urlencode "db=nucleotide" --data-urlencode "query_key=$KEY" \
         --data-urlencode "WebEnv=$WEB" --data-urlencode "rettype=fasta" --data-urlencode "retmode=text" \
         --data-urlencode "retstart=$s" --data-urlencode "retmax=500" >> "$OUT/all.fasta"
    sleep 0.4
done
# 2. split by locus and species from the FASTA titles
python3 - "$OUT" <<'EOF'
import sys, re, os, collections
out = sys.argv[1]; recs, h = [], None
for l in open(os.path.join(out, "all.fasta")):
    l = l.rstrip()
    if l.startswith(">"): h = l[1:]; recs.append([h, []])
    elif h: recs[-1][1].append(l)
def locus(t):
    t = t.lower()
    if "psba" in t or "trnh" in t: return "psbA-trnH"
    if "rps16" in t: return "rps16"
    if "external transcribed" in t or re.search(r"\bets\b", t): return "ETS"
    if "internal transcribed" in t or re.search(r"\bits[12]?\b", t): return "ITS"
    return None
fh = {}; n = collections.Counter()
for h, s in recs:
    acc = h.split()[0]
    m = re.search(r"Spondias\s+(\S+)(?:\s+(var\.|subsp\.)\s+(\S+))?", h)
    sp = "Spondias_" + (m.group(1) if m else "sp") + (("_" + m.group(3)) if m and m.group(3) else "")
    sp = re.sub(r"[^A-Za-z0-9_.-]", "", sp)
    lc = locus(h)
    if not lc: continue
    if lc not in fh: fh[lc] = open(os.path.join(out, f"{lc}.fasta"), "w")
    fh[lc].write(f">{acc}|{sp}|{lc}\n{''.join(s)}\n"); n[(lc, sp)] += 1
with open(os.path.join(out, "genbank_summary.tsv"), "w") as f:
    f.write("locus\tspecies\trecords\n")
    for (lc, sp), c in sorted(n.items()): f.write(f"{lc}\t{sp}\t{c}\n")
print(open(os.path.join(out, "genbank_summary.tsv")).read())
EOF
```
