## Supplementary for "Recurrent first-generation hybridization explains cytonuclear discordance in *Spondias*(Anacardiaceae)": pileup_consensus.py

```
#!/usr/bin/env python3
"""Majority-rule consensus from `samtools mpileup` text on stdin (works with any samtools version).
Positions with depth < MIN_DP become N; deletions are skipped when they are the majority;
insertions are added when present in > 50% of the reads covering the position.
Usage: samtools mpileup -f ref.fa -Q 20 -d 100000 x.bam | python3 pileup_consensus.py NAME [MIN_DP]
"""
import sys, re, collections
name = sys.argv[1]; MIN_DP = int(sys.argv[2]) if len(sys.argv) > 2 else 3
seq, last = [], None
for line in sys.stdin:
    t = line.rstrip("\n").split("\t")
    if len(t) < 5: continue
    pos, ref, bases = int(t[1]), t[2].upper(), t[4]
    if last is not None and pos > last + 1: seq.append("N" * (pos - last - 1))   # uncovered gap
    last = pos
    b = re.sub(r"\^.", "", bases).replace("$", "")
    cnt = collections.Counter(); ins = collections.Counter(); i = 0; n = 0
    while i < len(b):
        c = b[i]
        if c in "+-":
            m = re.match(r"[+-](\d+)", b[i:]); L = int(m.group(1)); s = b[i + len(m.group(0)): i + len(m.group(0)) + L]
            if c == "+": ins[s.upper()] += 1
            i += len(m.group(0)) + L; continue
        if c in ".,": cnt[ref] += 1; n += 1
        elif c == "*": cnt["-"] += 1; n += 1
        elif c.upper() in "ACGTN": cnt[c.upper()] += 1; n += 1
        i += 1
    if n < MIN_DP: seq.append("N"); continue
    base, k = cnt.most_common(1)[0]
    if base != "-": seq.append(base)
    if ins:
        s, k2 = ins.most_common(1)[0]
        if k2 > n / 2: seq.append(s)
print(f">{name}\n{''.join(seq)}")
```
