## Supplementary for "Recurrent first-generation hybridization explains cytonuclear discordance in *Spondias*(Anacardiaceae)": README.txt

Check of the S. venulosa accession against GenBank sequences of other authors
1. bash fetch_genbank.sh        (needs internet; downloads Spondias psbA-trnH, rps16, ETS, ITS)
   -> genbank_loci/<locus>.fasta and genbank_summary.tsv (records per species and locus)
2. bash compare_loci.sh         (needs samples_organelle.tsv with RAW reads of every accession)
   -> resultados_venulosa_check/read_assignment.tsv   reads of each accession assigned to GenBank species
      resultados_venulosa_check/consensus_best_hits.tsv identity of each accession's consensus to every species
Expected if our accession is S. venulosa as sampled by Machado et al.: plastid loci (psbA-trnH, rps16) best hit
S. venulosa (identity ~1); ETS reads mostly S. venulosa type. If it is S. venulosa x S. mombin: plastid venulosa,
ETS a mixture of venulosa and mombin types. If misidentified: best hits to another species.
Controls: S. tuberosa, S. mombin, S. bahiensis, S. purpurea accessions must hit their own species.
