## Supplementary for "Recurrent first-generation hybridization explains cytonuclear discordance in *Spondias*(Anacardiaceae)": summarize_check.py

```
#!/usr/bin/env python3
"""Summaries for compare_loci.sh.
read_assignment.tsv : per accession x locus, reads assigned to each GenBank species (best AS unique to one species)
consensus_best_hits.tsv : per accession x locus, identity of the consensus to the best GenBank sequence of every
                          species (pairwise MAFFT alignment, gaps and N ignored, >= 100 compared sites)
"""
import sys, os, glob, re, subprocess, collections, tempfile
out, gb = sys.argv[1], sys.argv[2]
MIN_AS = 70          # read must align over >= ~70 bp of a typical-length record
# Read-level assignment uses only non-hybrid reference taxa: S. bahiensis and "Spondias sp." records carry the
# copy types of both parents and make every parental read ambiguous. Reads equally close to two taxa are
# reported as "taxonA|taxonB" (e.g. the S. tuberosa ETS type, also present in some GenBank S. mombin records).
EXCLUDE_FROM_READS = {"Spondias_bahiensis", "Spondias_sp."}

def fasta(p):
    s, h = {}, None
    for l in open(p):
        l = l.strip()
        if l.startswith(">"): h = l[1:].split()[0]; s[h] = []
        elif h: s[h].append(l.upper())
    return {k: "".join(v) for k, v in s.items()}

rows_a, rows_c = [], []
for ldir in sorted(d for d in glob.glob(os.path.join(out, "*")) if os.path.isdir(d) and not d.endswith("reads")):
    lc = os.path.basename(ldir)
    if lc == "ITS": continue                      # only 2 GenBank records: not informative
    refs = fasta(os.path.join(ldir, "ref_all.fa"))
    # drop references much longer than the typical record (e.g. a 9.5-kb rDNA unit): reads from flanking
    # regions would otherwise be assigned to that species only
    L = sorted(len(v) for v in refs.values()); med = L[len(L) // 2]
    long_refs = {k for k, v in refs.items() if len(v) > 1.5 * med}
    refs = {k: v for k, v in refs.items() if k not in long_refs}
    print(f"{lc}: {len(refs)} references (median {med} bp; {len(long_refs)} long records excluded)")
    sp_of = {k: k.split("|")[1] for k in refs}
    # 1. read-level assignment
    for hf in sorted(glob.glob(os.path.join(ldir, "*.hits.txt"))):
        acc = os.path.basename(hf)[:-9]
        best = collections.defaultdict(lambda: (-1, set()))
        for l in open(hf):
            t = l.rstrip("\n").split("\t")
            m = re.search(r"AS:i:(\d+)", l)
            if not m: continue
            a = int(m.group(1)); r, ref = t[0], t[1]
            if ref in long_refs or a < MIN_AS or sp_of.get(ref) in EXCLUDE_FROM_READS: continue
            b, ss = best[r]
            if a > b: best[r] = (a, {sp_of.get(ref, ref)})
            elif a == b: ss.add(sp_of.get(ref, ref))
        def lab(ss):
            ss = {x for x in ss if x not in EXCLUDE_FROM_READS}
            if not ss: return "ambiguous"
            if len(ss) == 1: return next(iter(ss))
            if len(ss) == 2: return "|".join(sorted(ss))
            return "ambiguous"
        cnt = collections.Counter(lab(ss) for a, ss in best.values())
        tot = sum(v for k, v in cnt.items() if k != "ambiguous")
        for sp, v in cnt.most_common():
            rows_a.append((acc, lc, sp, v, f"{v/tot:.3f}" if tot and sp != "ambiguous" else "nan"))
    # 2. consensus identity
    for cf in sorted(glob.glob(os.path.join(ldir, "*.cons.fa"))):
        acc = os.path.basename(cf)[:-8]
        cons = fasta(cf)
        if not cons: continue
        q = next(iter(cons.values())).strip("N")
        if len(q.replace("N", "")) < 100: rows_c.append((acc, lc, "no consensus", "", "", "", "")); continue
        best = {}; near = collections.Counter(); ncomp = collections.Counter()
        for k, v in refs.items():
            with tempfile.NamedTemporaryFile("w", suffix=".fa", delete=False) as tf:
                tf.write(f">q\n{q}\n>r\n{v}\n"); tn = tf.name
            aln = subprocess.run(["mafft", "--quiet", "--auto", "--adjustdirection", tn], capture_output=True, text=True).stdout
            os.unlink(tn)
            a = {}; h = None
            for l in aln.splitlines():
                if l.startswith(">"): h = l[1:].replace("_R_", ""); a[h] = ""
                else: a[h] += l.upper()
            x, y = a.get("q", ""), a.get("r", "")
            comp = [(i, j) for i, j in zip(x, y) if i in "ACGT" and j in "ACGT"]
            if len(comp) < 100: continue
            idt = sum(i == j for i, j in comp) / len(comp)
            sp = sp_of[k]; ncomp[sp] += 1
            if sum(i != j for i, j in comp) <= 1: near[sp] += 1
            if sp not in best or idt > best[sp][0]: best[sp] = (idt, k.split("|")[0], len(comp))
        for sp, (idt, accn, n) in sorted(best.items(), key=lambda kv: -kv[1][0]):
            rows_c.append((acc, lc, sp, f"{idt:.4f}", accn, n, f"{near[sp]}/{ncomp[sp]}"))

with open(os.path.join(out, "read_assignment.tsv"), "w") as f:
    f.write("accession\tlocus\tGenBank_species\treads\tproportion_of_assigned\n")
    for r in rows_a: f.write("\t".join(map(str, r)) + "\n")
with open(os.path.join(out, "consensus_best_hits.tsv"), "w") as f:
    f.write("accession\tlocus\tGenBank_species\tidentity\tbest_accession\tcompared_sites\trecords_within_1_difference\n")
    for r in rows_c: f.write("\t".join(map(str, r)) + "\n")
print("written:", os.path.join(out, "read_assignment.tsv"), os.path.join(out, "consensus_best_hits.tsv"))

# ---------- compact identity table: one row per accession, one column block per locus
calls = collections.defaultdict(dict)
for acc, lc, sp, idt, accn, n, near in rows_c:
    if sp == "no consensus": calls[acc][lc + "_consensus"] = "no consensus"; continue
    cur = calls[acc].get(lc + "_consensus")
    if cur is None or float(idt) > cur[1]: calls[acc][lc + "_consensus"] = (sp, float(idt), near)
ets = collections.defaultdict(list)
for acc, lc, sp, v, p in rows_a:
    if lc == "ETS" and sp != "ambiguous" and p != "nan" and float(p) >= 0.05: ets[acc].append(f"{sp.replace('Spondias_', 'S. ')} {float(p):.2f}")
loci = sorted({k for d in calls.values() for k in d})
with open(os.path.join(out, "identity_calls.tsv"), "w") as f:
    f.write("accession\t" + "\t".join(loci) + "\tETS_read_types(>=5%)\n")
    for acc in sorted(set(calls) | set(ets)):
        cells = []
        for k in loci:
            c = calls[acc].get(k, "")
            cells.append(c if isinstance(c, str) else f"{c[0].replace('Spondias_', 'S. ')} ({c[1]:.4f}; {c[2]} records ≤1 diff)")
        f.write(acc + "\t" + "\t".join(cells) + "\t" + "; ".join(ets.get(acc, [])) + "\n")
print("written:", os.path.join(out, "identity_calls.tsv"))
```
