## Supplementary for "Recurrent first-generation hybridization explains cytonuclear discordance in *Spondias*(Anacardiaceae)": README.txt

Supplementary Data S1 - scripts and source data
01_mapping_heterozygosity  BWA-MEM mapping, depth-matched SNP density, ANGSD heterozygosity (Fig. 3, Tables S1, S4)
02_distances_fig1          NJ, circular split networks, delta scores, triplet tests (Fig. 1, Fig. S2, Table S2)
03_repeats_fig2            RepeatExplorer2 parsing and mixture fits (Fig. 2, Table S3)
04_hybrid_tests_fig4       joint SNP calling, triangle plots, ABBA-BABA, kinship, X-specific-site analyses
                           (ancestry_tracts.py, site_spectrum.py, trace_alleles.py) (Fig. 4, Figs S3-S5, Tables S5-S9)
05_rDNA_plastome           ITS copy-type typing, plastome re-assembly and typing (Fig. 4D-E, Figs S6-S7, Tables S10-S11)
06_simulations             simulated genotype tables used to validate the X-site tests (Fig. S8)
07_figure_scripts          scripts that draw the main and supplementary figures and build the tables
source_data                input tables of every figure and table
Sample IDs: tuberosa, spondias_sp ('Umbucajazinho'), bahiensis, venulosa, mombin, cera ('Siriumbu'),
purpurea, umbuguela (S. purpurea 'Umbuguela'), dulcis, mirin (S. dulcis 'Mirin').
