## Supplementary for "Recurrent first-generation hybridization explains cytonuclear discordance in *Spondias*(Anacardiaceae)": plastome_pairwise_raw.txt

pairwise differences in the alignment (SNPs / indel columns):
  bahiensis      spondias_sp       381 SNPs    462 indel columns
  bahiensis      tuberosa         7443 SNPs   6504 indel columns
  bahiensis      KU756561.1       7151 SNPs   6363 indel columns
  bahiensis      KU756562.1       7444 SNPs   6734 indel columns
  spondias_sp    tuberosa         7138 SNPs   6104 indel columns
  spondias_sp    KU756561.1       7456 SNPs   6729 indel columns
  spondias_sp    KU756562.1       7139 SNPs   6334 indel columns
  tuberosa       KU756561.1        382 SNPs    719 indel columns
  tuberosa       KU756562.1          1 SNPs    230 indel columns
  KU756561.1     KU756562.1        381 SNPs    489 indel columns
Note: thousands of differences between two records usually mean the SSC is in opposite
orientation (isomers); re-run with the other GetOrganelle path for that sample.
