## Supplementary for "Recurrent first-generation hybridization explains cytonuclear discordance in *Spondias*(Anacardiaceae)": FigS6_rDNA.pdf

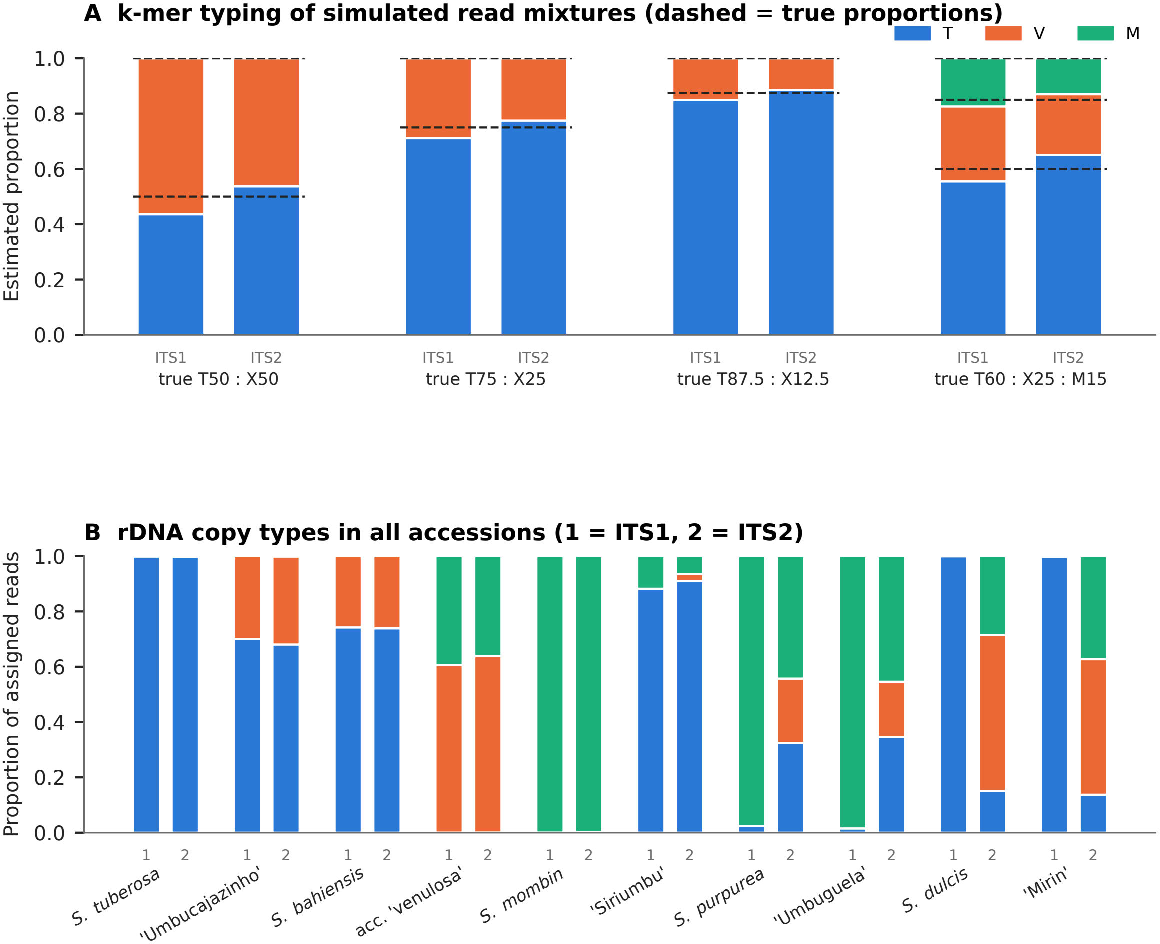


Reference types come from cloned haplotypes of S. tuberosa (T), S. venulosa (V, from S. bahiensis) and S. mombin (M). Taxa whose own rDNA type is not in the reference (S. purpurea group, S. dulcis group) are assigned by shared k-mers only; their proportions are not interpreted.
