## Supplementary for "Recurrent first-generation hybridization explains cytonuclear discordance in *Spondias*(Anacardiaceae)": Supplementary_Information.docx

Genomic evidence reveals a network of hybridization events driving diversification in *Spondias* (Anacardiaceae) [update if the title changes]

[Authors and affiliations]

This file contains Supplementary Methods (S1–S13), Supplementary Figures S1–S10 and the legends of Supplementary Tables S1–S13. The tables are provided in **Supplementary_Tables.xlsx** (one sheet per table). Scripts and source data for every figure are provided in the code archive (Supplementary Data S1).

### Supplementary Methods

#### Methods S1. Accessions and naming

Ten accessions were analysed (Table S1): *S. tuberosa* (accession 2501), *S. bahiensis*, the hybrid known as 'Umbucajazinho', an accession collected and identified as *S. venulosa* (here re-identified as *S. venulosa* × *S. mombin*; Methods S13; sample ID 'venulosa'), *S. mombin*, the hybrid 'Siriumbu', *S. purpurea*, *S. purpurea* 'Umbuguela', and the outgroups *S. dulcis* and *S. dulcis* 'Mirin'. Sample identifiers used in scripts and source-data files are listed in Table S1 (e.g. spondias_sp = 'Umbucajazinho', cera = 'Siriumbu'). Reads of chloroplast and mitochondrial origin were removed before all nuclear analyses; raw reads (organelle reads retained) were used only for plastome assembly and typing. For *S. mombin*, only the paired-end library was used, because the mate-pair library came from a different individual and contained unremoved junction adapters and a high duplicate fraction. All libraries were analysed as single reads. All sequencing data were generated by Martins et al. (2025) (BioProject PRJNA935660). No herbarium vouchers are available; the identity of each accession was checked against GenBank sequences of specimens identified by other authors (Methods S13). 'Mirin' is a vernacular name.

#### Methods S2. Read mapping and genotyping

Reads were mapped to the *S. tuberosa* reference genome with BWA-MEM, followed by samtools fixmate, sort and markdup (-r -s; duplicates removed). Bowtie2 was not used because, at the divergence of the non-*tuberosa* accessions (up to 5% from the reference, Table S4), it assigned low mapping qualities to otherwise unique reads. Only reads with MAPQ ≥ 20 and bases with quality ≥ 20 were used downstream. Joint SNP calling of all accessions was done per chromosome (chromosomes ≥ 1 Mb) with bcftools mpileup (-q 20 -Q 20, AD and DP annotations) and bcftools call -mv; biallelic SNPs with QUAL ≥ 30 were kept. Per-sample depth windows were applied in every analysis that uses genotypes: minimum depth as stated for each analysis, maximum max(2.5 × mean depth, 10).

#### Methods S3. Distance-based analyses (Fig. 1, Fig. S2)

Nuclear distances were obtained without a reference with Skmer and, from the joint SNPs, with VCF2Dis (p-distances). Neighbour-joining trees and circular split networks (splits fitted by non-negative least squares on the NJ circular order) were computed with custom Python code. Departure from tree-likeness was measured with Holland δ scores per taxon (Holland *et al.*, 2002). For each focal taxon F and every pair of other taxa (A, B), the excess e = d(A,F) + d(F,B) − d(A,B) was computed; low e identifies pairs between which F is intermediate, as expected for a hybrid. Pairs were ranked by e within each focal taxon (Table S2).

#### Methods S4. Repetitive DNA (Fig. 2)

Comparative clustering was done with RepeatExplorer2 (Novák *et al.*, 2020) using equal numbers of reads per accession (~111,000; Table S3). Organelle-derived clusters were excluded and proportions recalculated on nuclear reads. Repeat profiles of each focal accession were fitted as a mixture α·A + (1 − α)·B of every pair of other accessions by least squares, for all 117 annotated nuclear clusters and separately for the 21 satellite clusters; the gain relative to the best single accession is reported (Table S3c).

#### Methods S5. Heterozygosity and divergence (Fig. 3)

Heterozygosity was estimated from genotype likelihoods with ANGSD 0.940 (Korneliussen *et al.*, 2014): single-sample site-frequency spectra (-GL 2 -doSaf 1, -minMapQ 20 -minQ 20 -C 50 -baq 1 -uniqueOnly 1 -remove_bads 1, per-individual depth between 3 and 2.5 × mean) optimised with realSFS. For comparison, hard-called genotypes were counted with identical depth windows for SNPs and callable sites (numerator and denominator); heterozygotes with minor-allele fraction < 0.2 were discarded (Table S4). Because hard calls over-count heterozygotes at 3–6× depth, ANGSD values are used in the text.

#### Methods S6. Hybrid index and interclass heterozygosity (Fig. S3)

For every focal accession and every pair of other accessions taken as candidate parents, diagnostic sites were those at which both candidates were called homozygous for different alleles (depth ≥ 5). The hybrid index (fraction of parent-B alleles) and interclass heterozygosity (fraction of diagnostic sites at which the focal is heterozygous) were computed with block-jackknife standard errors (5-Mb blocks) and displayed as triangle plots (Fitzpatrick, 2012). This approach assumes that the true parents were sampled; because the *S. venulosa* parent of *S. bahiensis* and 'Umbucajazinho' was represented only by an introgressed accession (Methods S13), it was complemented by the analyses of *S. venulosa*-specific sites (Methods S9).

#### Methods S7. ABBA-BABA tests (Fig. S4)

Patterson's D (Green *et al.*, 2010; Durand *et al.*, 2011) was computed with ANGSD -doAbbababa 1, sampling one random read per site and individual, which avoids genotype calling at low depth. The ancestral state was the consensus sequence of *S. dulcis* (-doFasta 2, depth ≥ 2). Standard errors were obtained by block jackknife over 5-Mb blocks (jackKnife.R); |Z| ≥ 3 was considered significant. Tests addressing specific hypotheses, including positive and negative controls, are listed in Table S6; all trios in Table S6b. D > 0 indicates excess allele sharing between H2 and H3.

#### Methods S8. Kinship and parentage (Fig. S5)

Using genotypes at depth ≥ 8, we computed for every pair of accessions the fraction of sites at which both are homozygous for different alleles (IBS0) and the KING-robust kinship coefficient (Manichaikul *et al.*, 2010). KING assumes a single population and is inflated for two hybrids between the same parental species, which are heterozygous at the same fixed differences; it is therefore reported only descriptively. For 'Umbucajazinho', taking *S. tuberosa* 2501 as the mother, the Mendelian error rate (offspring homozygous for the allele absent from a homozygous mother) and, for each candidate father, the exclusion rate at the paternal allele were computed (Table S7b).

#### Methods S9. *S. venulosa*-specific sites: ancestry along the genome, site spectrum and allele tracing (Fig. 4, Fig. S8)

**Definition.** The accession collected as *S. venulosa* is a *S. venulosa* × *S. mombin* hybrid (Methods S13). *S. venulosa*-specific alleles (V alleles) were therefore defined as alleles absent from *S. tuberosa* (depth ≥ 4 and not a single read of the allele), present in the 'venulosa' accession (≥ 2 reads), and absent from *S. mombin* and *S. purpurea* (depth ≥ 4, no read), which excludes the alleles of its *S. mombin* component. All statistics use read counts rather than genotype calls.

**Ancestry along the genome.** For each 2-Mb window, reads carrying the V allele were summed over V sites and divided by the total reads at those sites (windows with ≥ 60 reads; Table S8). An F1 carries one *S. venulosa* copy along the whole genome, so every window shows V alleles; any backcross or later-generation hybrid contains chromosome segments without them (tub/tub windows, fraction ≈ 0), and two siblings differ in which segments carry them.

**Site spectrum.** At V sites with depth 8–40, each site was classified as tub/tub (no V read), heterozygous (both alleles) or homozygous V (only V reads). The rate of homozygous-V sites among sites carrying the V allele was compared with the rate expected if all of them were heterozygous, i.e. the probability that all d reads of a heterozygote show the V allele, 0.5^d / (1 − 0.5^d), averaged over sites (Table S8b). An F1 has a ratio close to 1 (heterozygosity is fixed); an older, stabilised hybrid lineage has V/V segments and a much higher ratio.

**Allele tracing.** At sites where *S. tuberosa* 2501 shows a single allele (depth 8–60), we computed (i) a maternal exclusion rate for every accession (no read of the 2501 allele), (ii) for each hybrid, its non-2501 (paternal) alleles at sites where it has reads of both alleles, and the fraction of those alleles carried by each other accession (paternal-allele profile), and (iii) the discordance between *S. bahiensis* and 'Umbucajazinho' at non-2501 alleles, compared with the discordance expected for genetically identical individuals from read sampling alone (0.5^d per site; Table S9).

#### Methods S10. rDNA copy types from genomic reads (Fig. 4D, Fig. S6)

ITS1 and ITS2 haplotypes previously obtained by cloning (*S. tuberosa* 2501, *S. bahiensis* 2503, *S. mombin* 2504) were grouped into three types: T (*S. tuberosa* haplotypes and the *tuberosa*-like haplotype of *S. bahiensis*), V (the non-T haplotype of *S. bahiensis*, inherited from *S. venulosa*; called X in the source-data files) and M (*S. mombin*). Reads of each accession were mapped to all haplotypes with BWA-MEM (-T 25) and the mapped reads extracted. For each region, 25-mers present in every haplotype of one type and absent from the other types were used as diagnostic k-mers; each read was assigned to the type with most diagnostic k-mers when it had ≥ 2 and at least 2 more than the second type. Proportions are given among assigned reads (Table S10). Accuracy was checked with simulated mixtures of reads drawn from the haplotypes with 1% sequencing error (Fig. S6A): estimates were within ±6 percentage points of the true proportions, and a difference between 75 : 25 and 87.5 : 12.5 was clearly resolved. Taxa whose own rDNA type is not among the references (*S. purpurea* and *S. dulcis* groups) are assigned through shared k-mers only and were not interpreted. Because rDNA copy number can differ between parental genomes and arrays can be homogenised, copy proportions were used to compare accessions with each other rather than as direct estimates of genomic ancestry.

#### Methods S11. Plastome re-assembly and typing (Fig. 4E, Fig. S7)

Plastomes of *S. tuberosa* (paired-end reads), *S. bahiensis* and 'Umbucajazinho' (single-end reads) were re-assembled from raw reads with GetOrganelle (Jin *et al.*, 2020; -F embplant_pt -R 15 -k 21,45,65,85,105, seed KU756562), aligned with MAFFT together with GenBank records KU756561 (*S. bahiensis*) and KU756562 (*S. tuberosa*), and compared pairwise. GetOrganelle outputs two isomers differing in the orientation of the small single-copy region (SSC); differences concentrated in the SSC (Fig. S7A) were removed by reverse-complementing the SSC of the records in opposite orientation before re-counting (Table S11). The 381 SNPs between KU756561 and KU756562 (Table S11c) are used by plastid_typing.sh to assign the plastome type of any accession from mapped raw reads without assembly.

#### Methods S12. Validation by simulation (Fig. S8)

Genotype tables in the same format as the real data were simulated for 16 chromosomes of 20 Mb with 3,000 candidate V sites each (X denotes the non-*tuberosa* parent in the simulation), read depth ~ Poisson(6) and 0.5% sequencing error. At each site the X (*S. venulosa*) population carried the V allele with probability 0.6 (matching the observed sharing between the hybrids' parent and the 'venulosa' accession). Four scenarios were simulated for a pair of focal individuals: two identical F1 individuals (*S. tuberosa* × X), two F1 individuals with different X parents, two backcross individuals *S. tuberosa* × (*S. tuberosa* × X) with one crossover per chromosome per meiosis, and two individuals from an older hybrid lineage with 30% X ancestry in 200-kb blocks in Hardy–Weinberg proportions. The three analyses of Methods S9 were run unchanged on each scenario.

#### Methods S13. Comparison with GenBank sequences of other authors (Fig. S9, Table S13)

All *Spondias* sequences of the plastid psbA-trnH spacer and rps16 intron and of the nrDNA external transcribed spacer (ETS) were downloaded from GenBank with NCBI E-utilities (415 records per plastid locus and 404 ETS records, including 51, 49 and 48 *S. venulosa* records, mostly from Machado *et al.* (2015) and later work of the same group). Raw reads of each accession (organelle reads retained; 6 million reads) were mapped (BWA-MEM) to (i) one *S. tuberosa* record of each locus, from which a majority-rule consensus was built (positions with depth < 3 set to N), and (ii) all records of the locus, keeping all best-scoring alignments of each read (bwa mem -a; alignments ≥ 70 bp; records longer than 1.5 × the median length excluded). Each consensus was aligned with every record (MAFFT) and the identity and number of records within one difference were reported per species. For the multi-copy ETS, each read was assigned to the GenBank species of its best hits; records of hybrid taxa (*S. bahiensis*, *Spondias* sp.) were excluded from this step because they carry the copy types of both parents, and reads tied between two taxa were reported as such. The *S. tuberosa* ETS type is shared with some GenBank *S. mombin* and *S. purpurea* records, so *S. tuberosa*-type reads remain unresolved; in *S. tuberosa* itself 99.9% of the reads fall in this class (Fig. S9A). Controls (*S. mombin*, *S. purpurea*, *S. dulcis*) were assigned to their own species (≥ 95% of reads).

### Supplementary Figures

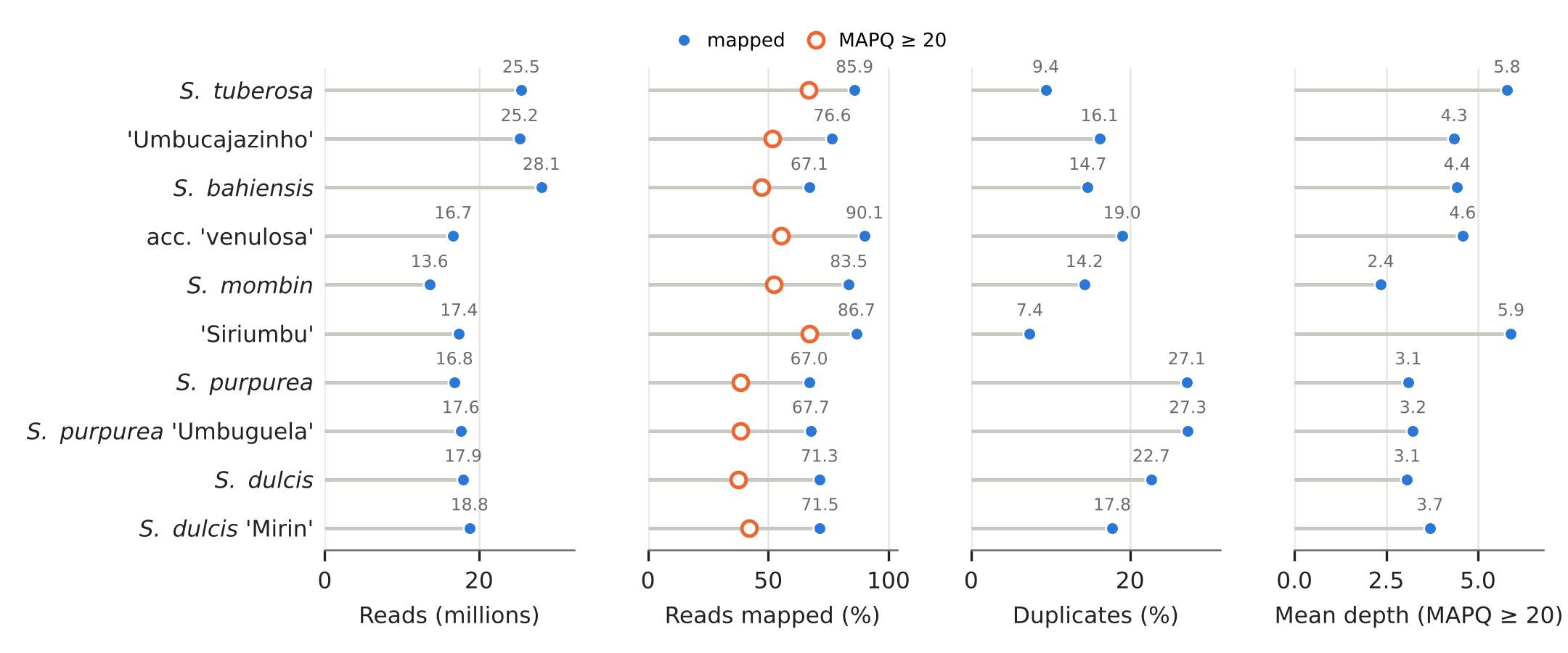

**Figure S1. Sequencing data and mapping.** Reads used per accession, percentage of reads mapped to the *S. tuberosa* reference with BWA-MEM (filled) and with MAPQ ≥ 20 (open), duplicate percentage, and mean depth of MAPQ ≥ 20 reads after duplicate removal. Values in Table S1.

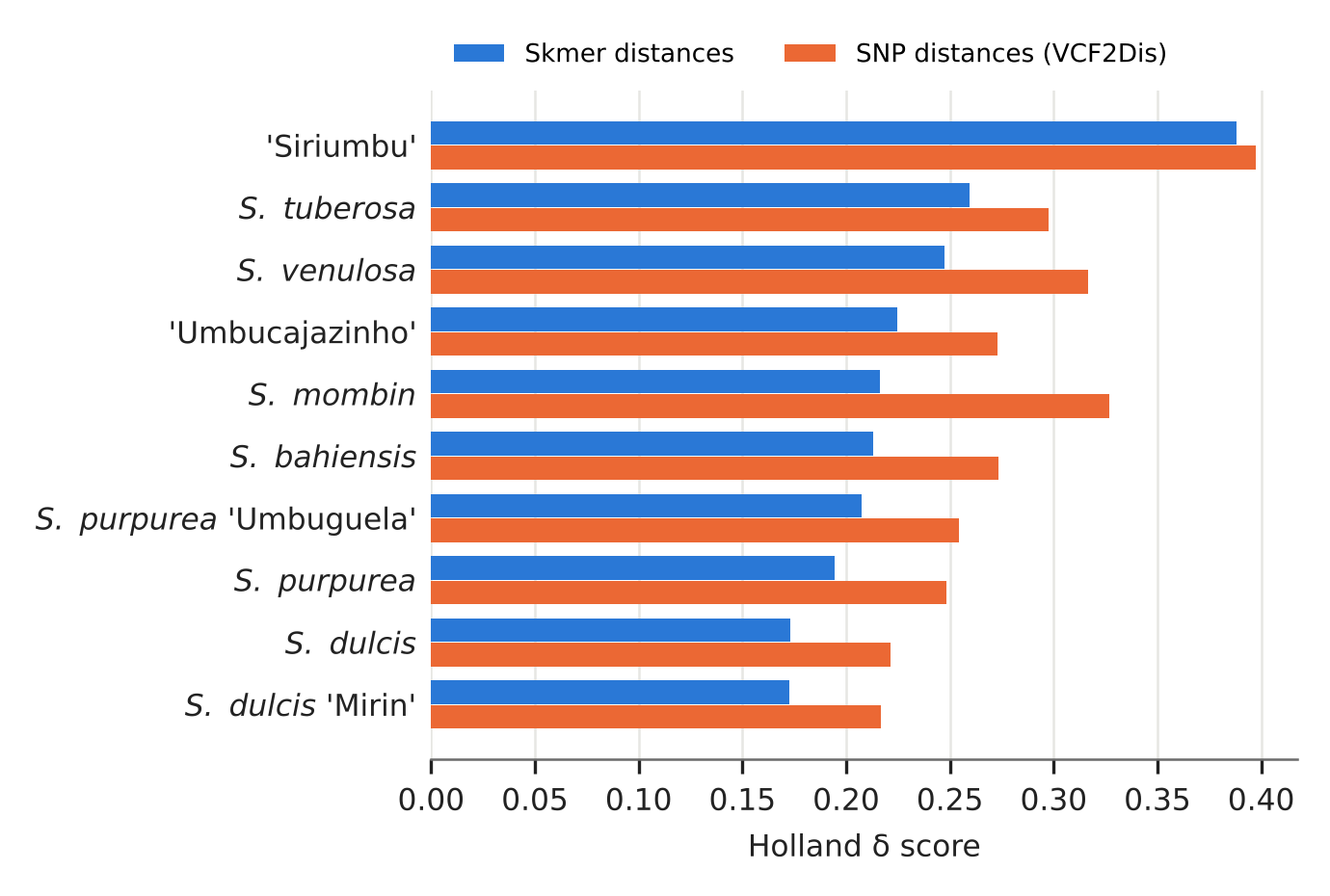

**Figure S2. Tree-likeness of nuclear distances.** Holland δ scores per taxon for Skmer (reference-free) and SNP (VCF2Dis) distances; higher values indicate taxa involved in conflicting (non-tree-like) signal. 'Siriumbu' has the highest score with both distances. Triplet tests of the proposed parent pairs are given in Table S2 and the complete rankings in Table S2b.

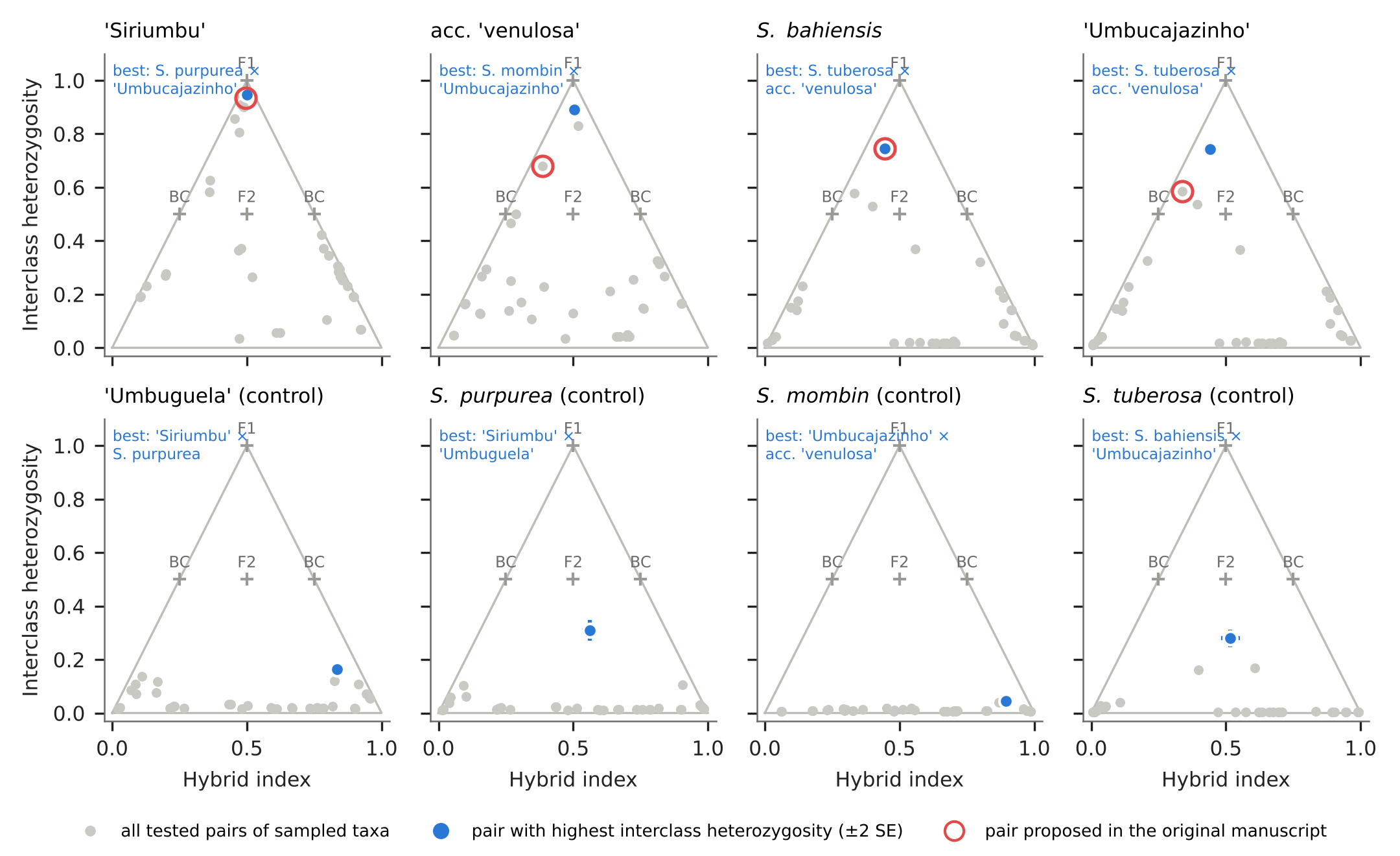

**Figure S3. Hybrid index and interclass heterozygosity for all pairs of sampled taxa.** Each panel shows one focal accession; grey dots are all pairs of other accessions tested as parents, blue the pair with the highest interclass heterozygosity (± 2 block-jackknife SE), red circle the parents proposed in the original version of the manuscript. Expected positions of F1, F2 and backcross (BC) classes are marked. 'Siriumbu' lies at the F1 vertex. *S. bahiensis* and 'Umbucajazinho' occupy the same position below the vertex with *S. tuberosa* × *S. venulosa*, as expected because the 'venulosa' accession is a *S. venulosa* × *S. mombin* hybrid rather than the actual parent; the position expected for 'Umbucajazinho' as *S. tuberosa* × *S. bahiensis* (red circle) is not observed. Controls lie on the base of the triangle. Values in Table S5.

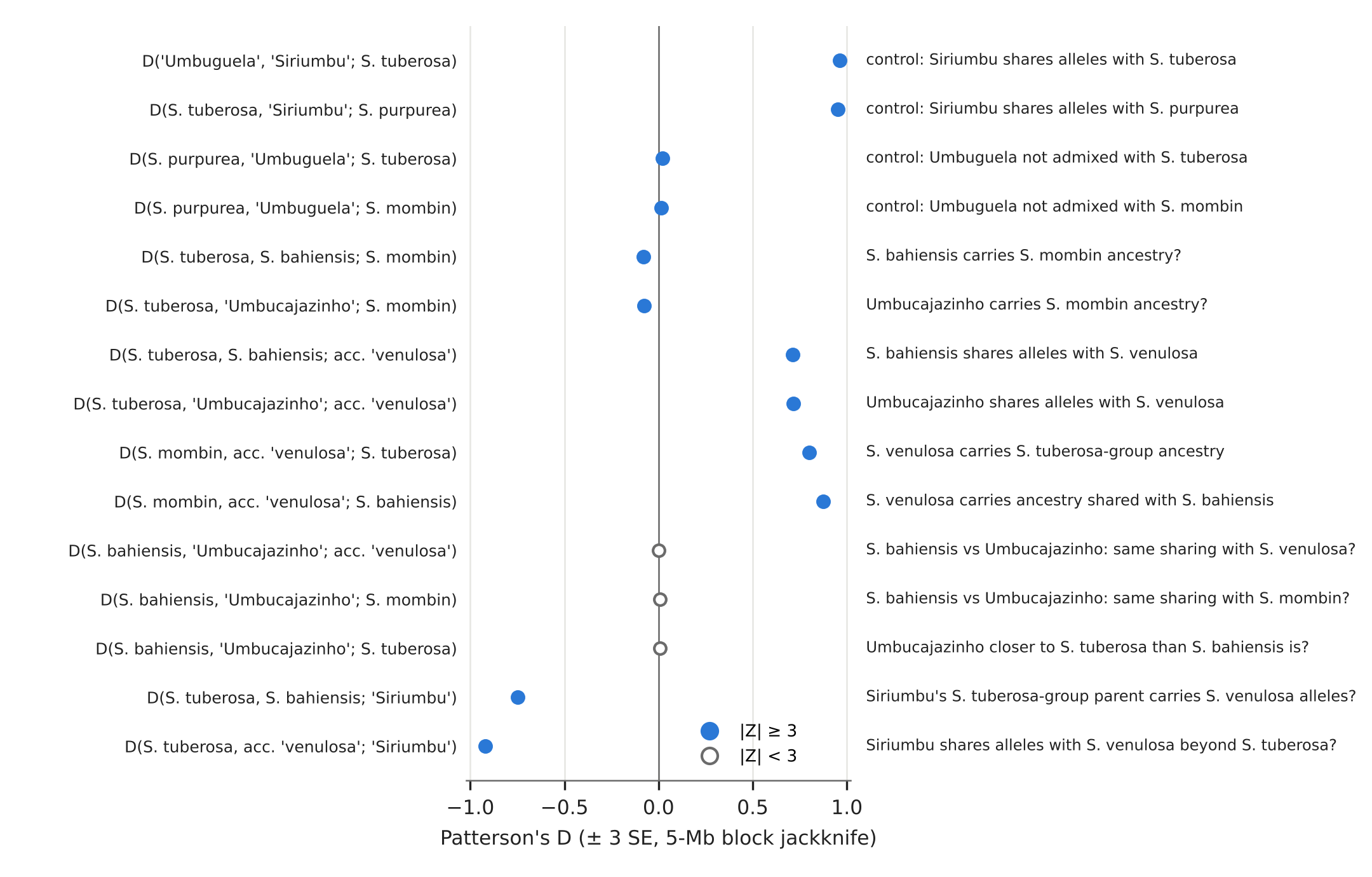

**Figure S4. ABBA-BABA tests of the hybridization hypotheses.** Patterson's D ± 3 SE (5-Mb block jackknife) for each test, with the question addressed on the right. Filled symbols: |Z| ≥ 3. Positive controls ('Siriumbu' with *S. tuberosa* and with *S. purpurea*) and negative controls ('Umbuguela') behave as expected. *S. bahiensis* and 'Umbucajazinho' share alleles with *S. venulosa* to the same extent, carry no excess *S. mombin* ancestry, and are not differentially related to *S. tuberosa* (D ≈ 0), contrary to the expectation for a backcross of 'Umbucajazinho' to *S. tuberosa*. Values in Table S6.

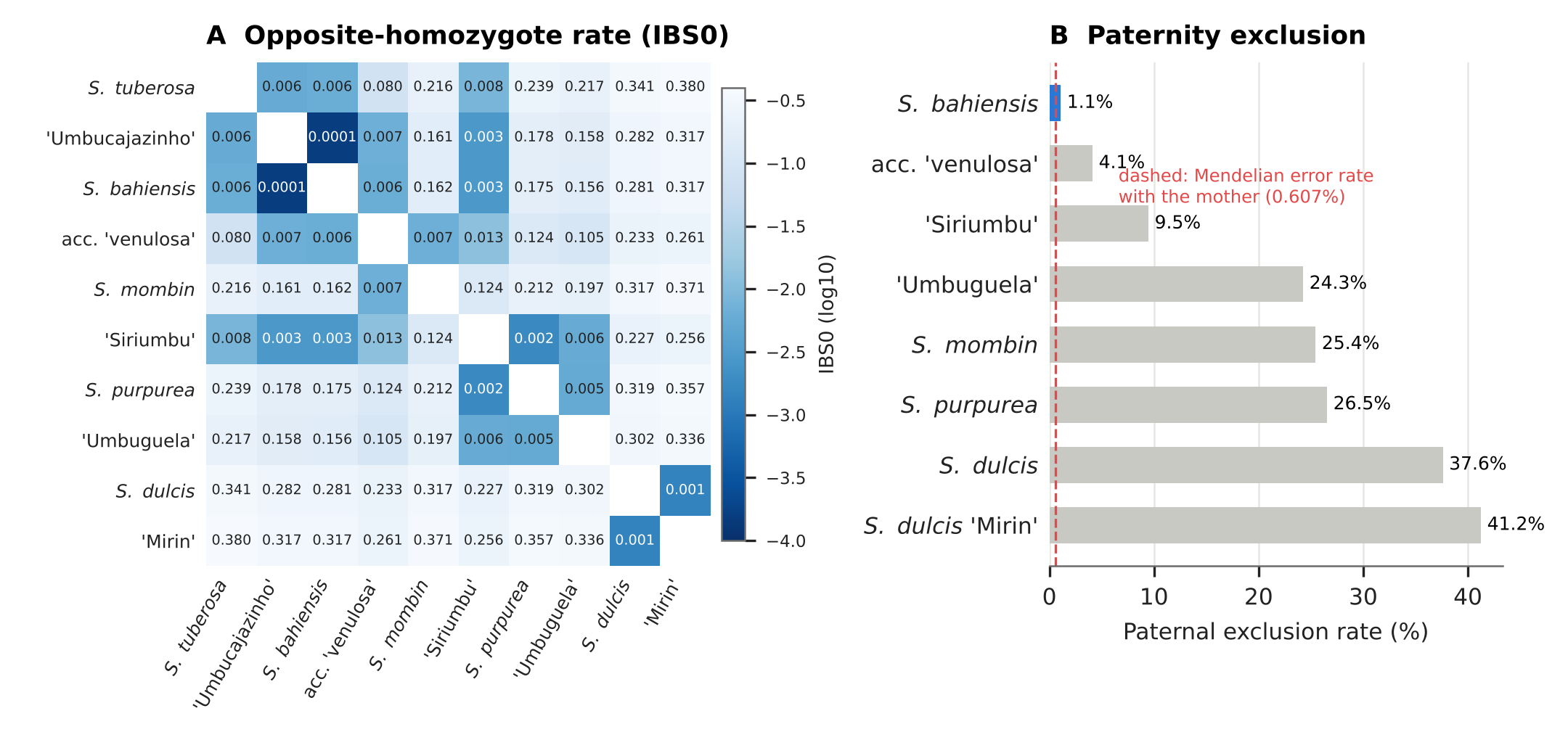

**Figure S5. Pairwise relatedness and paternity exclusion.** (A) Fraction of sites at which two accessions are homozygous for different alleles (IBS0; log colour scale). (B) Paternal exclusion rates for 'Umbucajazinho' with *S. tuberosa* 2501 as mother; dashed line, Mendelian error rate between 'Umbucajazinho' and 2501. The very low IBS0 between *S. bahiensis* and 'Umbucajazinho' and the low exclusion of *S. bahiensis* as father are expected for two F1 hybrids of the same parental species and do not imply a parent–offspring relationship (see Fig. 4 and Table S9). Values in Table S7.

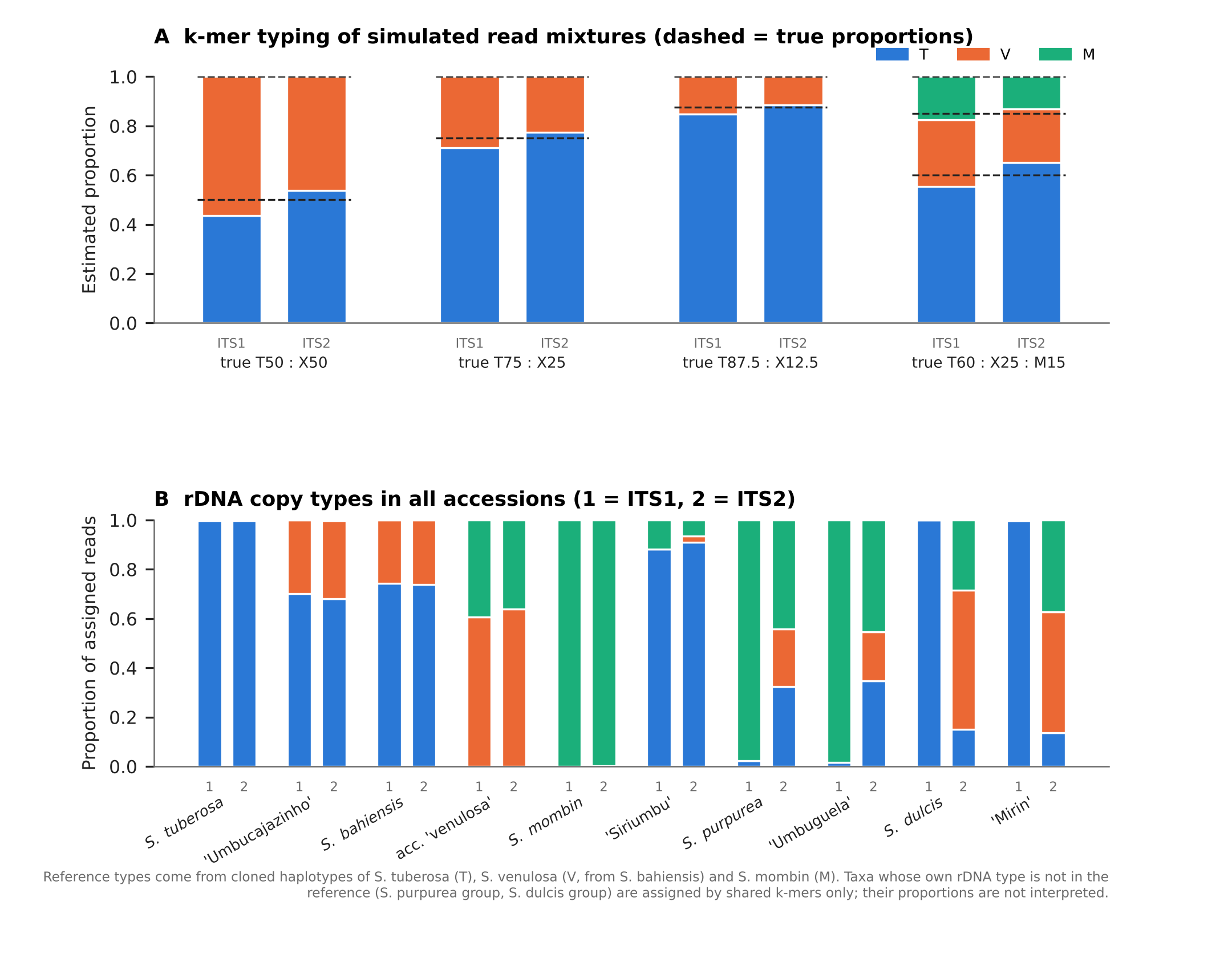

**Figure S6. Quantification of rDNA copy types from genomic reads.** (A) Validation of the 25-mer typing with simulated read mixtures of known composition (dashed lines, true cumulative proportions); bars are ITS1 and ITS2 estimates. (B) Proportions of T (*S. tuberosa*), V (*S. venulosa*) and M (*S. mombin*) types among assigned ITS1 (1) and ITS2 (2) reads in all accessions. *S. bahiensis* and 'Umbucajazinho' share the same T : V proportion; the 'venulosa' accession carries V and M but no T copies. Values in Table S10.

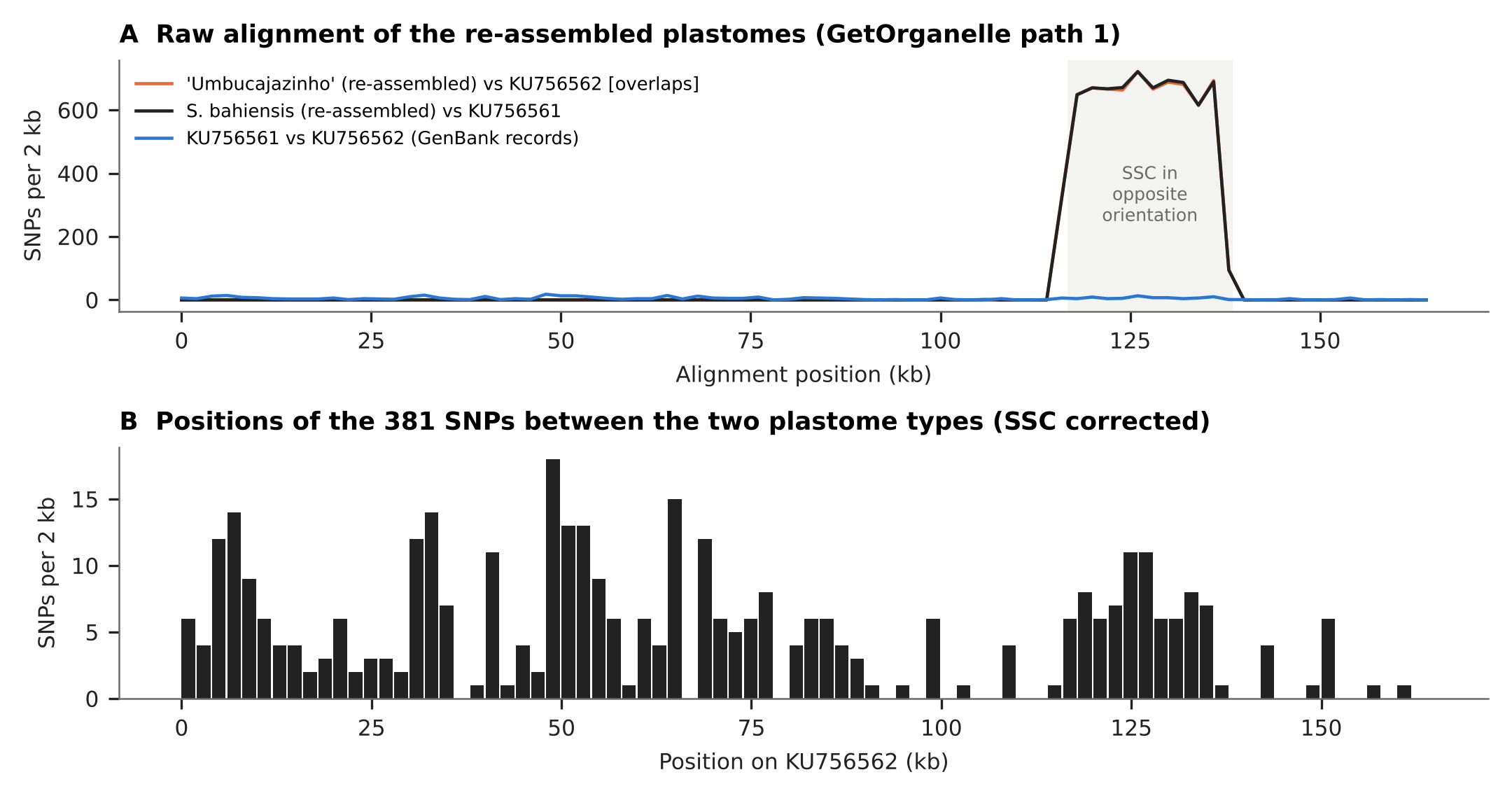

**Figure S7. Comparison of re-assembled plastomes.** (A) SNPs per 2 kb in the raw alignment of re-assembled plastomes against GenBank records. The block of differences coincides with the small single-copy region (SSC) in opposite orientation (flip-flop isomers); outside it, 'Umbucajazinho' is identical to *S. tuberosa* KU756562 and *S. bahiensis* to KU756561 (curves overlap at zero). (B) Distribution of the 381 SNPs between the two plastome types along KU756562 after orientation correction. Values in Table S11.

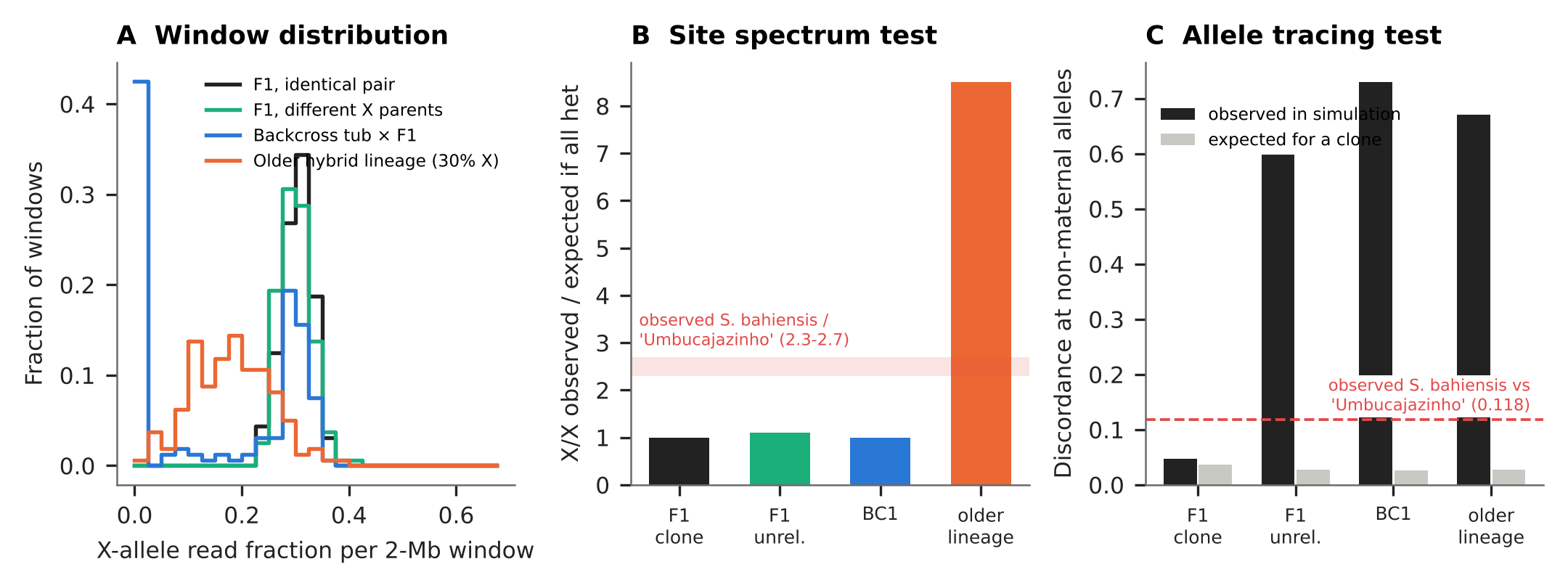

**Figure S8. Validation of the *S. venulosa*-specific-site analyses by simulation.** (A) Distribution of window allele fractions for simulated F1 (identical or with different X parents; X = the non-*tuberosa* parent, here *S. venulosa*), backcross and older hybrid lineage scenarios: only F1 individuals lack windows without X alleles. (B) Ratio of observed to expected homozygous-X sites (expected = all carrying sites heterozygous); shaded band, values observed in *S. bahiensis* and 'Umbucajazinho' (2.3–2.7), far below the older-lineage scenario (8.5) and close to F1 (≈ 1); the small residual excess in the real data, also present in the 'venulosa' accession, is attributed to genotyping artefacts (e.g. reference-allele dropout) not included in the simulation. (C) Discordance between the two focal individuals at non-maternal alleles; dashed line, value observed between *S. bahiensis* and 'Umbucajazinho' (0.118), well above the expectation for identical individuals and below that of unrelated F1s, indicating different but closely related parents. Methods S12.

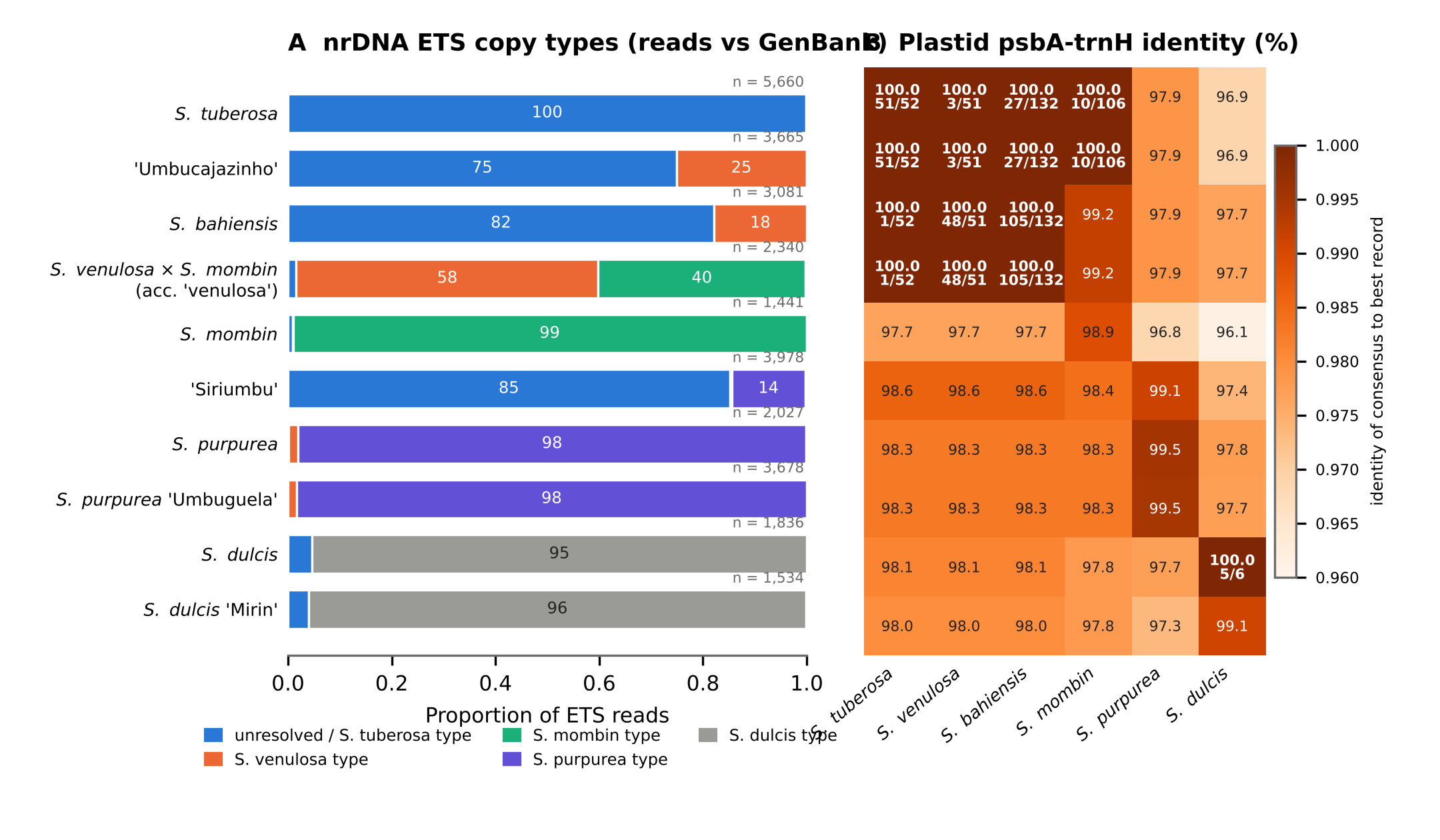

**Figure S9. Comparison with GenBank sequences of other authors.** (A) Proportions of nrDNA ETS reads assigned to the copy types of each GenBank species (n, reads classified). The accession collected as *S. venulosa* carries *S. venulosa* (58%) and *S. mombin* (40%) copy types, whereas *S. bahiensis* and 'Umbucajazinho' carry *S. tuberosa*-type (unresolved class) and *S. venulosa*-type copies (18% and 25%), and 'Siriumbu' *S. tuberosa*-type and *S. purpurea*-type copies (14%). 'Umbuguela' carries only *S. purpurea* copies. (B) Identity (%) of the psbA-trnH consensus of each accession to the closest GenBank record of each species; bold, number of records within one difference. The plastid of *S. bahiensis* and of the 'venulosa' accession is identical to 48 of 51 *S. venulosa* records; those of *S. tuberosa* and 'Umbucajazinho' to 51 of 52 *S. tuberosa* records. Methods S13; values in Table S13.

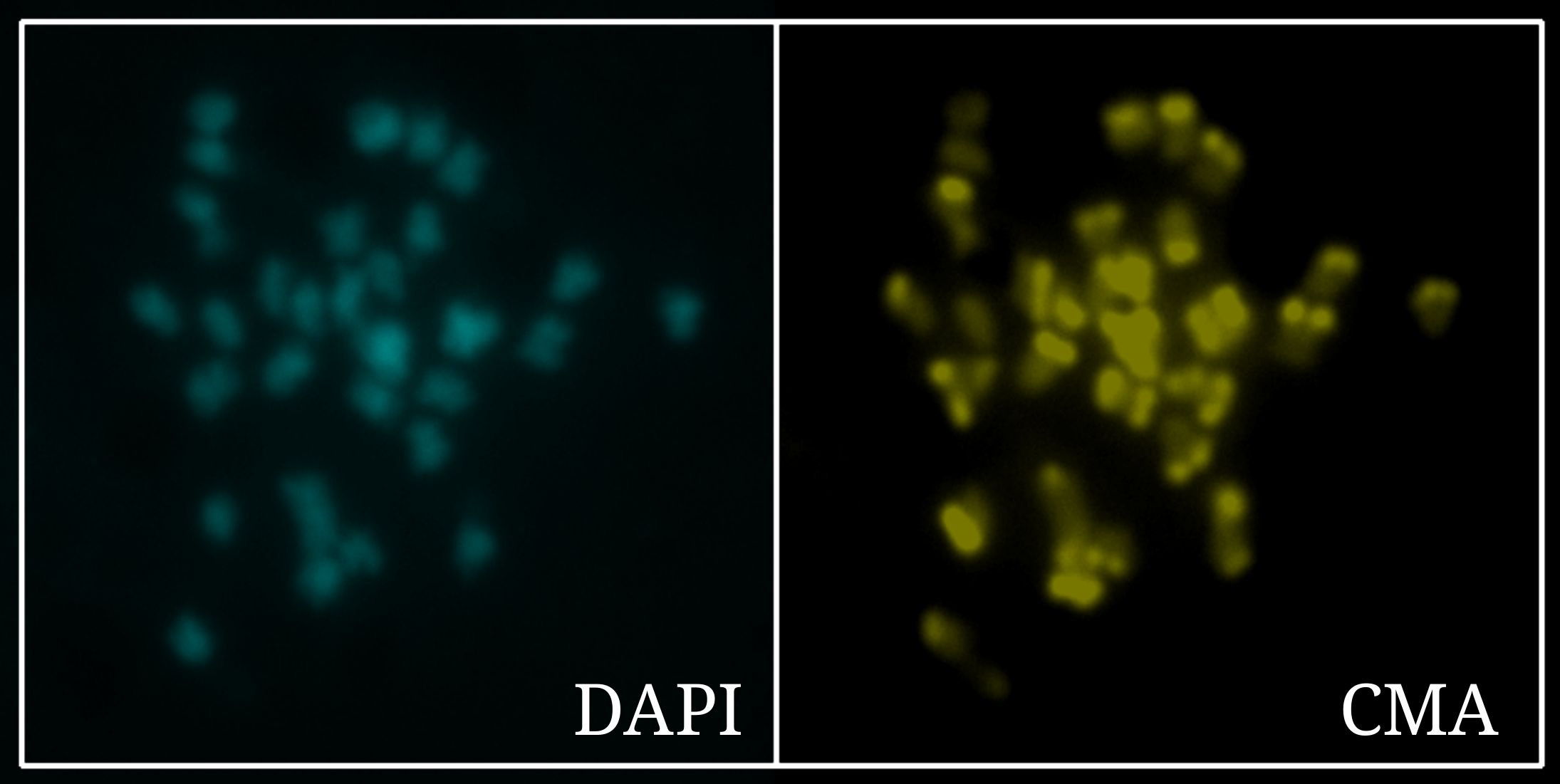

**Figure S10. Cytogenetic characterization of 'Umbuguela'.** Mitotic metaphase (2n = 32) stained with DAPI (left) and chromomycin A3 (CMA, right). The chromosome number and CMA banding pattern correspond to those described for *S. purpurea* (Almeida et al. 2007).

### Supplementary Tables (Supplementary_Tables.xlsx)

**Table S1. Accessions, sequencing data and mapping statistics.** Sample identifiers, read type, reads used, mapping and duplicate percentages and mean depth; the accession collected as *S. venulosa* is listed with its re-identification (*S. venulosa* × *S. mombin*). Voucher information to be completed.

**Table S2. Holland δ scores and triplet tests on nuclear distances.** S2b: complete triplet rankings for every focal taxon (Skmer and SNP distances).

**Table S3. RepeatExplorer2 cluster proportions.** Nuclear genome proportion of each annotated cluster; S3b by repeat category; S3c two-parent mixture fits.

**Table S4. Heterozygosity and divergence from the reference.** ANGSD genotype-likelihood estimates and hard-call counts with matched depth windows.

**Table S5. Hybrid index and interclass heterozygosity.** All focal accessions × candidate parent pairs, with block-jackknife SE (Fig. S3).

**Table S6. ABBA-BABA tests.** Hypothesis-specific tests with controls; S6b all ingroup trios.

**Table S7. IBS0 and KING-robust kinship.** All pairs of accessions; S7b paternal exclusion for 'Umbucajazinho'.

**Table S8. *S. venulosa*-allele fraction in 2-Mb windows.** *S. bahiensis* and 'Umbucajazinho' (Fig. 4A, B); S8b per-site genotype spectrum and histogram (Fig. 4C).

**Table S9. Allele tracing from *S. tuberosa* 2501.** Maternal exclusion, paternal-allele profiles and concordance between *S. bahiensis* and 'Umbucajazinho'.

**Table S10. rDNA copy types.** Read counts per type, region and accession, including shared, ambiguous and unmatched reads; S10b per-position allele counts (partial, see sheet).

**Table S11. Plastome comparisons.** Orientation-corrected SNP counts; S11b raw comparison; S11c the 381 diagnostic SNP positions.

**Table S12. Software and parameters.** Versions to be completed by the authors.

**Table S13. Comparison with GenBank sequences of other authors.** Per accession: best GenBank species and number of records within one difference for the psbA-trnH and ETS consensus, and proportions of nrDNA ETS copy types (Fig. S9); S13b records per species and locus; S13c read assignment per locus.

### Supplementary Data

**Supplementary Data S1.** Code archive with all scripts (read mapping, SNP calling, heterozygosity, distance analyses, repeat analyses, ABBA-BABA, kinship, *S. venulosa*-specific-site analyses, rDNA typing, GenBank comparison, plastome assembly and typing, simulations and figure scripts) and the source-data tables of every figure. [Repository and DOI to be added.]
