## Supplementary figures and images for "Recurrent first-generation hybridization explains cytonuclear discordance in *Spondias*(Anacardiaceae)"

### FigS1_data_quality.pdf

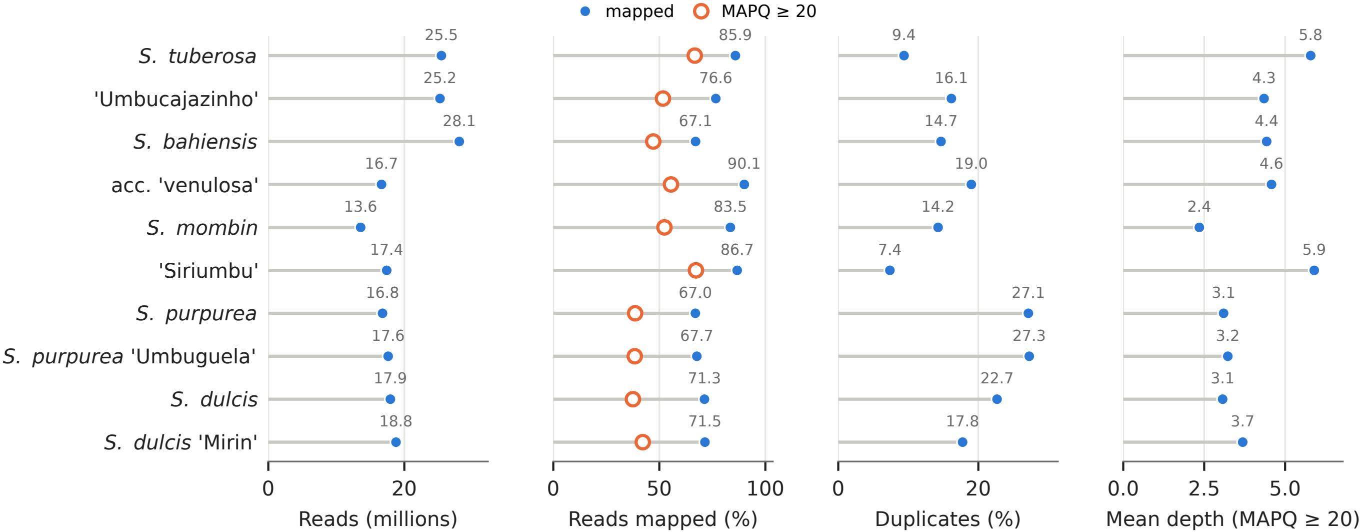

mapped
MAPQ ≥ 20
*S. tuberosa*
25.5
85.9
9.4
5.8
'Umbucajazinho'
25.2
76.6
16.1
4.3
*S. bahiensis*
28.1
67.1
14.7
4.4
acc. 'venulosa'
16.7
90.1
19.0
4.6
*S. mombin*
13.6
83.5
14.2
2.4
'Siriumbu'
17.4
86.7
7.4
5.9
*S. purpurea*
16.8
67.0
27.1
3.1
*S. purpurea* 'Umbuguela'
17.6
67.7
27.3
3.2
*S. dulcis*
17.9
71.3
22.7
3.1
*S. dulcis* 'Mirin'
18.8
71.5
17.8
3.7
0 20
Reads (millions)
0 50 100
Reads mapped (%)
0 20
Duplicates (%)
0.0 2.5 5.0
Mean depth (MAPQ ≥ 20)

### FigS2_distance_tests.pdf

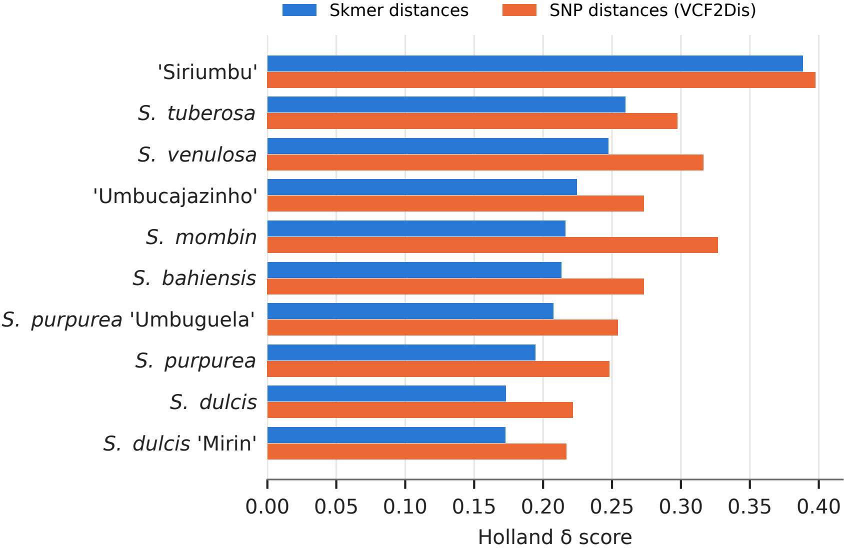

Skmer distances
SNP distances (VCF2Dis)
'Siriumbu'
*S. tuberosa*
*S. venulosa*
'Umbucajazinho'
*S. mombin*
*S. bahiensis*
*S. purpurea* 'Umbuguela'
*S. purpurea*
*S. dulcis*
*S. dulcis* 'Mirin'
0.00
0.05
0.10
0.15
0.20
0.25
0.30
0.35
0.40
Holland δ score

### FigS3_triangle_plots.pdf

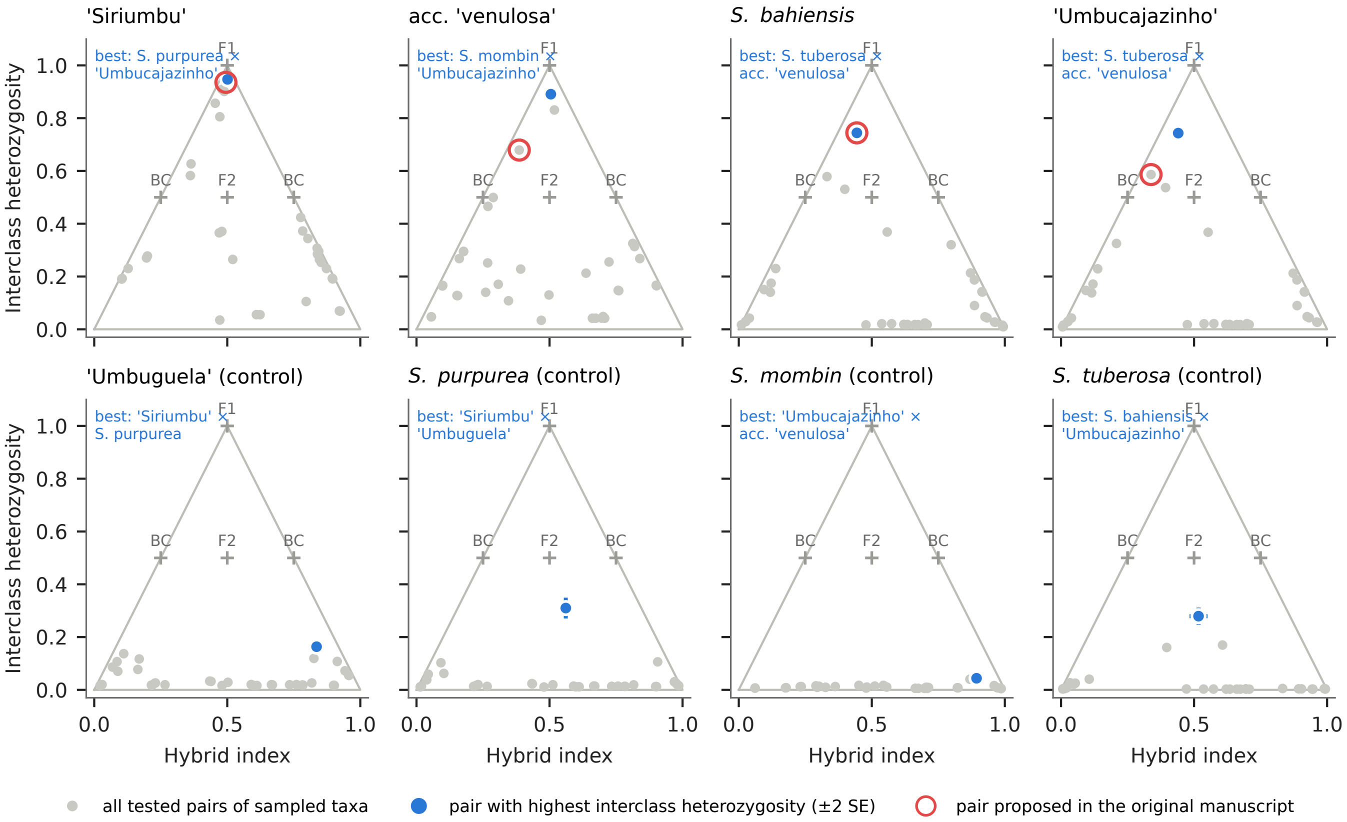

'Siriumbu'
best: S. purpurea × 'Umbucajazinho'
F1
BC
F2
BC
Interclass heterozygosity
1.0
0.8
0.6
0.4
0.2
0.0
acc. 'venulosa'
best: S. mombin × 'Umbucajazinho'
F1
BC
F2
BC
S. bahiensis
best: S. tuberosa × acc. 'venulosa'
F1
BC
F2
BC
'Umbucajazinho'
best: S. tuberosa × acc. 'venulosa'
F1
BC
F2
BC
'Umbuguela' (control)
best: 'Siriumbu' × S. purpurea
F1
BC
F2
BC
Interclass heterozygosity
1.0
0.8
0.6
0.4
0.2
0.0
0.0
0.5
1.0
Hybrid index
S. purpurea (control)
best: 'Siriumbu' × 'Umbuguela'
F1
BC
F2
BC
0.0
0.5
1.0
Hybrid index
S. mombin (control)
best: 'Umbucajazinho' × acc. 'venulosa'
F1
BC
F2
BC
0.0
0.5
1.0
Hybrid index
S. tuberosa (control)
best: S. bahiensis × 'Umbucajazinho'
F1
BC
F2
BC
0.0
0.5
1.0
Hybrid index
all tested pairs of sampled taxa
pair with highest interclass heterozygosity (±2 SE)
pair proposed in the original manuscript

### FigS4_D_statistics.pdf

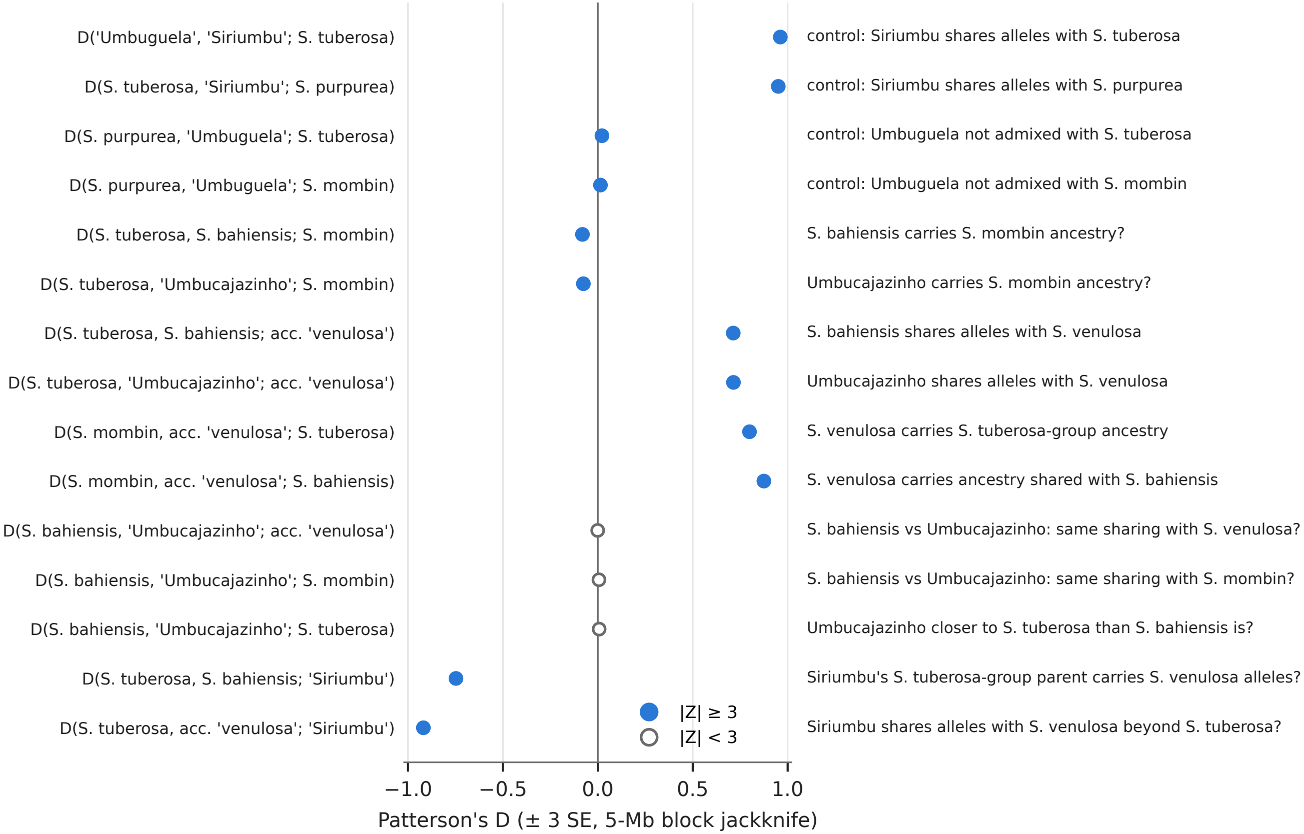

D('Umbuguela', 'Siriumbu'; S. tuberosa)
control: Siriumbu shares alleles with S. tuberosa
D(S. tuberosa, 'Siriumbu'; S. purpurea)
control: Siriumbu shares alleles with S. purpurea
D(S. purpurea, 'Umbuguela'; S. tuberosa)
control: Umbuguela not admixed with S. tuberosa
D(S. purpurea, 'Umbuguela'; S. mombin)
control: Umbuguela not admixed with S. mombin
D(S. tuberosa, S. bahiensis; S. mombin)
S. bahiensis carries S. mombin ancestry?
D(S. tuberosa, 'Umbucajazinho'; S. mombin)
Umbucajazinho carries S. mombin ancestry?
D(S. tuberosa, S. bahiensis; acc. 'venulosa')
S. bahiensis shares alleles with S. venulosa
D(S. tuberosa, 'Umbucajazinho'; acc. 'venulosa')
Umbucajazinho shares alleles with S. venulosa
D(S. mombin, acc. 'venulosa'; S. tuberosa)
S. venulosa carries S. tuberosa-group ancestry
D(S. mombin, acc. 'venulosa'; S. bahiensis)
S. venulosa carries ancestry shared with S. bahiensis
D(S. bahiensis, 'Umbucajazinho'; acc. 'venulosa')
S. bahiensis vs Umbucajazinho: same sharing with S. venulosa?
D(S. bahiensis, 'Umbucajazinho'; S. mombin)
S. bahiensis vs Umbucajazinho: same sharing with S. mombin?
D(S. bahiensis, 'Umbucajazinho'; S. tuberosa)
Umbucajazinho closer to S. tuberosa than S. bahiensis is?
D(S. tuberosa, S. bahiensis; 'Siriumbu')
Siriumbu's S. tuberosa-group parent carries S. venulosa alleles?
D(S. tuberosa, acc. 'venulosa'; 'Siriumbu')
Siriumbu shares alleles with S. venulosa beyond S. tuberosa?
|Z| ≥ 3
|Z| < 3
−1.0
−0.5
0.0
0.5
1.0
Patterson's D (± 3 SE, 5-Mb block jackknife)

### FigS5_kinship.pdf

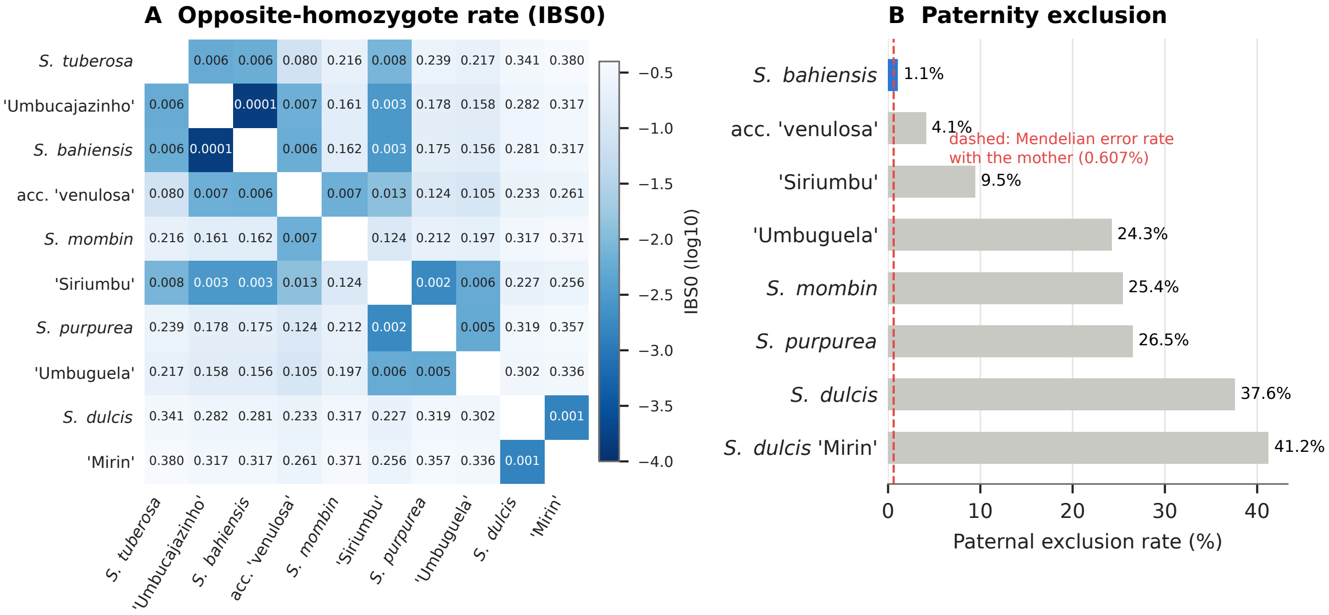

A Opposite-homozygote rate (IBS0)
S. tuberosa 0.006 0.006 0.080 0.216 0.008 0.239 0.217 0.341 0.380
'Umbucajazinho' 0.006 0.0001 0.007 0.161 0.003 0.178 0.158 0.282 0.317
S. bahiensis 0.006 0.0001 0.006 0.162 0.003 0.175 0.156 0.281 0.317
acc. 'venulosa' 0.080 0.007 0.006 0.007 0.013 0.124 0.105 0.233 0.261
S. mombin 0.216 0.161 0.162 0.007 0.124 0.212 0.197 0.317 0.371
'Siriumbu' 0.008 0.003 0.003 0.013 0.124 0.002 0.006 0.227 0.256
S. purpurea 0.239 0.178 0.175 0.124 0.212 0.002 0.005 0.319 0.357
'Umbuguela' 0.217 0.158 0.156 0.105 0.197 0.006 0.005 0.302 0.336
S. dulcis 0.341 0.282 0.281 0.233 0.317 0.227 0.319 0.302 0.001
'Mirin' 0.380 0.317 0.317 0.261 0.371 0.256 0.357 0.336 0.001
S. tuberosa
'Umbucajazinho'
S. bahiensis
acc. 'venulosa'
S. mombin
'Siriumbu'
S. purpurea
'Umbuguela'
S. dulcis
'Mirin'
−0.5
−1.0
−1.5
−2.0
−2.5
−3.0
−3.5
−4.0
IBS0 (log10)
B Paternity exclusion
S. bahiensis 1.1%
acc. 'venulosa' 4.1%
'Siriumbu' 9.5%
'Umbuguela' 24.3%
S. mombin 25.4%
S. purpurea 26.5%
S. dulcis 37.6%
S. dulcis 'Mirin' 41.2%
dashed: Mendelian error rate
with the mother (0.607%)
0 10 20 30 40
Paternal exclusion rate (%)

### FigS7_plastomes.pdf

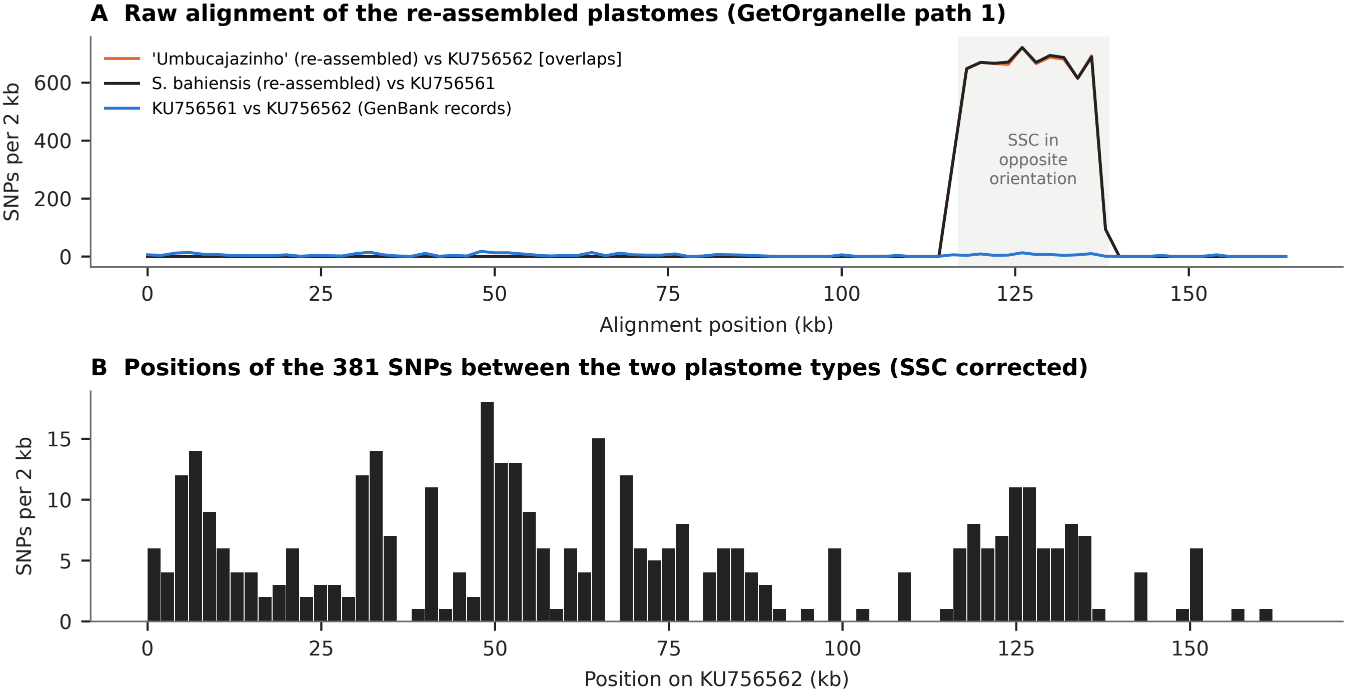

A  Raw alignment of the re-assembled plastomes (GetOrganelle path 1)
'Umbucajazinho' (re-assembled) vs KU756562 [overlaps]
S. bahiensis (re-assembled) vs KU756561
KU756561 vs KU756562 (GenBank records)
SSC in opposite orientation
SNPs per 2 kb
0
200
400
600
0
25
50
75
100
125
150
Alignment position (kb)
B  Positions of the 381 SNPs between the two plastome types (SSC corrected)
SNPs per 2 kb
0
5
10
15
0
25
50
75
100
125
150
Position on KU756562 (kb)

### FigS8_simulations.pdf

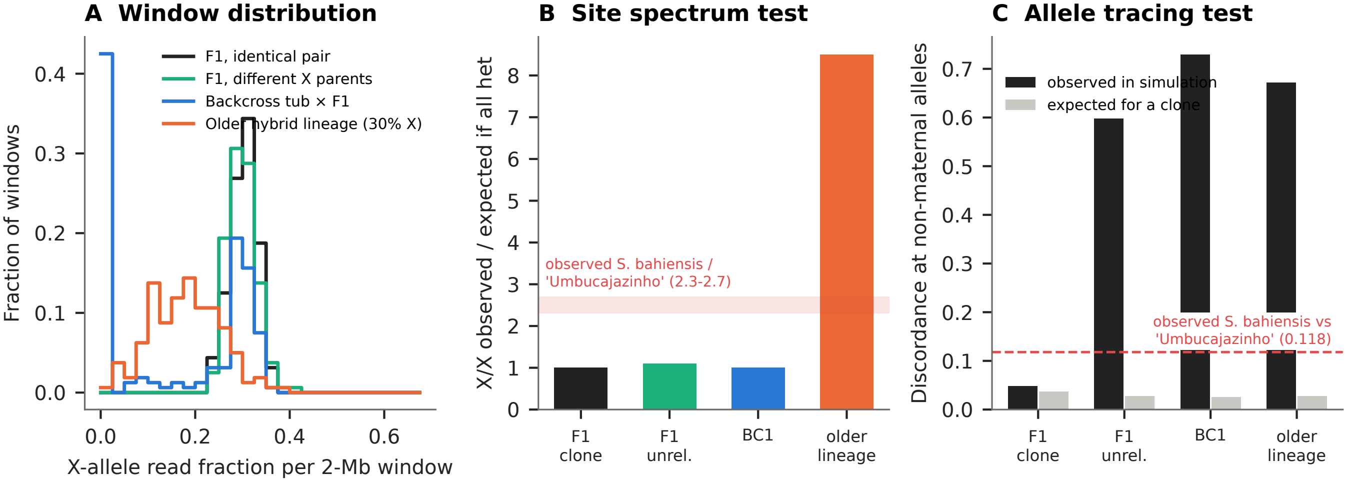

A Window distribution
Fraction of windows
0.4
0.3
0.2
0.1
0.0
F1, identical pair
F1, different X parents
Backcross tub × F1
Older hybrid lineage (30% X)
0.0
0.2
0.4
0.6
X-allele read fraction per 2-Mb window
B Site spectrum test
X/X observed / expected if all het
8
7
6
5
4
3
2
1
0
observed S. bahiensis / 'Umbucajazinho' (2.3-2.7)
F1 clone
F1 unrel.
BC1
older lineage
C Allele tracing test
Discordance at non-maternal alleles
0.7
0.6
0.5
0.4
0.3
0.2
0.1
0.0
observed in simulation
expected for a clone
observed S. bahiensis vs 'Umbucajazinho' (0.118)
F1 clone
F1 unrel.
BC1
older lineage

### FigS9_GenBank_comparison.pdf

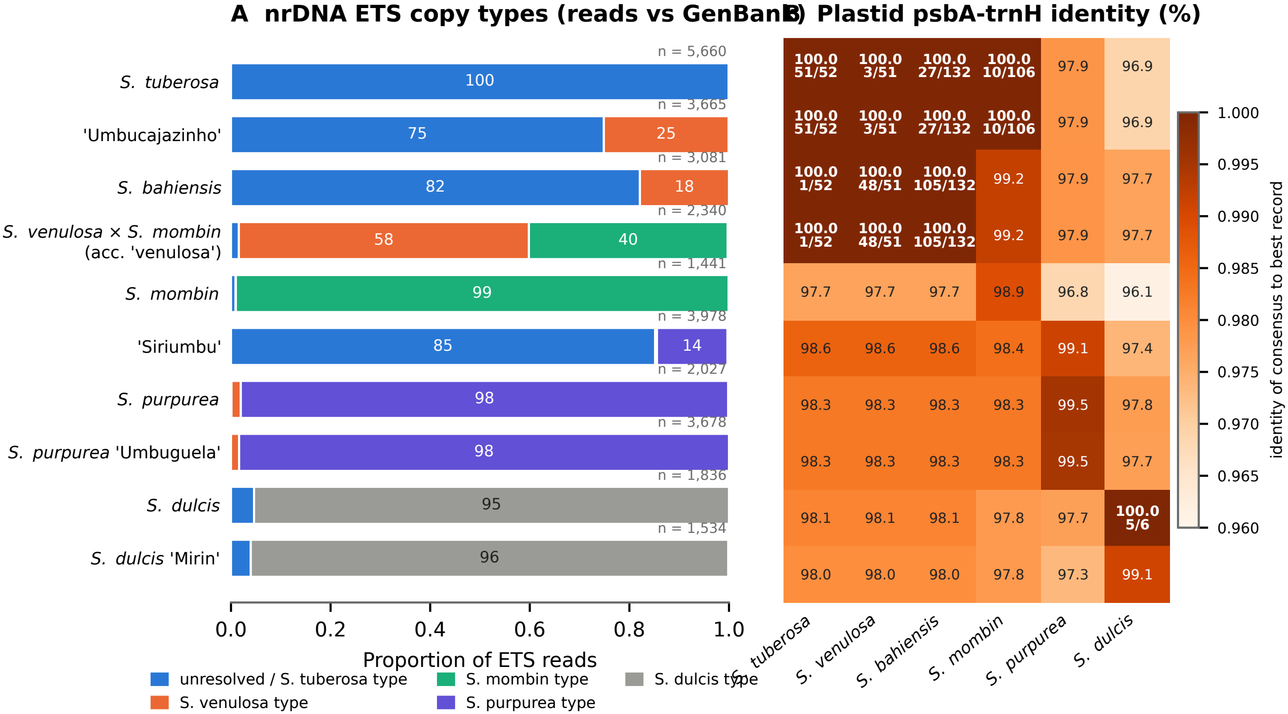

A nrDNA ETS copy types (reads vs GenBank)
S. tuberosa
n = 5,660
100
'Umbucajazinho'
n = 3,665
75
25
S. bahiensis
n = 3,081
82
18
S. venulosa × S. mombin
(acc. 'venulosa')
n = 2,340
58
40
S. mombin
n = 1,441
99
'Siriumbu'
n = 3,978
85
14
S. purpurea
n = 2,027
98
S. purpurea 'Umbuguela'
n = 3,678
98
S. dulcis
n = 1,836
95
S. dulcis 'Mirin'
n = 1,534
96
0.0 0.2 0.4 0.6 0.8 1.0
Proportion of ETS reads
unresolved / S. tuberosa type
S. venulosa type
S. mombin type
S. purpurea type
S. dulcis type
B Plastid psbA-trnH identity (%)
100.0 51/52 100.0 3/51 100.0 27/132 100.0 10/106 97.9 96.9
100.0 51/52 100.0 3/51 100.0 27/132 100.0 10/106 97.9 96.9
100.0 1/52 100.0 48/51 100.0 105/132 99.2 97.9 97.7
100.0 1/52 100.0 48/51 100.0 105/132 99.2 97.9 97.7
97.7 97.7 97.7 98.9 96.8 96.1
98.6 98.6 98.6 98.4 99.1 97.4
98.3 98.3 98.3 98.3 99.5 97.8
98.3 98.3 98.3 98.3 99.5 97.7
98.1 98.1 98.1 97.8 97.7 100.0 5/6
98.0 98.0 98.0 97.8 97.3 99.1
S. tuberosa
S. venulosa
S. bahiensis
S. mombin
S. purpurea
S. dulcis
1.000
0.995
0.990
0.985
0.980
0.975
0.970
0.965
0.960
identity of consensus to best record

### FigS10_cytogenetics.pdf

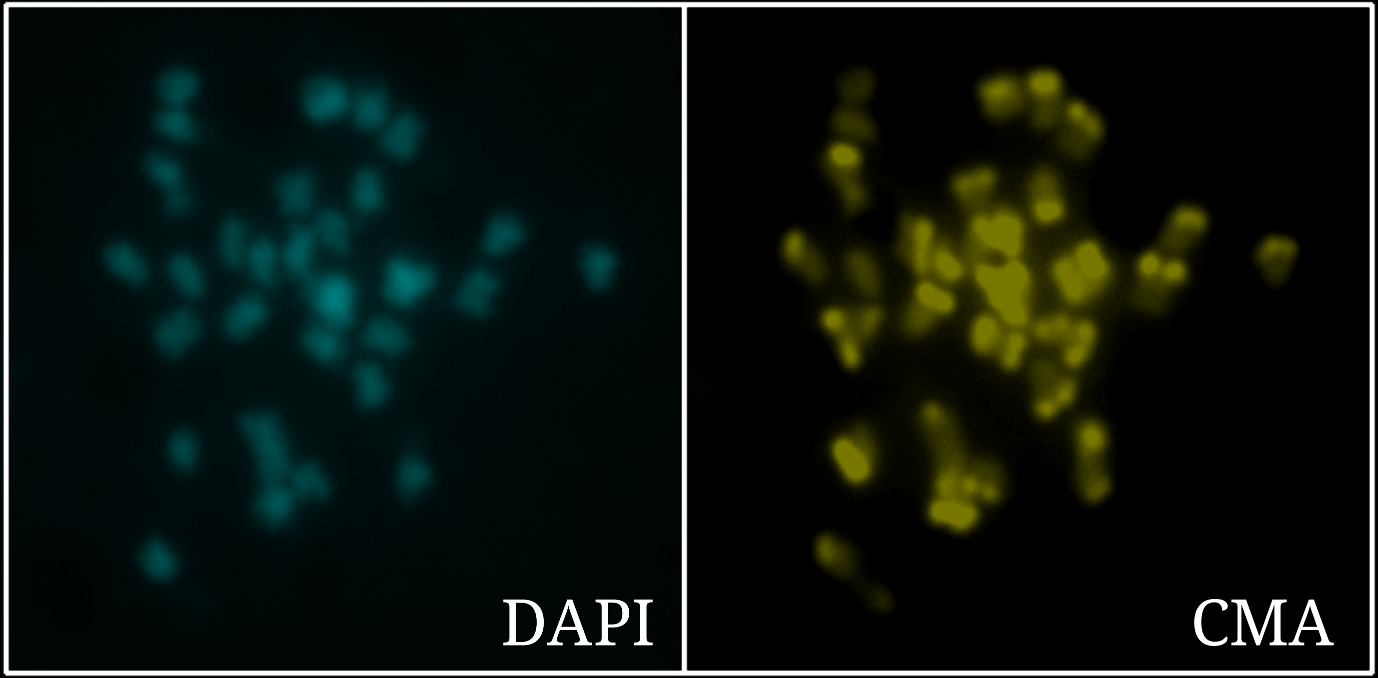

DAPI
CMA
